# Role of IFNγ-STAT1 Signaling in Microenvironment-Induced Proliferation and Venetoclax Resistance of CLL Cells

**DOI:** 10.64898/2026.12.16.771846

**Authors:** Miroslav Boudny, Erika Bajusova, Pedro Faria Zeni, Daniel Filip, Krystof Hlavac, Josef Vecera, Jakub Zatloukal, Kvetoslava Matulova, Sarka Pospisilova, Anna Panovska, Stacey M. Fernandes, Laura Ondrisova, Vaclav Seda, Anantharamanan Rajamani, Jennifer R. Brown, Othman Al-Sawaf, Kirsten Fischer, Leos Kren, Michael Doubek, Marek Mraz

**Affiliations:** Molecular Medicine, Central European Institute of Technology, Masaryk University, Brno, Czech Rep; Department of Internal Medicine, Hematology and Oncology, University Hospital Brno and Faculty of Medicine, Masaryk University, Brno, Czech Rep; Department of Pathology, University Hospital Brno and Faculty of Medicine, Masaryk University, Brno, Czech Rep; Department of Medical Oncology, Dana-Farber Cancer Institute, Boston, Massachusetts, USA; Department I of Internal Medicine, University Hospital of Cologne, Cologne, Germany

**Keywords:** CLL, microenvironment, STAT1, IFNγ, IL21, miR-150, venetoclax, proliferation

## Abstract

Chronic lymphocytic leukemia (CLL) cells depend on microenvironmental cues, with CLL:T-cell interactions promoting leukemic cell proliferation and therapeutic resistance. However, the specific T-cell-derived factors and downstream transcriptional programs governing these processes remain poorly defined. Here, we identify STAT1 as a key transcriptional regulator of the proliferative CLL phenotype, activated by IFNγ and IL21 within immune niches and post-transcriptionally regulated by *miR-150*. We provide the first direct evidence of IFNγ expression in CLL lymph nodes, identifying both CD8+ and CD4+ T-cells as its sources. IFNγ enhanced CLL cell viability, while both IFNγ and IL21 promoted leukemic cell proliferation. Genetic disruption of STAT1 in primary CLL cells impaired proliferation in response to T-cell-derived signals, and, consistently, higher STAT1 expression was associated with more aggressive disease. Remarkably, IFNγ conferred near-complete venetoclax resistance through STAT1-dependent MCL1 upregulation. The clinical relevance of this mechanism was underscored by the enrichment of IFNγ-STAT1 signaling in venetoclax-relapsing CLL. Mechanistically, STAT1 directly activated *MCL1* transcription by binding its two enhancers. JAK1/2 inhibition with ruxolitinib or AZD1480 reversed IFNγ-mediated venetoclax resistance. These findings establish STAT1 as a previously unrecognized mediator of microenvironment-driven leukemic cell fitness and therapeutic resistance, providing a mechanistic rationale for combining BH3 mimetics with JAK inhibitors.

## Introduction

Chronic lymphocytic leukemia (CLL) cells receive multiple signals from the tumor microenvironment that support their survival and proliferation,^1^ with lymph nodes being the primary site of CLL cell division.^2^ Factors such as CD40L, IL4, CpG, IL21, and BCR signaling have been implicated in CLL cell proliferation; however, no such factor is sufficient to induce sustained proliferation alone.^1,3,4^ *In vitro*, CLL cells undergo spontaneous apoptosis and do not divide unless provided with microenvironmental factors. Notably, T-cell factors, but not BCR activation, can induce CLL cell proliferation *in vitro*.^3,5^ T-cells can play a dual role in CLL by providing supportive factors while also contributing to anti-tumor effects.^6^ Importantly, interactions with T-cells not only promote proliferation but also contribute to drug resistance, including to targeted therapy with venetoclax,^7^ underscoring the need to define the molecular mechanisms underlying these effects. We and others have shown that several T-cell-derived factors activate transcription factors (TFs) such as MYC, NFκB, STAT3, LEF1, STAT6, and E2F,^8–12^ and CLL cells have chromatin activation marks reflecting activation of specific TFs.^13^ However, the precise mechanisms and dominant transcriptional regulators sustaining CLL cell proliferation *in vivo* remain incompletely understood. Dysregulation of the JAK/STAT signaling pathway is a common feature in many cancers and is associated with cancer development and progression.^14^ Importantly, aberrant activation of the JAK/STAT pathway has been found in several leukemias, including CLL.^15^ Nearly three decades ago, STAT1 and STAT3 were found to be constitutively phosphorylated in CLL cells.^15^ Since then, the functional role of STAT3 in CLL has been extensively studied, including its roles in cell survival,^16^ mitochondrial function,^17^ BCR signaling,^18^ and IL21-dependent metabolism.^11^ In contrast, the functional significance of STAT1 in CLL pathogenesis remains poorly understood.

Here, we analyzed gene expression in lymph node-derived CLL cells to identify which microenvironmental factors drive CLL cell proliferation and activation within immune niches. This identified STAT1 as a key regulator of the CLL cell proliferative phenotype that is activated by IFNγ and IL21 produced by T-cells. We demonstrate that IFNγ is present in CLL lymph nodes and not only promotes CLL cell proliferation but also enhances viability. IFNγ-STAT1 signaling induces robust resistance to venetoclax through STAT1-mediated *MCL1* transcriptional activation and BCL-xL upregulation. This resistance can be reversed by inhibiting JAK1/2 with drugs such as ruxolitinib, providing a rationale for combination therapy with venetoclax.

## Methods

### Primary CLL samples and cell lines

Primary CLL samples from patients who had been treatment-free for at least six months were collected with written informed consent, in accordance with the Declaration of Helsinki and with approval by the Institutional Review Board. CLL cells were isolated (purity ≥95% CD5⁺CD19⁺) using the RosetteSep Human B-cell Enrichment and CD3 Depletion Cocktail (Stemcell Technologies) with Ficoll-Paque PLUS (Sigma-Aldrich). CLL sample characteristics are summarized in **supplemental Table 1**. HG-3, MEC1, OSU-CLL, and HS5 cell lines were obtained from DSMZ and ATCC.

### Pro-proliferative stimulation of CLL cells and treatment with inhibitors

Co-culture of CLL cells with genetically engineered HS5 cells expressing CD40L, IL4, and IL21 (HS5^CD40L-IL4-IL21^) was performed as described previously.^4^ Stimulation with HS5^CD40L-IL4-IL21^ cells or a proliferation mix (IFNγ, IL4, IL21, anti-IgM, CD40L, CpG) or 10% activated T-cell conditioned medium was performed using freshly isolated purified CLL cells in the absence or presence of JAK inhibitors (1 μM) or venetoclax (10 - 10 000 nM) for the indicated period of time. Details of experimental procedures are provided in the supplemental Methods.

### Bioinformatic and statistical analysis

Apart from NGS analysis (supplemental Methods), all statistical analyses were performed using Statistica 14 (TIBCO) or GraphPad Prism 8 (GraphPad Software). P-values <0.05 were considered statistically significant. Biomni bioinformatic tool^19^ was used for ChIP-seq analysis (Figure 6D, 7D, and supplemental Figures 12–16). The authors reviewed and edited the outputs and accept full responsibility.

**For details on other experimental procedures see the supplemental Methods.**

## Results

### JAK/STAT1 signaling is activated in proliferating CLL cells in immune niches

To decipher changes in the CLL cell transcriptome driven by microenvironmental interactions, we performed transcriptomic profiling of resting (CXCR4^bright^CD5^dim^) and proliferative (CXCR4^dim^CD5^bright^) intraclonal CLL subpopulations from peripheral blood (n=10 pairs), the latter representing cells that recently exited the lymph nodes.^2,20^ This identified 2268 differentially expressed mRNAs (P_adj_<0.05, fold-change>1.5, baseMean>10), with 1394 upregulated and 874 downregulated in proliferative cells. DecoupleR analysis revealed JAK/STAT as the pathway most prominently activated in proliferative CXCR4^dim^CD5^bright^ CLL cells (P<0.001, **Figure 1A**), a finding confirmed by analysis of an independent CXCR4/CD5 dataset (n=8 pairs, dataset^21^; **supplemental Figure 1A**) and by analysis of paired lymph node-resident vs. peripheral blood CLL cells (n=29 pairs, dataset^22^; **supplemental Figure 1B**). Subsequent analysis of TF activity in CXCR4/CD5 subpopulations with multiple tools (IPA, GSEA, decoupleR) identified STAT1 (and its canonical target IRF1) among the TFs with the highest predicted activity in proliferative CXCR4^dim^CD5^bright^ cells (**Figure 1B-D, supplemental Table 2**), and this was confirmed in a re-analysis of another transcriptomic dataset (n=8 pairs, dataset^21^; **supplemental Figure 1C**). Analysis of lymph node-resident CLL cells (Sun et al. dataset^22^) likewise revealed pronounced activation of STAT1 and IRF1 (**supplemental Figure 1D, supplemental Table 3**). Consistent with these data, total STAT1 and pSTAT1 (S727) protein levels were upregulated in the CXCR4^dim^CD5^bright^ subpopulation (**Figure 1E, supplemental Figure 1E,F**). Notably, higher *STAT1* mRNA expression was strongly associated with shorter time-to-first treatment (TTFT), and overall survival (OS) in an in-house CLL cohort (n=103; median TTFT for low vs. high expression: 5.6 vs. 3.2 years; P=0.041; HR=1.7 [CI=1.0-2.9]), and the Lu et al. cohort^9^ (n=190; median TTFT for low vs. high expression: 12.0 vs. 3.4 years; P<0.001; HR=3.7 [CI=2.4-5.6]; **Figure 1F, supplemental Figure 1G**). Moreover, higher STAT1 expression at both protein and RNA level was strongly associated with shorter treatment-free survival (TFS) (**supplemental Figure 1H**). Overall, these data indicate that the JAK-STAT1 axis is a prominently activated pathway in CLL cells from the microenvironment and is associated with a more aggressive disease.

**Figure 1.**
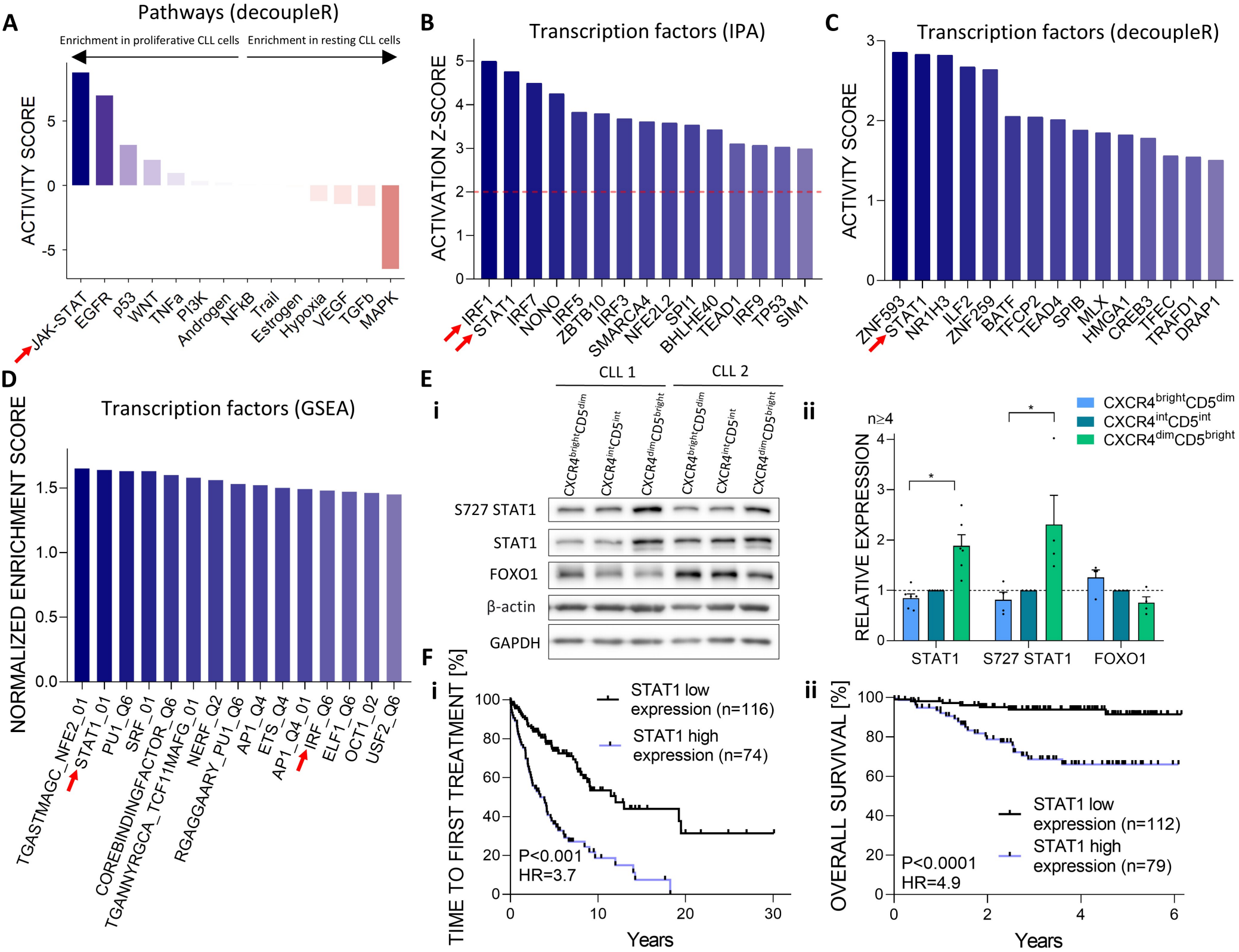
Analysis of pathway and transcription factor activity in CXCR4/CD5 subpopulations. **(A)** The pathway activity (decoupleR) in CXCR4/CD5 intraclonal subpopulations (10 pairs, in blue enrichment in proliferative CXCR4^dim^CD5^bright^ cells). decoupleR infers pathway activity from gene expression changes (using prior knowledge of pathway-responsive target genes). **(B-D)** The top 15 transcription factors with increased activity in the proliferative CXCR4^dim^CD5^bright^ intraclonal subpopulation (IPA analysis [B], decoupleR analysis [C], and GSEA [D]). IPA predicts upstream regulator activity based on the direction of expression changes of known downstream target genes, whereas GSEA evaluates the coordinated enrichment of TF target gene sets across the ranked gene list. decoupleR infers TF activity from gene expression changes using prior knowledge of TF-target gene relationships. **(E)** Representative immunoblot of phosphorylated and total STAT1 in sorted CXCR4/CD5 subpopulations **(i)**, and quantification from 6 CLL samples **(ii)**. FoxO1 was used as an internal control because of known upregulation in resting CXCR4^bright^CD5^dim^ CLL cells. **(F)** The time-to-first treatment **(i)** and OS **(ii)** in CLL patients (n=191) dichotomized based on *STAT1* mRNA expression (dataset from ref.^9^; patients stratified using the Cutoff Finder tool). *p<0.05, **p<0.01, ***p<0.001. Error bars represent standard error of the mean in all relevant panel figures. Characteristics of the primary CLL samples are provided in **supplemental Table 1**.

### STAT1 is activated by IFNγ and IL21 produced by T-cells

*In silico* analysis of transcriptomes from sorted CXCR4/CD5 subpopulations (IPA, GSEA) predicted IFNγ (a known STAT1 activator) as the most strongly enriched signaling molecule in proliferative CXCR4^dim^CD5^bright^ CLL cells (**Figure 2A,B, supplemental Figure 1I**). Moreover, IFNγ signaling enrichment in lymph node-resident CLL cells was confirmed in the bulk RNA-seq data (Sun et al. dataset^22^; **supplemental Figure 1I, supplemental Table 3**). To identify potential microenvironmental regulators of gene expression in lymph node-resident CLL cells, we applied NicheNet to paired CLL scRNA-seq data from lymph nodes and peripheral blood (Sun et al. dataset^22^). This analysis also prioritized IFNγ, ranking it among the top ligands predicted to explain gene-expression differences between the two compartments (**Figure 2C**). As expected, other factors such as BCR, CD40, and IL4 were also enriched in this analysis, but with lower scores. To reveal STAT1 activator(s), we stimulated primary CLL cells (n=4) with a panel of 16 microenvironmental signals (IFNα/β/γ, anti-IgM, CD40L, IL2/4/6/10/21/27, CpG, CXCL12, LPS, TNFα, VEGF). IFNα/β/γ and IL21 consistently led to STAT1-activating phosphorylation at the S727 and Y701 residues at 24 hrs (**Figure 2D, supplemental Figure 2A,B**), while in short-term stimulations (10 min), STAT1 was phosphorylated only by IFNs, predominantly on Y701 (**supplemental Figure 3A**). STAT1 was not only phosphorylated, but its total protein levels were upregulated by IFNα/β/γ and CpG, and in line with the transcriptomic analysis, the STAT1 target IRF1 was induced by IFNγ (**supplemental Figure 2A**). Among the other STAT family members, STAT2 was phosphorylated in response to IFNα and IFNβ, STAT3 was activated by IL6/10/21 and CpG, and IL2 prominently triggered STAT5 phosphorylation. As expected, IL4 was the only factor inducing STAT6 phosphorylation (**supplemental Figure 2A,B**). Among the tested factors, IFNs and IL4 had the strongest pro-survival effect (**Figure 2E, supplemental Figure 3B**).

**Figure 2.**
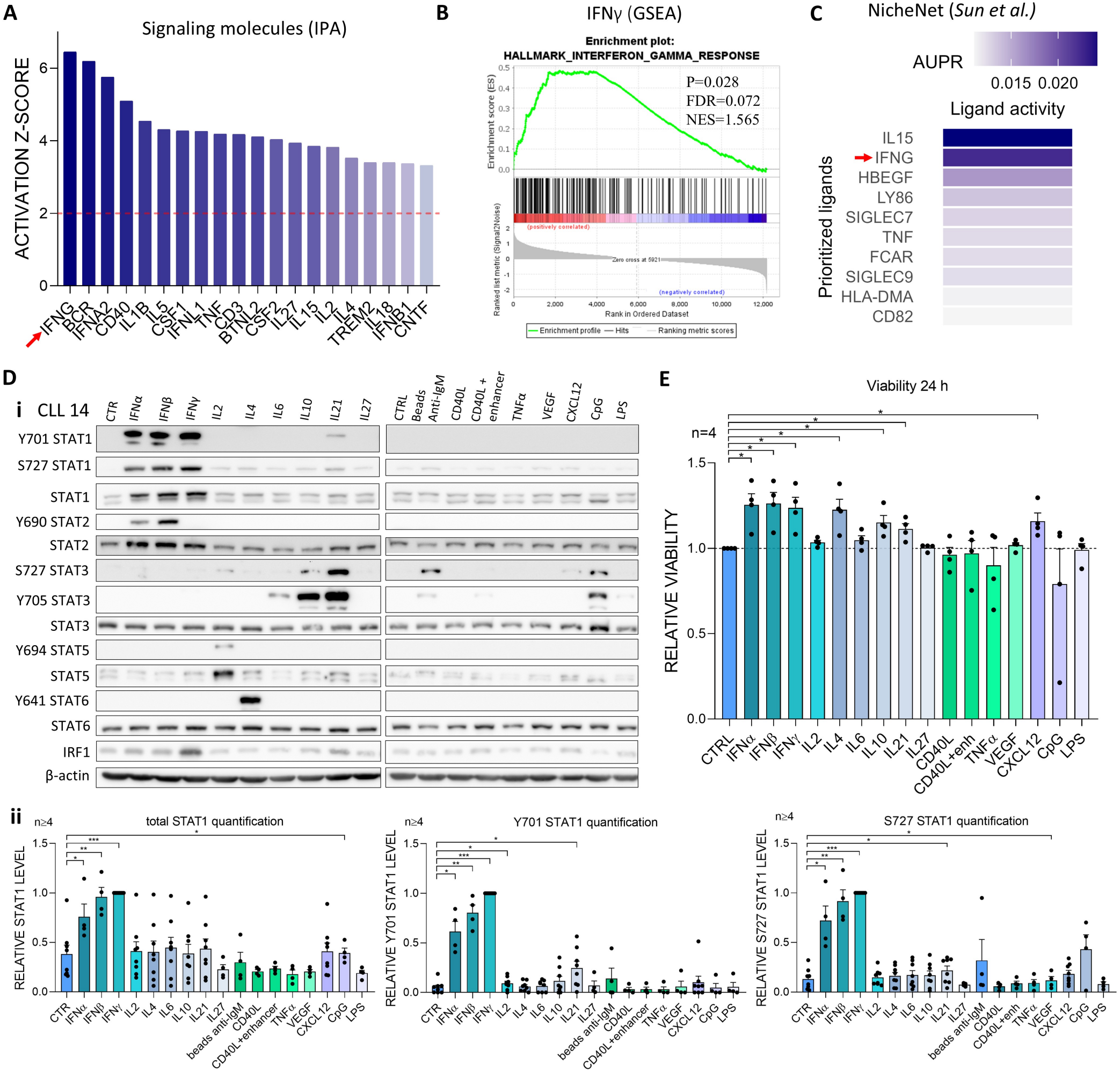
STAT1 is activated by IFNγ and IL21 in CLL cells. **(A)** The top 20 signaling molecules with increased activity in the proliferative CXCR4^dim^CD5^bright^ intraclonal subpopulation (IPA analysis). The IPA analysis predicts the activation state of upstream signaling molecules based on the direction of expression changes in their known downstream target genes. Z-score >2 is considered statistically significant. **(B)** Enrichment of IFNγ signaling in proliferative CXCR4^dim^CD5^bright^ CLL cells (GSEA analysis). **(C)** NicheNet analysis of microenvironmental ligands potentially responsible for gene-expression differences between peripheral blood and lymph node-resident CLL cells (GSE161610 dataset). Ligands are ranked by the area under the precision-recall curve (AUPR), which measures the alignment between a ligand’s predicted targets and the observed transcriptional response. The shade of color indicates the strength of the effect. **(D)** The effect of multiple factors on the activity of STAT family members in primary CLL cells (24 hrs) **(i)** and quantification for total STAT1, pSTAT1 [Y701], pSTAT1 [S727] in CLL samples (n≥4) **(ii)**, shown relative to the IFNγ condition due to undetectable basal pSTAT1 levels in the control. IFNα/β/γ, IL2/4/6/10/21/27, TNFα, and VEGF were used at 10 ng/ml; CD40L, CD40L+enhancer, CpG, and LPS at 1 µg/ml; CXCL12 at 250 ng/ml; bead-bound anti-IgM at a 2:1 bead-to-cell ratio. **(E)** Relative viability of primary CLL cells following treatment (24 hrs) with the panel of factors from [D]. Cell viability (7AAD/DiOC6 staining) is shown relative to the control (CTRL) condition. Error bars represent standard error of the mean in all relevant panel figures. Characteristics of the primary CLL samples are provided in **supplemental Table 1**.

Both IFNγ and IL21 are known to be produced by T-cells.^3,23^ Indeed, STAT1 was predicted among the most strongly activated TFs by direct CLL:T-cell contact (**Figure 3A**). Stimulation of primary CLL cells with conditioned medium from CD3/CD28-activated T-cells (A-TCM) led to rapid and long-lasting (6 days) STAT1 phosphorylation and increased total STAT1 levels (**Figure 3B, supplemental Figure 4A**,**B**). Furthermore, analysis of 37 phospho-proteins revealed that A-TCM activated JAK/STAT signaling with remarkable selectivity, similarly to IFNγ and IL21 alone, underscoring the key role of these two cytokines in STAT1 activation (**Figure 3C**). In addition to supporting cell viability, soluble T-cell factors in A-TCM also increased CLL cell size (FSC), a sign of anabolic changes accompanying cell division,^4^ and in some cases induced CLL cell proliferation (*MKI67*/*BIRC5* induction or CFSE dilution; **Figure 3D**, **supplemental Figure 4C**). Altogether, these data demonstrate that STAT1 is prominently activated by IFNγ and IL21 in the CLL microenvironment.

**Figure 3.**
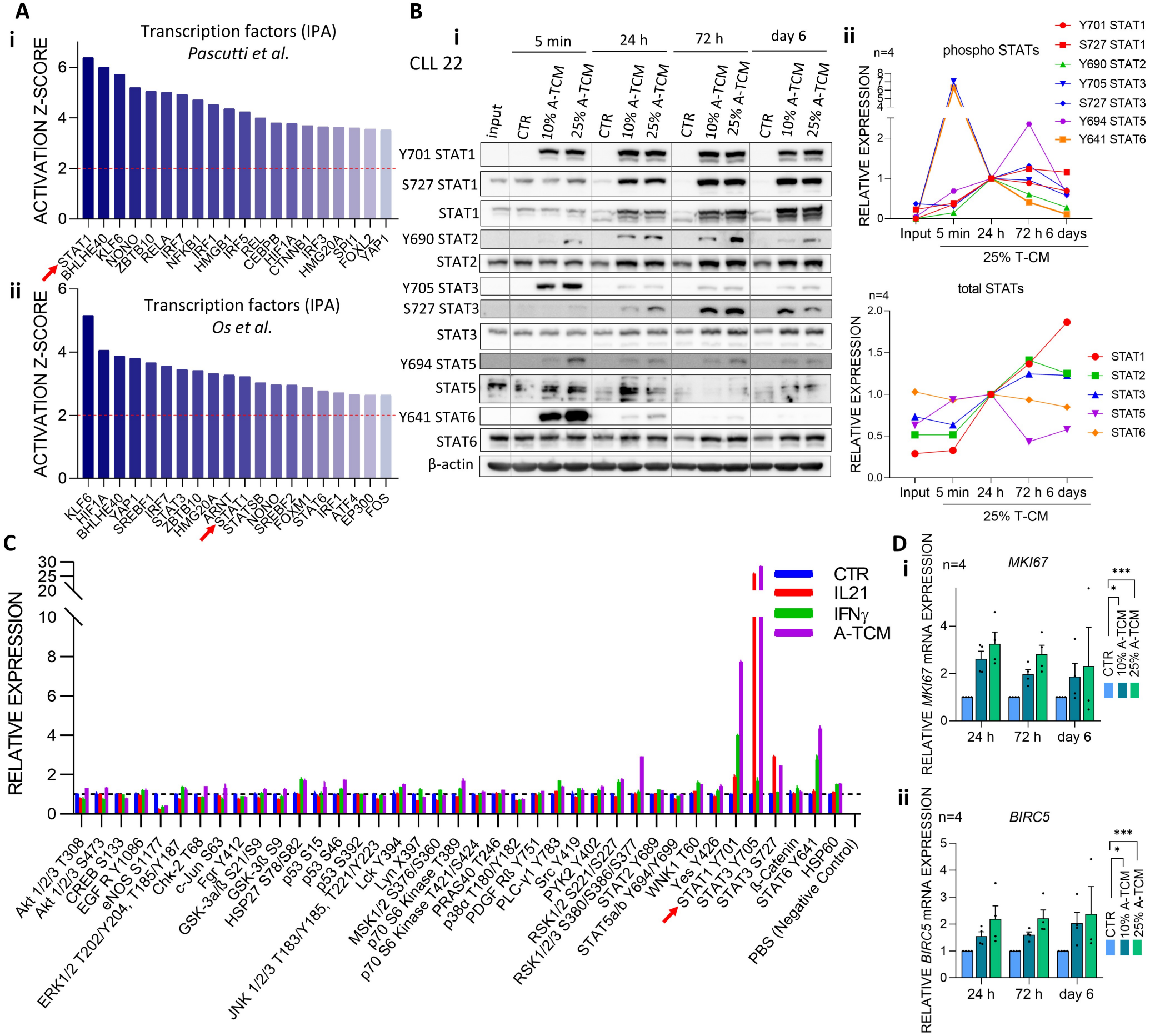
STAT1 is activated by T-cells in CLL. **(A)** IPA analysis of the top 20 transcription factors’ activity in CLL cells co-cultured with T-cells in the GSE50572 **(i)** and GSE48268 **(ii)** datasets (ref.^3,5^). Z-score >2 is considered statistically significant. **(B)** Representative immunoblot of all STAT family members after stimulation of primary CLL cells with 10% and 25% conditioned medium from activated T-cells (A-TCM) **(i)** and quantification of phospho-STAT1/2/3/5/6 (upper panel) and total STAT1/2/3/5/6 levels (lower panel) **(ii)**. Each signal was normalized to its corresponding value at 24 h (set to 1). Data are presented as mean relative expression (n=4). The expression and activity of STAT4 were not analyzed since it is not expressed in CLL cells. **(C)** Relative activity of phosphoproteins detected by a phospho-protein array following stimulation (4 hrs) with A-TCM (25%), or IFNγ (10 ng/ml), or IL21 (10 ng/ml) in the CLL 26 sample. **(D)** Relative *MKI67* **(i)** and *BIRC5* **(ii)** mRNA expression (qRT-PCR) in primary CLL cells after stimulation with 10% or 25% A-TCM at indicated timepoints. *p<0.05, **p<0.01, ***p<0.001. Error bars represent standard error of the mean in all relevant panel figures. Characteristics of the primary CLL samples are provided in **supplemental Table 1**.

### *miR-150* regulates STAT1 levels during CLL microenvironmental interactions

In addition to STAT1 being induced by IFNs and IL21, we investigated whether *STAT1* mRNA might be regulated post-transcriptionally, given the higher total STAT1 mRNA and protein expression in CLL cells from immune niches (**Figure 4Ai**, **1E**). It has been shown that miRNAs can play an important role in post-transcriptional regulation of mRNA stability during CLL microenvironmental interactions.^24,25^ Notably, negative regulation of *STAT1* by *miR-150* has been observed in other cell types,^26–29^ although the mRNAs targeted by a given miRNA can vary depending on the cellular context.^24^ Thus, we complemented mRNA profiling of CXCR4/CD5 subpopulations with miRNA expression analysis (miRNA-seq), revealing 35 differentially expressed evolutionarily conserved miRNAs (P_adj_<0.05, fold-change>1.5; **supplemental Figure 5A**). This included down-modulation (1.71-fold, P<0.001) of *miR-150* in CXCR4^dim^CD5^bright^ cells, which inversely correlated with STAT1 expression, suggesting a potential regulatory relationship (**Figure 4Aii**). *STAT1* mRNA contains two predicted high-confidence *miR-150* binding sites (TargetScan^30^ and miRabel database,^31^ **supplemental Figure 5B**), and low *miR-150* levels have previously been associated with more aggressive CLL.^25^ Importantly, *miR-150* was repressed in CLL cells by factors inducing total STAT1 levels, such as treatment with A-TCM (**Figure 4Bi, 3B**) or co-culture with stromal HS5 cells engineered to express CD40L, IL4, and IL21 (**Figure 4Bii**, and see below **Figure 6A**). Direct targeting of *STAT1* mRNA by *miR-150* has been confirmed by luciferase reporter assays in four independent studies.^26–29^ We therefore examined whether *miR-150* modulates STAT1 in CLL by generating CLL-derived cell lines HG-3 and OSU-CLL with stable *miR-150* overexpression (HG-3*^miR-150^*, OSU-CLL *^miR-150^*, **Figure 4C**). STAT1 was significantly downmodulated at both mRNA and protein levels in HG-3*^miR-150^* and OSU-CLL*^miR-150^* cells (**Figure 4D-F**), and this was comparable to cells engineered to express shRNA against *STAT1* (**Figure 4D-F**). mRNA profiling of HG-3*^miR-150^* cells confirmed depletion of multiple *miR-150* target genes compared to control cells (GSEA, P<0.001; **Figure 4G**). Moreover, IPA analysis of the HG-3*^miR-150^* transcriptome revealed significant repression of STAT1 and IRF1 activity (**supplemental Table 4**). This corresponded to reduced STAT1 downstream signaling as evidenced by lower CD38 levels in HG-3*^miR-150^* and HG-3^shSTAT^^1^ cells stimulated by IFNγ or activated with T-cell conditioned medium (**supplemental Figure 5C,D**). Both HG-3*^miR-150^* and OSU-CLL*^miR-150^* cells had a reduced proportion of cells in the G2/M phase and smaller cell size (**supplemental Figure 5E,F**), indicating reduced proliferative fitness. Additionally, acute transient transfection with synthetic *miR-150* downregulated STAT1 in HG-3 and OSU-CLL cells (**supplemental Figure 5G**), although less consistently than stable *miR-150* overexpression. Importantly, STAT1 was repressed in primary CLL cells transfected with synthetic *miR-150* (n=4, **Figure 4H**, **supplemental Figure 5H**). Finally, negative regulation of STAT1 by *miR-150* is supported by anti-correlation of *STAT1* and *miR-150* levels in our CLL cohort (n=106, **Figure 4I)**. Altogether, *miR-150* down-modulation in the CLL microenvironment contributes to higher STAT1 levels.

**Figure 4.**
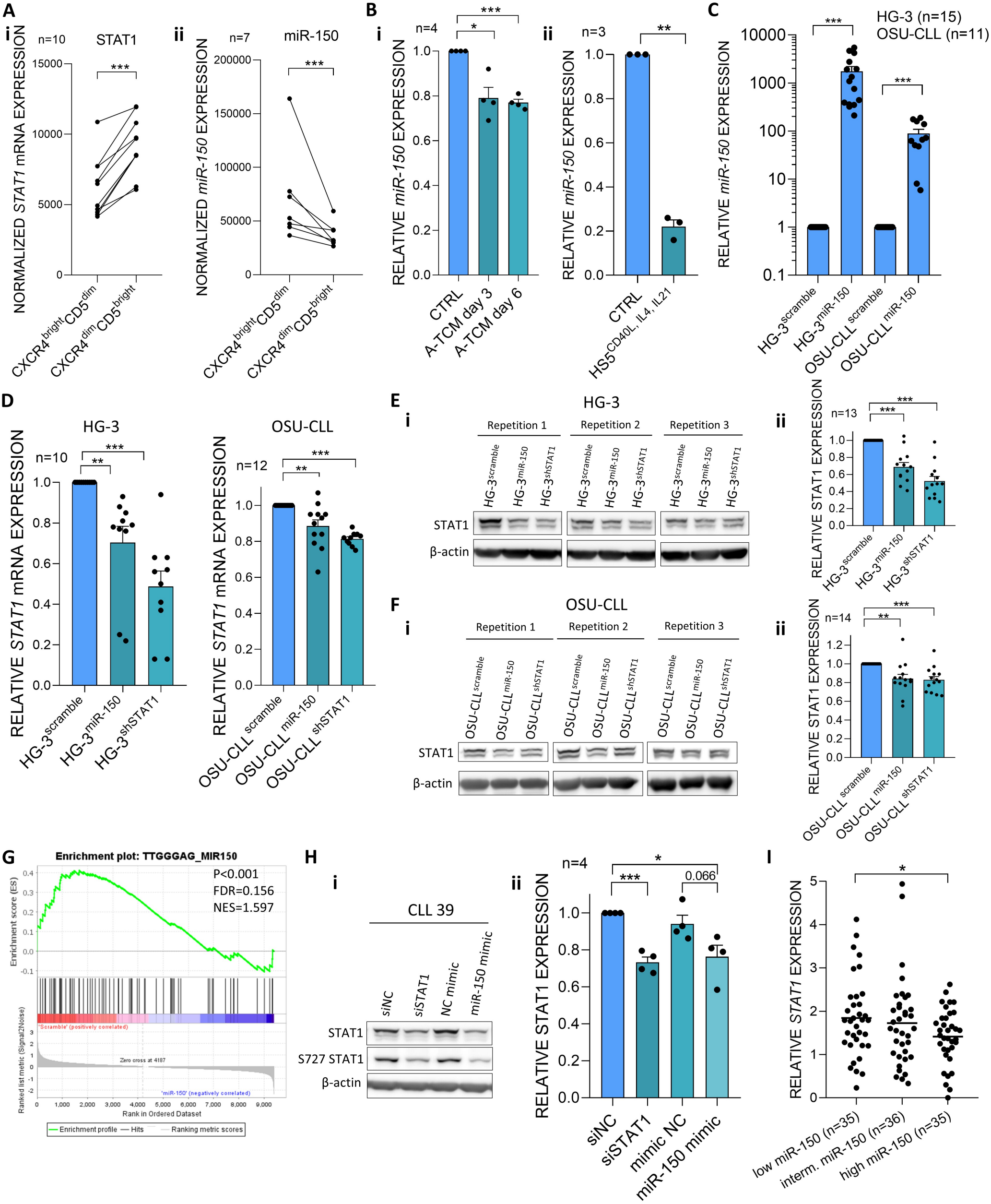
*miR-150* modulates STAT1 expression in CLL cells. **(A)** The expression of *STAT1* mRNA **(i)** and *miR-150* **(ii)** in sorted CXCR4/CD5 subpopulations. **(B)** Relative *miR-150* expression (qRT-PCR) after CLL cell stimulation with 25% conditioned medium from activated T-cells (A-TCM) (day 3 and 6, n=4) **(i)**, or after CLL cell co-culture with the HS5^CD40L-IL4-IL21^ cells (day 7, n=3) **(ii)**. CTRL stands for unstimulated CLL cells. **(C)** Relative *miR-150* expression (qRT-PCR) in HG-3 (n=15) and OSU-CLL (n=11) cells engineered for *miR-150* overexpression (HG-3^miR-150^ and OSU-CLL^miR-150^) or expressing the control construct (HG-3^scramble^ and OSU-CLL^scramble^). **(D)** *STAT1* mRNA levels in HG-3 (qRT-PCR, n=10) and OSU-CLL (qRT-PCR, n=12) cells overexpressing *miR-150* (HG-3^miR-150^ and OSU-CLL^miR-150^), or shRNA against *STAT1* (HG-3^shSTAT^^1^ and OSU-CLL^shSTAT^^1^), or control construct (HG-3^scramble^ and OSU-CLL^scramble^). **(E)** A representative immunoblot of STAT1 protein levels (n=3 replicates) in HG-3 cells overexpressing *miR-150* (HG-3^miR-150^), or shRNA against *STAT1* (HG-3^shSTAT^^1^), or control construct (HG-3^scramble^) **(i)** and quantification of all analyzed samples (n=13) **(ii). (F)** A representative immunoblot of STAT1 protein levels (n=3) in OSU-CLL cells overexpressing *miR-150* (OSU-CLL^miR-150^), or shRNA against *STAT1* (OSU-CLL^shSTAT^^1^), or control construct (OSU-CLL^scramble^) **(i),** and quantification of all analyzed samples (n=14) **(ii)**. **(G)** The enrichment of *miR-150* signaling (GSEA) in HG-3 cells expressing the control construct (HG-3^scramble^; n=4) compared with HG-3 cells overexpressing *miR-150* (HG-3^miR-150^; n=4). **(H)** A representative immunoblot of STAT1 protein level in primary CLL cells after electroporation (72 hrs) with siRNA against *STAT1* (siSTAT1, 500 nM), non-targeting siRNA (siNC, 500 nM), *miR-150* mimic (1000 nM), and non-targeting miRNA mimic (NC mimic, 1000 nM) **(i),** and quantification of all replicates (n=4) **(ii)**. **(I)** *STAT1* mRNA expression in primary CLL samples (n=106) stratified into terciles according to *miR-150* levels. *p<0.05, **p<0.01, ***p<0.001. Error bars represent standard error of the mean in all relevant panel figures. Characteristics of the primary CLL samples are provided in **supplemental Table 1**.

### IFNγ-STAT1 axis promotes CLL cell proliferation and survival

IL21 presence in CLL niches has been documented previously,^3^ but the presence of IFNs in CLL lymph nodes (LNs) might seem counterintuitive given the relatively immunologically “cold” microenvironment.^32,33^ Interferons were the strongest stimuli for STAT1 activation (**Figure 2D**), and the proliferative CXCR4^dim^CD5^bright^ subpopulation shows enrichment of type II IFN (IFNγ) signaling (**supplemental Figure 6A**). Analysis of scRNA-seq data from CLL LNs identified CD8+ and CD4+ T-cells and NK-cells as the most likely sources of IFNγ (**Figure 5A, supplemental Figure 6B**), whereas IFNα and IFNβ expression was not detected in any cell population. Indeed, we detected soluble IFNγ presence in CLL LNs by immunohistochemistry (n=9), and both S727 and Y701 pSTAT1 were present in CLL LNs, accompanied by infiltrating CD4+ and CD8+ T-cells (**Figure 5B, supplemental Figure 7-9**), while NK-cells were hardly detectable (**supplemental Figure 8C**). Indeed, soluble IFNγ was produced by CD3/CD28-activated autologous CLL T-cells and, at a lower level, by resting T-cells (ELISA, **supplemental Figure 10A**). We also confirmed the production of IL21 by CLL T-cells (**supplemental Figure 10B**).^3^ Notably, CLL cells express relatively high levels of IFNγ receptors (**supplemental Figure 10C**), consistent with responsiveness to very low IFNγ concentrations (5 pg/ml; **Figure 5C**, **supplemental Figure 10D**). Interestingly, CLL cells also induce some *IFNG* expression when co-cultured with T-cells (**supplemental Figure 10E**) or exposed to T-cell-conditioned media (**Figure 5D**), suggesting a possible positive feedforward loop. IFNγ treatment alone robustly increased the viability of primary CLL cells in both short- (24 hrs, **Figure 2E**) and long-term (7 days) cultures (42% vs. 86%, n=10, P<0.001; **Figure 5E**). IFNγ stimulation not only enhanced viability but also increased CLL cell proliferation in combination with a pro-proliferative cytokine mix (64% vs. 76%, n=10, P=0.02; **Figure 5F, supplemental Figure 10F**). Additionally, MEC1 cells, which have constitutive STAT1 phosphorylation, had reduced proliferation following STAT1-depletion via CRISPR-mediated editing (Cas9-RNP electroporation; **Figure 5G**). Importantly, STAT1 knockdown in primary CLL cells (Cas9-RNP electroporation) similarly impaired proliferation induced by the pro-proliferative mix with IFNγ (IFNγ, IL21, CD40L, IL4, anti-IgM, CpG; **Figure 5H, supplemental Figure 10G**).

**Figure 5.**
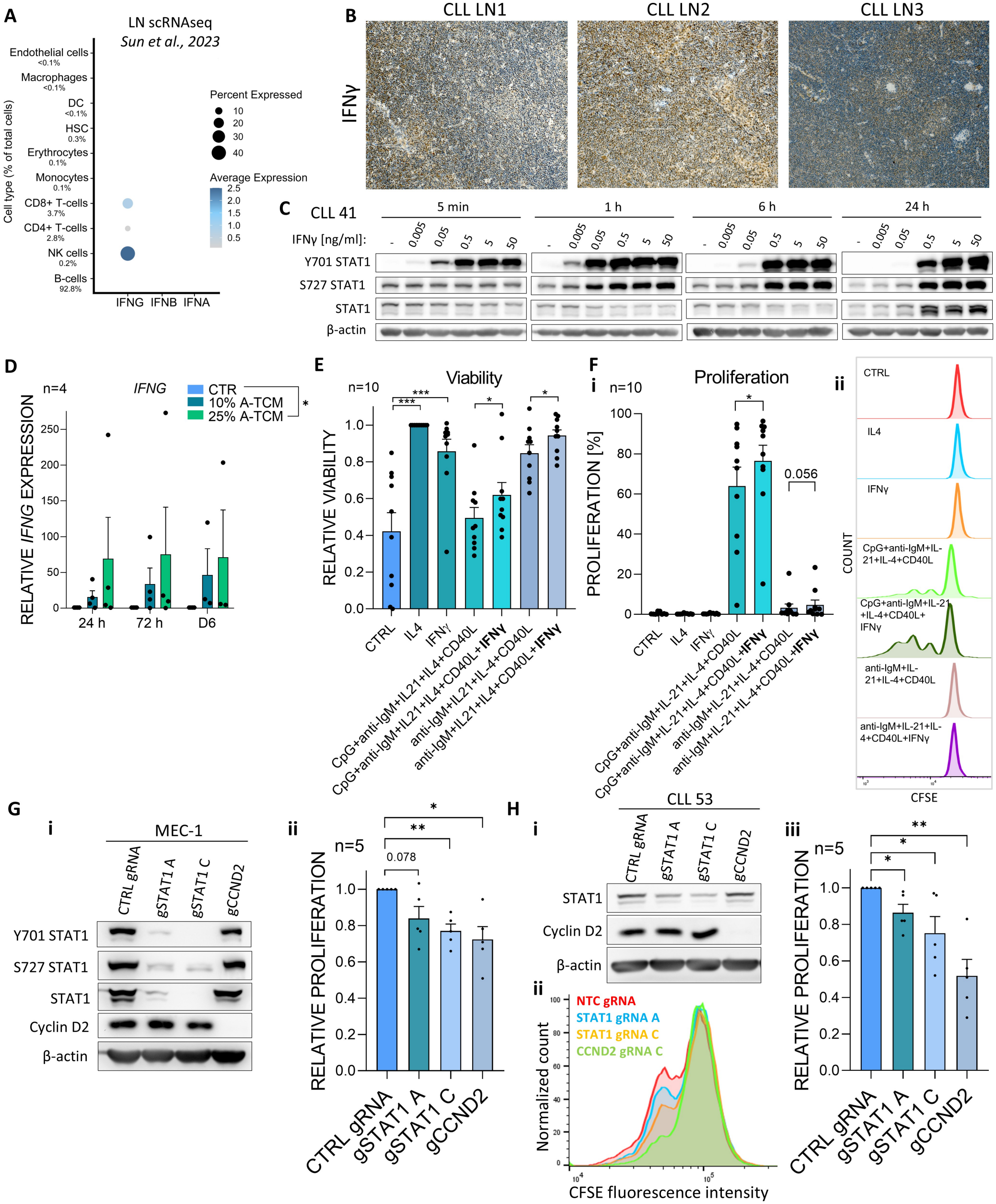
IFNγ increases proliferation and viability of primary CLL cells. **(A)** *IFN* mRNA expression in various cell types in the scRNA-seq data from lymph node CLL biopsies (dataset GSE161610). The % below cell type labels indicates their relative abundance in the sample. **(B)** Representative immunohistochemistry analysis of IFNγ protein expression in CLL lymph nodes (all samples [n=9] are shown in **supplemental** Figure 7A). Images were acquired using a 20× objective. **(C)** A representative immunoblot of STAT1 levels and its phosphorylation [Y701, S727] after primary CLL cell stimulation with the indicated IFNγ concentrations (0.005-50 ng/ml) or vehicle (5 min - 24 hrs). **(D)** *IFNG* mRNA expression (qRT-PCR) after stimulation of primary CLL cells (n=4) with 10% or 25% A-TCM. **(E)** Relative viability of primary CLL cells (n=10) cultured on plastic and treated for 7 days with the indicated factors, or vehicle. The following concentrations were used: 10 ng/ml IL4, 10 ng/ml IFNγ, 25 ng/ml IL21, 10 μg/ml soluble anti-IgM, 1 μg/ml CD40L, 1 μg/ml CpG. Cell viability (7AAD staining) is shown relative to the IL4 condition because viability in the unstimulated controls was highly variable. **(F)** Proliferation of primary CLL cells (n=10) stimulated for 7 days with the same conditions as in [E] **(i)**, and representative CFSE plots from one CLL sample **(ii)**. **(G) (i)** A representative immunoblot of STAT1 and CCND2 levels in MEC1 cells electroporated with Cas9-RNP complex with two different gRNAs against STAT1 (gSTAT1 A,C), or CCND2 (gCCND2), or control gRNA (CTRL gRNA). **(ii)** The relative proliferation (CFSE dilution visualized as 1/CFSE MFI) in MEC1 cells with STAT1 or CCND2 knockdown (as described in [Gi]). **(H) (i)** A representative immunoblot of STAT1 and CCND2 levels in primary CLL cells electroporated with Cas9-RNP complex with two different gRNAs against STAT1 (gSTAT1 A,C), or CCND2 (gCCND2), or control gRNA (CTRL gRNA) (9 days post-transfection). Two days after transfection, primary CLL cells were stimulated (for 7 days) by the proliferative mix of IFNγ, IL21, CD40L, IL4, anti-IgM, CpG (see supplemental Methods). (**ii**) Representative CFSE staining in CLL cells transfected with two different gRNAs against STAT1 (gSTAT1 A,C), or CCND2 (gCCND2), or control gRNA (CTRL gRNA). **(iii)** The relative proliferation (visualized as relative percentage of divided cells) 9 days post-transfection in primary CLL cells with STAT1 or CCND2 knockdown (as described in [Hi]). *p<0.05, **p<0.01, ***p<0.001. Error bars represent standard error of the mean in all relevant panel figures. Characteristics of the primary CLL samples are provided in **supplemental Table 1**.

Besides IFNγ, IL21 also induces STAT1 phosphorylation, predominantly at Y701, and CLL cells respond to very low IL21 amounts (1 ng/ml; **Figure 2D, supplemental Figure 11A**). STAT1 phosphorylation (Y701) was also increased when IL21 was added to HS5 stromal cells expressing CD40L and IL4 (**Figure 6A**, **supplemental Figure 11B**). IL21 markedly increases (∼10-fold) the proliferation of CLL cells when added to CLL co-culture with HS5^CD40L-IL4^ stromal cells (6% vs. 54%, P=0.010, n=4; **Figure 6B**). Importantly, *STAT1* deletion in primary CLL cells (via Cas9-ribonucleoprotein complex) reduced their proliferation induced by HS5^CD40L-IL4-IL21^ co-culture and this was comparable to *MYC* deletion (n≥5, **Figure 6C, supplemental Figure 11C**). Intracellular STAT1 and Ki67 staining (flow cytometry) confirmed reduced Ki67 in STAT1-deficient primary CLL cells, including after gating for equal cell size (**supplemental Figure 11D,E**). In summary, IFNγ is present in the CLL lymph node microenvironment and activates STAT1, thereby supporting CLL cell proliferation and survival.

**Figure 6.**
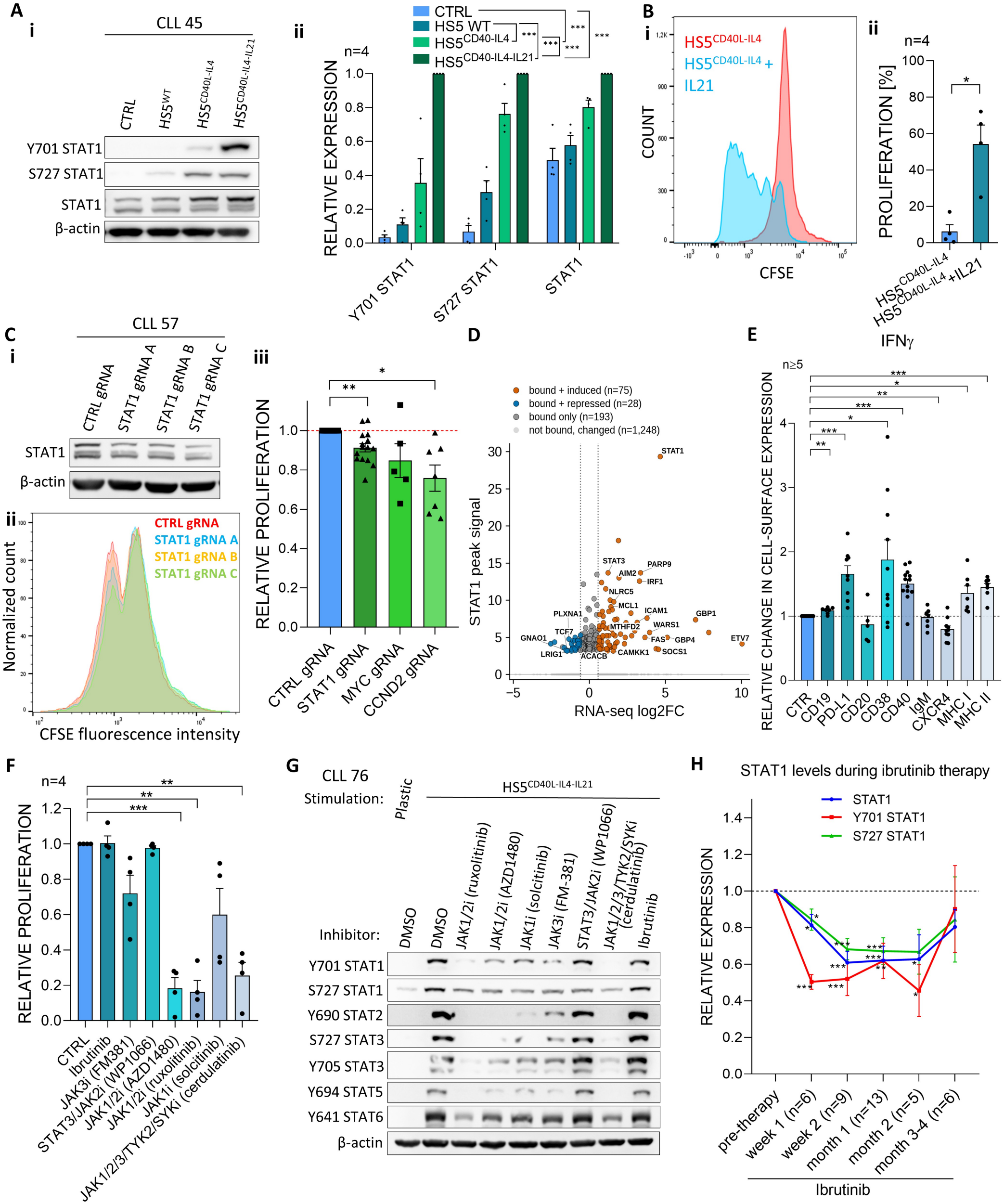
JAK1/2 inhibitors block STAT1 phosphorylation and CLL cell proliferation. **(A)** A representative immunoblot **(i)** and quantification **(ii)** for STAT1 levels and phosphorylation after primary CLL cell culture (n=4, 24 hrs) with HS5 wild-type cells (HS5^WT^), or HS5 cells engineered for expression of CD40L and IL4 (HS5^CD40L-IL4^) or CD40L and IL4 and IL21 (HS5^CD40L-IL4-IL21^). **(B)** Effect of IL21 (5 ng/ml) added to the HS5^CD40L-IL4^ co-culture on CLL cell proliferation (n=4, 7 days). A representative CFSE plot **(i)** and the quantification of primary CLL cell proliferation in all replicates (n=4) **(ii)**. **(C)** Primary CLL cells were co-cultured on irradiated HS5^CD40L-IL4-IL21^ cells for 3 days, subsequently electroporated with Cas9-RNP complexes containing the indicated gRNAs, and further co-cultured with HS5^CD40L-IL4-IL21^ cells (additional 8 days, see supplemental Methods). Representative immunoblot (4 days post-electroporation) showing STAT1 protein levels in cells electroporated with three different gRNAs targeting *STAT1* (gSTAT1 A,B,C), or a non-targeting control gRNA (CTRL gRNA) **(i)**. Representative CFSE staining in CLL cells transfected with CTRL gRNA or three independent *STAT1*-targeting gRNAs **(ii)**. Quantification of relative proliferation (CFSE dilution visualized as 1/CFSE MFI) in CLL cells following editing of *STAT1*, *MYC*, or *CCND2* (normalized to the CTRL gRNA condition, STAT1 gRNAs are grouped together, n≥5) **(iii)**. **(D)** STAT1 binding and transcriptional response after IFNγ stimulation. The correlation of STAT1 ChIP-seq peak signal (vs. IgG; y-axis) plotted against the RNA-seq log2 fold-change in expression (IFNγ treatment vs. vehicle [24 hrs]; x-axis) for every STAT1-bound gene. **(E)** Relative expression of cell-surface molecules (CD19, PD-L1, CD20, CD38, CD40, IgM, CXCR4, MHC I, MHC II) on primary CLL cells following treatment (48 hrs) with IFNγ (10 ng/ml) or vehicle (CTRL). CD19 showed only minor changes, which may reflect changes in cell size. **(F)** Effect of multiple JAK inhibitors (1 µM) or vehicle (CTRL) on proliferation (day 7) of CLL cells co-cultured with irradiated HS5^CD40L-IL4-IL21^ cells. **(G)** A representative immunoblot of STAT protein family phosphorylation in primary CLL cells co-cultured with HS5^CD40L-IL4-IL21^ and treated with a panel of JAK inhibitors (1 µM, 24 hrs) or vehicle (DMSO). Plastic stands for control unstimulated CLL cells. **(H)** The relative STAT1 expression and phosphorylation [Y701, S727] in CLL samples obtained before (Pre) and during ibrutinib therapy *in vivo*. *p<0.05, **p<0.01, ***p<0.001. Error bars represent standard error of the mean in all relevant panel figures. Characteristics of the primary CLL samples are provided in **supplemental Table 1**.

### STAT1 shapes the transcriptional response to IFNγ in CLL cells

To directly map the transcriptional targets of STAT1, we combined genome-wide STAT1 ChIP-seq with RNA-seq in IFNγ-stimulated primary CLL cells. The STAT1-bound regions (ChIP-seq) were significantly enriched for the canonical STAT1 γ-activated sequence (GAS) motif (2.2-fold; P=1.1×10⁻¹²), confirming sequence-specific binding (**supplemental Figure 12A,B**). ChIP-seq identified 1742 STAT1-binding peaks (score>13; **supplemental Table 5**), while RNA-seq revealed 1351 differentially expressed genes following IFNγ treatment (Padj<0.05, fold-change>1.5, baseMean>10; **supplemental Table 6**). Integration of these datasets identified 103 genes directly bound by STAT1 and simultaneously induced or repressed by IFNγ (**Figure 6D**, **supplemental Figure 12C**, **supplemental Table 7**). Pathway and TF analysis of STAT1-bound genes confirmed enrichment of IFNγ and STAT1 signaling (**supplemental Figure 12D**). Functional classification of genes bound by STAT1 and induced by IFNγ identified a role in interferon signaling (*STAT1, STAT3, IRF1, IRF8, GBP1*), metabolism (*WARS1, MTHFD2*), and the stress response (*ETV7, PARP9*) (**supplemental Figure 13,14**). STAT1 also directly bound a regulatory region proximal to its own promoter and prominently induced its expression (**supplemental Figure 13**), suggesting a feed-forward loop. STAT1 also directly regulated both arms of the apoptotic balance, i.e., it induced the pro-survival regulators *MCL1, BCL3,* and *BCL6*, as well as the pro-apoptotic genes *FAS, CASP7,* and *AIM2* (**supplemental Figures 15, 16,** see later **Figure 7D** for *MCL1*). However, the net effect favored anti-apoptotic signaling as IFNγ clearly decreased spontaneous CLL apoptosis *in vitro* (**Figure 5E**). Interestingly, the cell-cycle drivers *CCND1* and *CCNE1* were strongly induced (fold-change 2.3-2.9), without a detectable STAT1 binding peak. Similarly, the immune-evasion and antigen-presentation genes (*CD274* encoding PD-L1*, B2M*) and *CD40* were induced by IFNγ, but not directly bound by STAT1 (**supplemental Table 7**). Indeed, IFNγ stimulation upregulated CD40 on the CLL cell surface (fold-change ∼1.50; **Figure 6E, supplemental Figure 17A)**. IFNγ also significantly upregulated cell-surface molecules involved in antigen presentation (MHC I/II), immune checkpoint signaling (PD-L1), and B-cell activation (CD38) while downregulating CXCR4 and CD20 on the cell-surface (**Figure 6E, supplemental Figure 17A**). All tested receptors showed a similar trend after CLL cell stimulation with activated T-cell media (**supplemental Figure 17B**). Overall, IFNγ-activated STAT1 directly promotes pro-survival programs while indirectly inducing proliferation, immune evasion, and CD40 expression in CLL cells.

**Figure 7.**
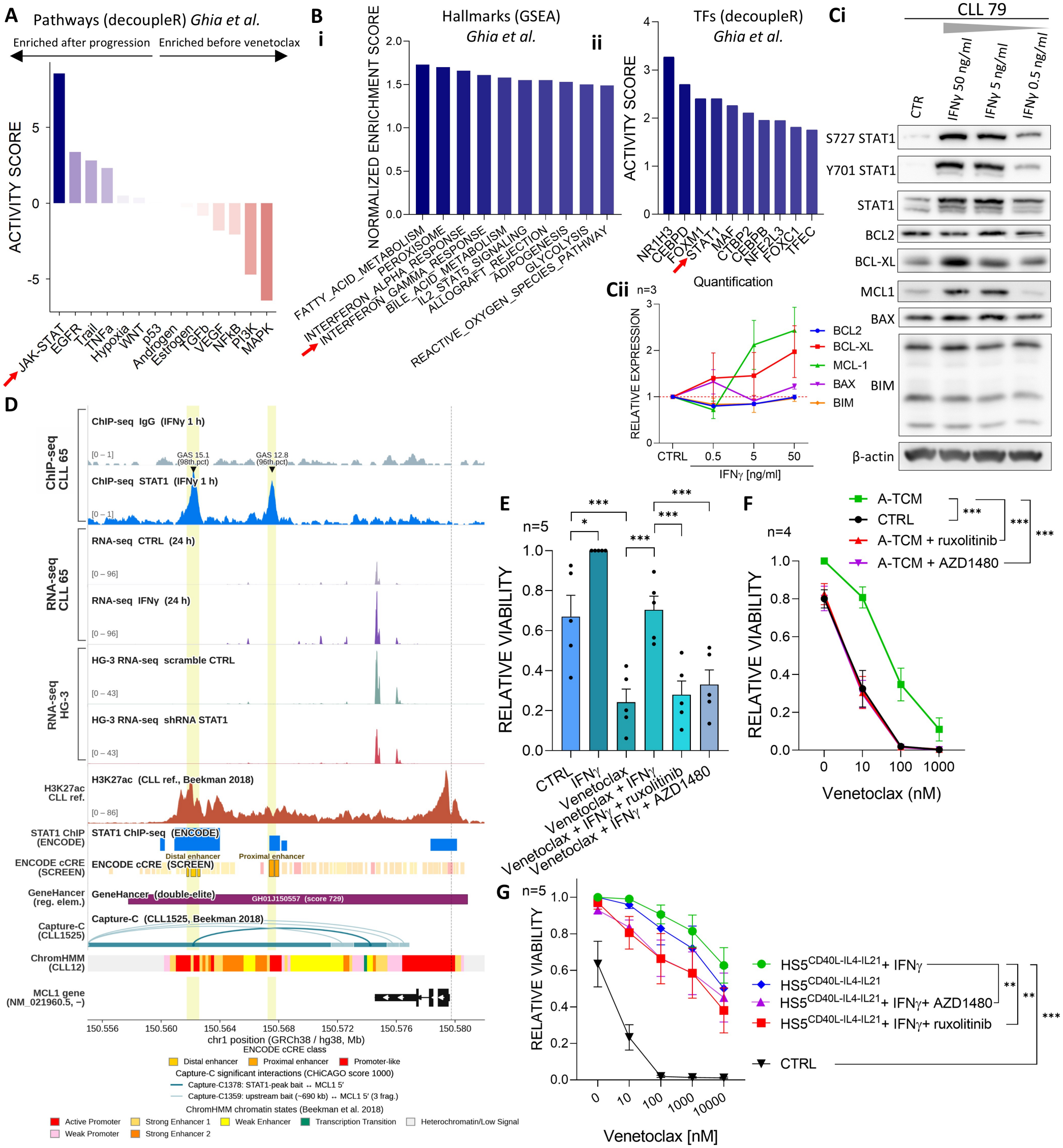
IFNγ-induced venetoclax resistance is blocked by inhibition of the JAK1/2-STAT1 axis. (**A**) The pathway activity (decoupleR) in CLL samples obtained before venetoclax therapy and after progression (dataset GSE192685^35^; n=7 pairs, in blue enrichment after progression). (**B**) GSEA analysis (Hallmark gene set) with the top 10 pathways enriched in CLL samples that progressed on venetoclax therapy (dataset GSE192685 from ref.^35^) (**i**), and enrichment of STAT1 signaling in post-venetoclax CLL samples according to decoupleR analysis (**ii**). **(C)** Representative immunoblot of BCL2 family members in a primary CLL sample treated (24 hrs) with three IFNγ concentrations (**i**), and quantification in 3 replicates (**ii**). **(D)** The STAT1 binding in the MCL1 locus (chr1:150,555,000–150,582,000, hg38, *MCL1* gene NM_021960, − strand). The STAT1 binding (ChIP-seq) in a primary CLL sample after IFNγ stimulation for 1 hr (STAT1 ChIP (IFNγ)). H3K27ac and chromatin accessibility states (ChromHMM) were obtained from the CLL epigenome study,^13^ and regulatory elements (ENCODE cCREs, GeneHancer elements) were extracted from databases. Two STAT1 peaks (yellow; triangles) lying ∼12.2 and ∼17.6 kb downstream of the *MCL1* TSS overlap with the ENCODE enhancer cCREs and GeneHancer element GH01J150557, and coincide with H3K27ac (marker of active regulatory elements). STAT1 peaks: A, chr1:150,561,727–150,562,591; B, chr1:150,567,235–150,567,810 (yellow). Triangles mark GAS motifs (A: 97.9th percentile; B: 95.5th percentile). Peaks overlap enhancer cCREs (A: EH38E1383666/667/668, distal; B: EH38E1383678/679, proximal) and GeneHancer GH01J150557 (score 729). RNA-seq tracks from the same CLL sample (control, IFNγ 24 hrs) and HG-3 cells (scramble, STAT1 shRNA) are included. **(E)** Resistance to venetoclax following stimulation with IFNγ (n=5, 10 ng/ml). Viability of primary CLL cells treated for 24 hrs with IFNγ or vehicle (CTRL), and in combination with JAK inhibitors AZD1480 or ruxolitinib (1 µM), followed by treatment with venetoclax (10 nM) for an additional 24 hrs. Cell viability (7AAD staining) is shown relative to the IFNγ condition. **(F)** Viability of primary CLL cells (n=4) stimulated with activated T-cell media (A-TCM, 10%) and treated with JAK inhibitor and venetoclax combination. Cells were first stimulated for 24 hrs with A-TCM and treated simultaneously with JAK inhibitors AZD1480 or ruxolitinib (1 µM), followed by treatment with various venetoclax doses (10 nM-1 μM, additional 24 hrs). Cell viability (7AAD/DiOC6 staining) is shown relative to the A-TCM condition. **(G)** Viability of primary CLL cells (n=5) treated with JAK inhibitor and venetoclax in primary CLL cells co-cultured with HS5^CD40L-IL4-IL21^ cells with the addition of IFNγ (10 ng/ml) into the culture media (HS5^CD40L-IL4-IL21^+IFNγ), or cultured on plastic (CTRL). Cells were first co-cultured with HS5^CD40L-IL4-IL21^+IFNγ (24 hrs), and treated simultaneously with JAK inhibitors AZD1480 or ruxolitinib (1 µM), followed by treatment with various venetoclax doses (10 nM-10 μM) for an additional 24 hrs. Cell viability (7AAD staining) is shown relative to the HS5^CD40L-IL4-IL21^+IFNγ condition. *p<0.05, **p<0.01, ***p<0.001. Error bars represent standard error of the mean in all relevant panel figures. Characteristics of the primary CLL samples are provided in **supplemental Table 1**.

### JAK1/2 inhibitors block CLL cell proliferation

The data above revealed that IFNγ and IL21 activate STAT1 and contribute to CLL cell survival and proliferation. IFNγ activates JAK1/2, and IL21 activates JAK1/3 in primary CLL cells (**supplemental Figure 18A**). We next tested the possibility of therapeutically targeting the JAK-STAT1 pathway using 6 available JAK inhibitors (no STAT1 inhibitor is available). Additionally, BTKi ibrutinib was included because JAK3 is one of its potential off-targets.^34^ This revealed that AZD1480 (JAK1/2 inhibitor), ruxolitinib (JAK1/2 inhibitor), and cerdulatinib (JAK1/2/3/TYK2/SYK inhibitor) blocked STAT1 phosphorylation and reduced CLL cell proliferation by ∼80% in HS5^CD40L-IL4-IL21^ co-cultures (**Figure 6F**,**G****, supplemental Figure 18B**). The JAK3 inhibitor FM381, the JAK1 inhibitor solcitinib, and the JAK2/STAT3 inhibitor WP1066 only partially blocked CLL cell proliferation, underscoring the importance of blocking both JAK1 and JAK2 kinases and STAT1 phosphorylation for an optimal anti-proliferative effect. Ibrutinib did not affect CLL proliferation in HS5^CD40L-IL4-IL21^ co-cultures under these conditions (**Figure 6F**). However, *in vivo* ibrutinib therapy reduced both STAT1 and pSTAT1 levels (**Figure 6H**), likely by removing CLL cells from direct contact with T-cells in LNs. Together, these data show that JAK inhibitors can block STAT1 phosphorylation and CLL cell proliferation.

### IFNγ induces venetoclax resistance, and this is blocked by JAK inhibitors

We next asked whether IFNγ/IL21-JAK-STAT1 signaling may contribute to venetoclax resistance *in vivo*, as resistance has been linked to CLL:T-cell interactions.^1,7^ Indeed, our analysis of CLL transcriptomes from samples obtained before venetoclax therapy and during disease progression (n=7 pairs, dataset GSE192685^35^) revealed enrichment of JAK/STAT signaling and the IFNγ-STAT1 pathway (GSEA, P<0.001; **Figure 7A,B, supplemental Figure 19A**), whereas no activation of IL21 signaling was observed. Fatty acid metabolism, a known mechanism of venetoclax resistance,^36^ was also enriched in relapsed CLL cells. Consistently, analysis of paired baseline and relapse samples from our CLL14 study (n=29 pairs, our dataset EGAS00001006596^37^) showed increased JAK/STAT and IFNγ-STAT1 signaling after fixed-duration venetoclax-obinutuzumab (**supplemental Figure 19B)**. In line with this, IFNγ treatment of primary CLL cells induced anti-apoptotic proteins MCL1 and BCL-xL, whereas BCL2 levels remained stable (**Figure 7Ci,ii, supplemental Figure 19C**). *MCL1* was also upregulated at the mRNA level, whereas BCL-xL mRNA (*BCL2L1*) was not (**supplemental Figure 19D**). This suggests that IFNγ induces MCL1 transcriptionally, while BCL-xL is increased post-transcriptionally. Upregulation of MCL1 and BCL-xL has been described as a major mechanism of venetoclax resistance and a consequence of CLL–T-cell interactions.^38^ Analysis of our STAT1 ChIP-seq data across BCL2 family members revealed prominent STAT1 binding at the *MCL1* locus (**Figure 7D**). This binding localized to two enhancers downstream of *MCL1* that contain candidate cis-regulatory elements (and GAS-motifs) and an enhancer element (GH01J150557), suggesting that these regions are *MCL1* regulatory elements (**Figure 7D**). Consistent with this, shRNA-mediated STAT1 knockdown reduced *MCL1* levels, supporting STAT1’s direct regulation of *MCL1* (**Figure 7D and supplemental Figure 19E**). Moreover, IFNγ-mediated upregulation of MCL1 was blocked by JAK1/2 inhibition (**supplemental Figure 19F**). Importantly, IFNγ treatment, but not IL21, markedly rescued CLL cells from venetoclax-induced apoptosis (relative viability 24% vs. 70%, n=5, P<0.001), and this was fully reversed by JAK inhibition (ruxolitinib or AZD1480; **Figure 7E, supplemental Figure 19F,G**). We next tested the effects of conditioned T-cell medium (A-TCM) on venetoclax sensitivity, as it contains high IFNγ concentrations (**supplemental Figure 10A**) and multiple other factors that more closely mimic CLL:T-cell interactions *in vivo*. A-TCM triggered venetoclax resistance (relative viability 33% vs. 81%, P=0.006; 10 nM venetoclax), and treatment with JAK1/2 inhibitors (ruxolitinib or AZD1480) resulted in a complete re-sensitization to venetoclax (**Figure 7F**). We next tested the combination of venetoclax and JAK/STAT inhibition in another model mimicking CLL/T-cell interactions, i.e., HS5^CD40L-IL4-IL21^ co-culture^4^ with or without IFNγ addition. HS5^CD40L-IL4-IL21^±IFNγ co-cultures induced robust venetoclax resistance (∼1,500-fold increase in IC_50_), and both JAK inhibitors significantly reduced this protection (**Figure 7G, supplemental Figure 19H**). Altogether, these data demonstrate that JAK/STAT inhibition disrupts microenvironmental signaling and represents a promising therapeutic strategy in combination with venetoclax.

## Discussion

It remains unclear which microenvironmental factors are most important for CLL cell proliferation and in what combinations. We identified an IFNγ-JAK-STAT1 axis as central to the proliferative CLL phenotype and changes in gene expression following CLL:T-cell interactions. Moreover, IFNγ-STAT1 signaling promotes robust venetoclax resistance through *MCL1* transcriptional activation, which can be blocked by JAK inhibitors.

Normal and malignant B-cell biology is orchestrated by multiple TFs required for B-cell proliferation and survival. Several TFs have been implicated in regulating CLL activation during microenvironment interactions, including NFκB, MYC, E2F, LEF1, FOXP1, STAT6, and STAT3.^8–12,25^ We have utilized transcriptomic data from paired lymph node-derived and peripheral blood CLL cells to investigate which TF(s) are most likely responsible for the gene expression differences linked to CLL activation in the microenvironment. This analysis, using multiple tools (IPA, GSEA, decoupleR), predicted STAT1, an understudied STAT family member, as a key mediator of CLL activation in immune niches. Testing a panel of 16 microenvironmental factors identified IFNγ and IL21 produced by T-cells as the main inducers of STAT1-activating phosphorylation and of its total levels. Indeed, the analysis of a large panel of phosphoproteins revealed that STAT1, together with STAT3, are the two key TFs induced by T-cell-produced factors. STAT3 has been extensively studied in BCR signaling and metabolic pathways in CLL,^11,18^ but the role of STAT1 remained unexplored. A CRISPR-mediated knockdown of *STAT1* in MEC1 cells and primary CLL cells demonstrated that STAT1 significantly contributes to leukemia cell proliferation to an extent similar to MYC. In line with this, multi-omics analysis associated STAT1 expression with the proliferative drive and CLL cell doubling time.^9^ Indeed, higher STAT1 levels associated with shorter TTFT, TFS, and OS in multiple CLL cohorts.

Interestingly, unstimulated primary CLL cells harbor exceptionally high levels of *miR-150*,^25^ approximately 1000-fold higher than in CLL-derived cell lines and ∼30-fold higher than in our CLL cell line models engineered for *miR-150* overexpression. Thus, in primary CLL cell, *miR-150* likely efficiently represses its target mRNAs. Notably, high *STAT1* levels are inversely correlated with *miR-150* expression, and we demonstrated that *miR-150* represses *STAT1* and that its lower levels in LN-derived CLL cells contribute to the higher STAT1 levels. Lower *miR-150* levels increase the propensity of BCR signaling^25^, and here we reveal that they also contribute to synchronizing this with CLL:T interactions, a process required for optimal proliferation of B-cells.^39^

IL21 expression by T-cells in CLL niches has been documented,^3^ and its addition to CD40L and IL4 dramatically increases the CLL cell proliferation rate *in vitro* (6% vs. 54%). IL21 has also been reported to induce apoptosis of CLL cells^40,41^ and, in CD40-stimulated cells, to sensitize to venetoclax via STAT3-dependent Bcl-XL reduction^42^. IL21 can decrease CLL cell viability at concentrations >25 ng/ml,^4,41^ but we did not observe apoptosis after 3-day stimulation with 10 ng/ml, suggesting that the outcome of IL21 signaling depends on its concentration and on the presence of other microenvironmental factors, such as CD40L and IL4. On the other hand, the presence of IFNγ in CLL LNs might seem counterintuitive given the relatively immunologically “cold” microenvironment.^32,33^ Previous studies reported that IFNγ promotes the survival of CLL cells *in vitro*,^43,44^ but its presence in the CLL microenvironment had not been documented. We revealed IFNγ expression in CLL LNs by immunohistochemistry, together with the presence of phosphorylated STAT1 in CLL cells, and scRNA-seq analysis suggested that T-cells are the main source of IFNγ (while IFNα/β are not detectable in CLL LNs). In line with our results, previous studies showed that even though T-cells in CLL are exhausted, both CD4+ and CD8+ T-cells retain the capacity to produce high amounts of IFNγ and CD4+ T-cells produce IL21.^3,23^ Proliferating CLL cells are often located in proximity to activated helper T-cells in LNs,^45^ which produce IFNγ and display a Th1-like phenotype.^5^ Consistent with our findings, IFNγR blockade significantly reduced CLL cell proliferation in NSG mice engrafted with primary CLL cells and autologous T-helper cells.^46^ Our analysis of scRNA-seq data indicates that CD8+ T-cells are the predominant IFNγ source, and it has been shown that CLL has an increased CD8+ T-cell proportion.^6,47^ However, the scRNA-seq data are not capturing macrophage content sufficiently to determine whether macrophages also contribute to IFNγ production. Furthermore, CLL cells can also produce some IFNγ through autocrine mechanisms.^43^

Although our data focus on LN-associated IFNγ activity, elevated serum IFNγ levels have also been reported in CLL as part of a cytokine signature associated with more aggressive disease.^48^ Notably, a recent study in B-cell lymphomas demonstrated that tumor-reactive IFNγ-expressing CD8+ T-cells progressively accumulate during disease progression, and this associates with inferior survival.^49^ IFNγ may reshape macrophage function in DLBCL, as IFNγ-producing CD8+ T-cells induce an SLAMF7+PD-L1+ macrophage state that reinforces T-cell exhaustion by providing inhibitory signals.^50^ Increased IFNγ signaling has also been reported in a mouse model of Richter syndrome.^51^ An important question is why exhausted T-cells in CLL continue to produce IFNγ. Evidence from T-cell exhaustion during chronic viral infections shows that loss of IFNγ production is a late event in this process,^52^ possibly explaining its persistence in CLL. The precise stimuli driving its production in CLL remain unclear, but chronic antigenic stimulation could be a factor.

We further show that IFNγ treatment of primary CLL cells induced the anti-apoptotic proteins MCL1 and BCL-xL, and very efficiently protected CLL cells from spontaneous apoptosis. We demonstrate that STAT1 directly induces *MCL1* transcription in CLL cells by binding to two enhancer elements. Notably, JAK1/2 inhibitors such as ruxolitinib and AZD1480 effectively blocked STAT1 phosphorylation, MCL1 induction, and CLL cell proliferation induced by T-cell factors, whereas inhibitors that primarily only block JAK3 or JAK2 were not sufficiently effective. Moreover, IFNγ signaling was enriched in CLL cells relapsing on venetoclax therapy *in vivo* compared to pre-therapy samples (**Figure 7A,B, supplemental Figure 19A,B**). Indeed, *in vitro*, IFNγ markedly reduced venetoclax-induced apoptosis of primary CLL cells (10 nM). It has previously been demonstrated that NFκB signaling triggered by CD40 induces venetoclax resistance^1,53^, and our data reveal an additional novel STAT1-mediated mechanism. Previous studies attributed IFNγ-induced survival and venetoclax protection to STAT3^44,54^ or to p38 MAPK,^55^ rather than to STAT1, the canonical mediator of IFNγ signaling.^56^ In our experiments, IFNγ induced STAT1 but not STAT3 phosphorylation. None of these studies tested STAT1 dependence of MCL1 induction or mapped STAT1 binding sites. We therefore propose a more direct mechanism, in which STAT1 promotes *MCL1* transcription, although a contribution of p38 MAPK cannot be excluded. Shao et al. reported increased BCL2 protein after IFNγ,^54^ whereas BCL2 was stable in our experiments. We observed increased BCL-xL protein, which is particularly important for venetoclax resistance in CD40-stimulated cells.^53^ However, *BCL2L1* mRNA (encoding BCL-xL) did not change and we found no STAT1 binding at its locus, suggesting a rather indirect mechanism of BCL-xL induction. Importantly, JAK1/2 inhibitors ruxolitinib and AZD1480 were able to overcome venetoclax resistance mediated by IFNγ alone, or even in models of very strong venetoclax resistance that combined IFNγ and HS5^CD40L-IL4-IL21^ cells, or CLL exposure to media from activated T-cells. Importantly, unlike CD40 signaling, IL21 and IFNγ are relatively readily targetable by EMA/FDA-approved JAK1/2 inhibitors, such as ruxolitinib. Notably, a phase II study in CLL revealed that ruxolitinib as monotherapy is well tolerated and induces peripheral blood lymphocytosis and lymphadenopathy reduction, quite similar to BTKi. However, ruxolitinib had limited efficacy as a single-agent.^57,58^ In combination with ibrutinib, ruxolitinib was well tolerated without dose-limiting toxicities,^59^ although another study found no additional clinical benefit.^60^ Our data indicate that its combination with venetoclax might be more rational and effective.

In summary, we demonstrate for the first time that STAT1 mediates CLL cell activation via IFNγ and IL21, thereby supporting CLL cell survival and proliferation. IFNγ-activated STAT1 directly regulates *MCL1* transcription, linking T-cell signals to venetoclax resistance. These leukemia-promoting mechanisms can be targeted by JAK1/2 inhibitors such as ruxolitinib (summarized in **Figure 8**).

**Figure 8.**
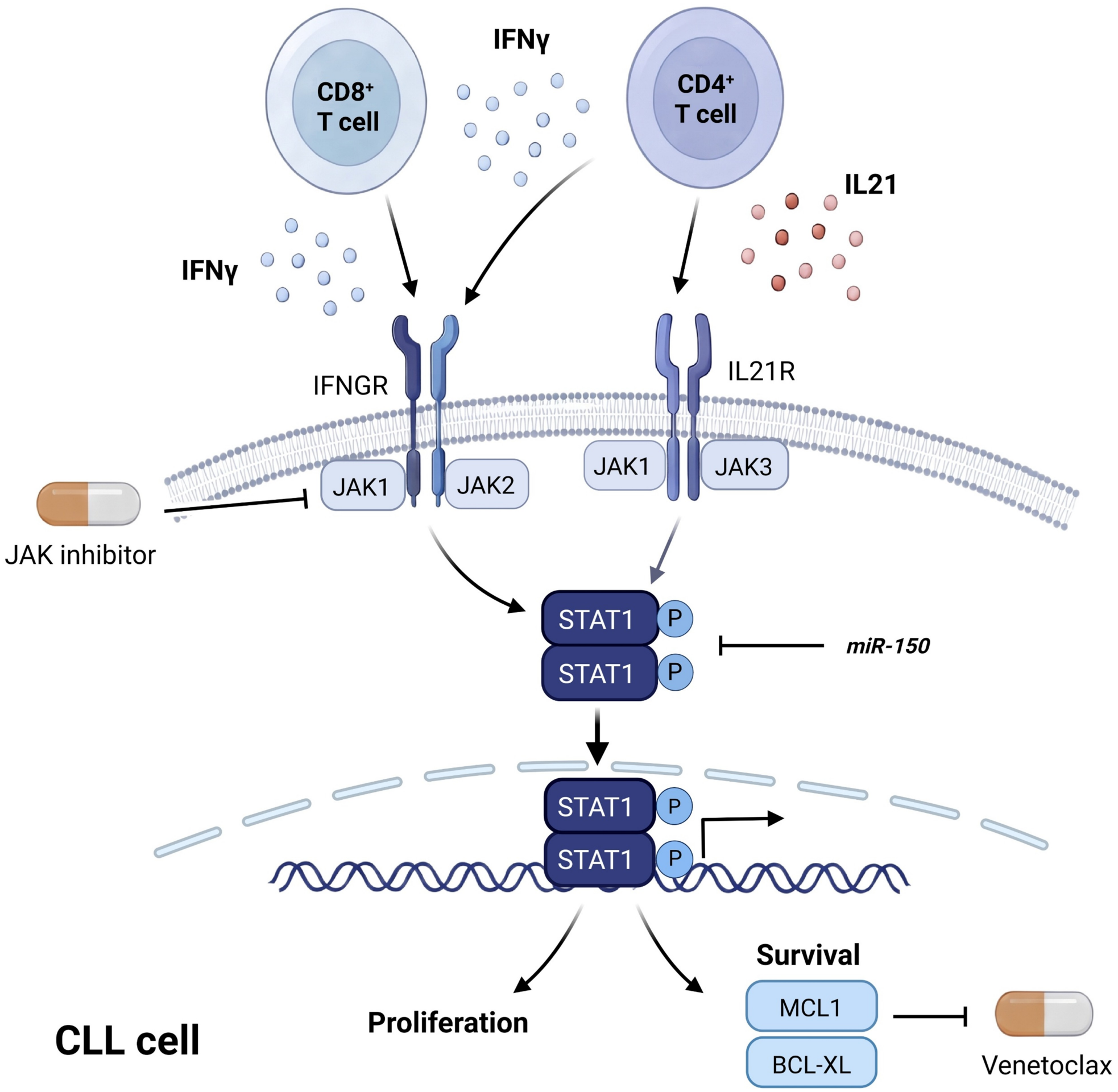
A summary of STAT1’s role in CLL cell proliferation and venetoclax resistance. IFNγ and IL21 are produced by T-cells (IFNγ by CD4+ and CD8+ cells, IL21 by CD4+ Tfh cells) and induce STAT1 phosphorylation, its nuclear translocation, and transcriptional activation of STAT1 target genes. This increases pro-proliferative and pro-survival gene expression programs, including MCL1 and BCL-xL upregulation and venetoclax resistance. Especially IFNγ induces prominent venetoclax resistance, and JAK1/2 inhibitors can be utilized to block this and re-sensitize cells to venetoclax. *STAT1* mRNA is regulated by *miR-150* in the context of microenvironmental interactions.

## Acknowledgements

Supported by the Ministry of Health of the Czech Republic in cooperation with the Czech Health Research Council under project No. NW24-03-00369. This work was supported by Czech Science Foundation (grant No.25-15368X) and by Ministry of Education, Youth and Sports within programme Inter-Excellence II, INTER-ACTION (LUAUS26082). This project has received funding from the European Union’s Horizon EUROPE research and innovation programme under grant agreement No 101136453. This document reflects the view of Alliance4Life´s consortium and the European Commission is not responsible for any use that may be made of the information it contains. Institutional support: MH CZ-DRO (FNBr, 65269705), MUNI/A/1733/2025, Supported by the Ministry of Health of the Czech Republic in cooperation with the Czech Health Research Council within the National Institute for Cancer Research, project No. NW26A-NUVR. We acknowledge the CF Genomics and the CF Bioinformatics supported by the National Centre for Medical Genomics (NCMG) research infrastructure (LM2023067 funded by MEYS CR) for their support with obtaining scientific data presented in this paper. We thank Eva Ondrouskova for providing the FISH data used in this study. Schematic illustrations were created using BioRender.com.

## Author Contributions

M.B. designed the study and experiments, performed experiments, analyzed data, interpreted data, and wrote the paper; E.B. and J.Z. performed experiments and analyzed data; P.F.Z. assisted with experiments and interpreted data; K.M. and L.K. performed immunohistochemistry staining; D.F. and K.H. performed bioinformatic analysis; J.V. assisted with the ChIP-seq experiment; L.O., V.S., A.P., S.P. and M.D. provided samples; A.R., O.A., K.F., S.M.F. and J.R.B. provided data; M.M. designed the study, interpreted data, and wrote the paper. All authors edited and approved the paper for submission.

## Competing Interests

The authors declare no competing financial interests.

## Data Availability Statement

The RNA-seq analysis results may be found in a data supplement available with the online version of this article. For other original data, please contact the corresponding author.

## Notes

### Competing Interest Statement

The authors have declared no competing interest.

