## Supplemental Data for "Role of IFNγ-STAT1 Signaling in Microenvironment-Induced Proliferation and Venetoclax Resistance of CLL Cells"

### Supplemental Materials


***Boudny et al.***

Correspondence:
Marek Mraz, M.D., Ph.D.
Professor of Oncology
Central European Institute of Technology, Masaryk University
Kamenice 5, 625 00 Brno, Czech Republic
E-mail: marek.mraz@email.cz
Tel.: +420 549498143


**1) Supplemental Methods**
**2) Supplemental Tables: 1**
**3) Supplemental Figures: 19**
**4) Legends for separate supplemental files: 6**

#### 1) Supplemental Methods

##### Cell culture

Purified primary CLL cells were cultured at 37 °C in a humidified atmosphere with 5% $CO_2$ in either RPMI-1640 medium (Sigma-Aldrich) supplemented with 10% fetal bovine serum (FBS, Biosera), 100 U/ml penicillin, and 100 µg/ml streptomycin (Sigma-Aldrich), or in RPMI-1640 supplemented with 20% FBS (Biosera), 100 U/ml penicillin, 100 µg/ml streptomycin (Sigma-Aldrich), 2 mM L-glutamine (Biosera), and 70 nM 2-mercaptoethanol (Sigma-Aldrich).

HG-3, MEC-1, OSU-CLL, and HS5 cell lines were obtained from DSMZ and ATCC and cultured under standard conditions (37 °C, 5% $CO_2$) in the recommended media supplemented with 10% FBS (Biosera), 100 U/ml penicillin, and 100 µg/ml streptomycin (Sigma-Aldrich).

##### CLL samples undergoing ibrutinib therapy

For patients receiving ibrutinib treatment, samples were collected prior to therapy initiation and at defined time points during treatment, as previously described.[1]

##### BCR activation

For BCR activation by bead-bound anti-IgM, Dynabeads M-270 Epoxy were coated according to Dynabeads Antibody Coupling Kit (Thermo Fisher Scientific) with goat F(ab’)2 anti-human IgM (10 µg of antibody/mg beads) at 37°C overnight and then resuspended in the recommended buffer at a final bead concentration of 10 mg of antibody coupled beads/ml.[1] Primary CLL cells ($30×10^6$/ml) were incubated 24 hrs with bead-bound anti-IgM in RPMI-1640 medium (Biosera) supplemented with 20% FBS, 100 U/ml penicillin, 100 µg/ml streptomycin (Sigma-Aldrich), 2 mM L-glutamine (Biosera), and 70 nM 2-mercaptoethanol (Sigma-Aldrich) at 37°C at a 2:1 beads to cell ratio.

##### Stimulation of CLL cells

For microenvironmental stimulation experiments, primary CLL cells were cultured in RPMI-1640 medium (Biosera) supplemented with 20% FBS, 100 U/ml penicillin, 100 µg/ml streptomycin (Sigma-Aldrich), 2 mM L-glutamine (Biosera), and 70 nM 2-mercaptoethanol (Sigma-Aldrich), at a density of $15×10^6$ cells/ml. In the stimulation panel, cells were stimulated with various microenvironmental factors at concentrations detailed in **Table 1**. All factors were reconstituted according to the manufacturers’ instructions. CD40L was pre-incubated with its enhancer for 30 min at room temperature prior to addition. Cells were harvested at specified time points: 10 min and 24 hrs for protein lysate preparation; 24 and 72 hrs for viability assays; and 72 hrs for RNA extraction. Stimulation with a proliferation cocktail (10 ng/ml IFNγ, 10 ng/ml IL4, 25 ng/ml IL21, 10 µg/ml soluble anti-IgM, 1 µg/ml CD40L, 1 µg/ml CpG) was performed using fresh primary CLL cells cultured at a concentration of $2 \times 10^6$ cells/ml.

For experiments utilizing conditioned medium derived from activated T-cells (A-TCM), primary CLL cells were cultured in 10% FBS RPMI-1640 medium (Biosera) at a density of $20 \times 10^6$ cells/ml, supplemented with either 10% or 25% A-TCM. T-cells were isolated from CLL patient samples and activated using anti-CD3/CD28 beads, as previously described by Sharma et al., 2021.[2] Briefly, the autologous T-cells were isolated from CLL patients by negative selection using RosetteSep Human T Cell Enrichment Cocktail (StemCell Technologies; purity >95 % of CD3+ cells) and activated with anti-CD3/CD28 Dynabeads (Thermo Fisher Scientific) for 48 hrs at a 1:1 bead/T cell ratio according to the manufacturer’s instructions. The conditioned medium was then filtered, aliquoted and stored at −20 °C until use. A-TCM was prepared separately from T-cells isolated from two different CLL patients, and the resulting conditioned media were mixed at a 1:1 ratio for use in experiments. Protein lysates were collected at defined time points following treatment: 5 min, 24 hrs, 72 hrs, and 6 days.

**Table 1:** Cytokines and factors and their concentrations used in the stimulation panel.

| Stimulating factor | concentration | Manufacturer | Cat. number |
|---|---|---|---|
| IFNα | 10 ng/ml | Peprotech | 300-02AA |
| IFNβ | 10 ng/ml | Peprotech | 300-02BC |
| IFNγ | 10 ng/ml | Peprotech | 300-02 |
| IL2 | 10 ng/ml | Miltenyi Biotec | 130-097-742 |
| IL4 | 10 ng/ml | Peprotech | 200-04 |
| IL6 | 10 ng/ml | Peprotech | 200-06 |
| IL10 | 10 ng/ml | Peprotech | 200-10 |
| IL21 | 10 ng/ml | Peprotech | 200-21 |
| IL27 | 10 ng/ml | ImmunoTools GmbH | 11340271 |
| Bead-bound anti-IgM (only 24 h and 72 h stimulation) – Dynabeads M-270 Epoxy + Goat F(ab')2 Anti-Human IgM-LE/AF | 2:1 bead-to-cell ratio | Invitrogen (beads)<br>SouthernBiotech (IgM) | 14301 (beads)<br>2022-14 (IgM) |
| Soluble anti-IgM (only 10min stimulation) - Goat F(ab')2 Anti-Human IgM-UNLB | 10 µg/ml | SouthernBiotech | 2022-01 |
| Soluble CD40L | 1 µg/ml | Enzo Biochem, Inc. | ALX-850-064-KI01 |
| CD40L + enhancer | 1 µg/ml+1 µg/ml | Enzo Biochem, Inc. | ALX-850-064-KI01 |
| TNFα | 10 ng/ml | ImmunoTools GmbH | 11343013 |
| VEGF | 10 ng/ml | ImmunoTools GmbH | 11343662 |
| CXCL12 | 250 ng/ml | Peprotech | 300-28A |
| CpG-B DNA (ODN 2006) | 1 µg/ml | Hycult Biotech | HC4039 |
| LPS | 1 µg/ml | Merck | L4391-1MG |

#### Co-culture with $HS5^{CD40L-IL4-IL21}$ cells

Engineered HS5 cells were generated as previously described by Hoferkova et al., 2024.[3] HS5 stromal cells were seeded at a density of $1 \times 10^5$ cells per well in a 24-well tissue culture plate containing DMEM (Dulbecco’s Modified Eagle Medium; Biosera) supplemented with 10% FBS, 100 U/ml penicillin, and 100 µg/ml streptomycin (Sigma-Aldrich). Cells were incubated for 24 hrs. The HS5 cells were genetically engineered to express CD40L, IL-4, and IL-21, key T-cell–derived factors known to strongly promote CLL cell proliferation[3]. To prevent stromal cell overgrowth, HS5 cells were γ-irradiated (20 Gy) prior to co-culture. Before adding CLL cells, 1 ml of enriched RPMI medium was added to each well containing HS5 cells and incubated for approximately 4 hrs. Subsequently, primary CLL cells were seeded at a concentration of $2 \times 10^6$ cells per well onto the irradiated HS5 stromal layer.

#### JAK inhibitors testing

To assess the effect of JAK inhibitors on CLL cell proliferation, experiments were conducted using a co-culture model of primary CLL cells with engineered $HS5^{CD40L-IL4-IL21}$ stromal cells (see co-culture with $HS5^{CD40L-IL4-IL21}$ cells for details). Frozen primary CLL cells were thawed and labeled with CFSE prior to seeding, as described in the CFSE proliferation assay section. Cells were seeded at a density of $2 \times 10^6$ cells per well onto irradiated $HS5^{CD40L-IL4-IL21}$ cells. Immediately after seeding, the following JAK inhibitors were added at a final concentration of 1 μM: AZD1480, solcitinib, FM-381, ruxolitinib (all from Selleckchem), and WP1066, cerdulatinib (both from MedChemExpress). Moreover, ibrutinib (Selleckchem) was included. All inhibitors were dissolved in DMSO to prepare 10 mM stock solutions, which were subsequently diluted 10-fold in enriched RPMI medium to obtain 1 mM working solutions that was further diluted to required concentration in the experiments. The cells were then cultured for 7 days, and proliferation was subsequently detected using flow cytometric CFSE dilution analysis. To evaluate the impact of these inhibitors on STAT protein phosphorylation, fresh primary CLL cells were cultured at a concentration of $10 \times 10^6$ cells in 0.3 ml of enriched RPMI medium supplemented with 10% activated T-cell conditioned medium (A-TCM). Each inhibitor was added at 1 μM, and protein lysates were collected after 24 hrs for immunoblot analysis. Inhibitor effects on STAT phosphorylations were also assessed by immunoblotting in primary CLL cells co-cultured with $HS5^{CD40L-IL4-IL21}$ cells or stimulated with IFNγ alone.

#### Stimulation of CLL proliferation using mix of soluble factors

Fresh primary CLL cells were cultured at a concentration of $2 \times 10^6$ cells in 0.5 ml of RPMI-1640 medium (Biosera) supplemented with 20% FBS, 100 U/ml penicillin, 100 μg/ml streptomycin (Sigma-Aldrich), 2 mM L-glutamine (Biosera), and 70 nM 2-mercaptoethanol (Sigma-Aldrich). Cells were stimulated for 7 days with the following components at the indicated concentrations: IL-4 (10 ng/ml), IL-21 (25 ng/ml), soluble anti-IgM (10 μg/ml), soluble CD40L (1 μg/ml), CpG (1 μg/ml), and IFNγ (10 ng/ml). An additional 0.5 ml of enriched RPMI was added halfway through the incubation period.

#### Assessment of venetoclax resistance induced by IFNγ

To evaluate the effect of IFNγ on venetoclax resistance, fresh primary CLL samples from five patients were cultured at a density of $2 \times 10^6$ cells per well in enriched RPMI medium, either alone or supplemented with IFNγ (10 ng/ml). Cells were simultaneously treated with vehicle control or the JAK inhibitors ruxolitinib or AZD1480. Following a 24-hour pretreatment, venetoclax (MedChemExpress) was added at concentrations ranging from 10 nM to 10 μM, with vehicle-treated wells serving as controls. Cell viability was assessed after an additional 24 hours.

To examine IFNγ-induced changes in apoptotic protein levels, fresh primary CLL cells from three patients were cultured in enriched RPMI medium at $10 \times 10^6$ cells/ml and treated for 24 hours with increasing concentrations of IFNγ (0, 0.5, 5, and 50 ng/ml).

#### Assessment of venetoclax resistance induced by $HS5^{CD40L-IL4-IL21}$ co-culture ±IFNγ or T-cell medium

To evaluate HS5-mediated protection against venetoclax, non-irradiated HS5 stromal cells were seeded at $5 \times 10^4$ cells per well in 0.5 ml DMEM. The following morning, 1 ml of enriched RPMI medium was added and the cells were incubated for at least 4 hours before the addition of $2 \times 10^6$ CFSE-labelled primary CLL cells. Co-cultures were treated with vehicle control, ruxolitinib (1 μM), or AZD1480 (1 μM), either in the absence or presence of IFNγ (10 ng/ml). After 24 hours, venetoclax was added at concentrations ranging from 10 nM to 10 μM, with vehicle-treated wells serving as controls, and CLL-cell viability was assessed after an additional 24 hrs.

To assess the efficacy of combinatorial treatment with AZD1480 or ruxolitinib alongside venetoclax in CLL cells stimulated with 10% activated T-cell conditioned medium (A-TCM), freshly isolated primary CLL cells were cultured at a concentration of $2.5 \times 10^6$ cells in enriched RPMI medium under the following conditions in the presence or absence of 10% activated T-cell conditioned medium (A-TCM), and/or AZD1480 (1 μM)/ruxolitinib (1 μM). JAK inhibitors were added prior to A-TCM treatment, and cells were incubated for 24 hrs. Following pretreatment, CLL cells were treated by vehicle (DMSO control), or venetoclax (10 - 1000 nM) for an additional 24 hrs. Viability of CLL cells (7AAD) was determined by gating on CFSE-labeled CLL cells.

#### CFSE proliferation assay

For carboxyfluorescein succinimidyl ester (CFSE) staining, the desired number of cells was centrifuged at 300 × g for 3 minutes, then resuspended in 400 µl PBS containing 5% FBS. CellTrace™ CFSE (0.5 µl; Thermo Fisher) was added according to the manufacturer’s instructions. Cells were incubated for 5 minutes at room temperature, protected from light. Following incubation, cells were washed twice with PBS/5% FBS and transferred to culture medium under the respective experimental conditions. Cell proliferation was assessed using a Mindray BriCyte E6 flow cytometer, and data were analyzed with FlowJo v10 software. The percentage of proliferating cells was determined by CFSE dilution relative to unstimulated non-dividing cells.

#### Viability measurements

The viability of primary CLL cells was assessed by flow cytometry using a dual-staining method.[4] $DiOC_6$ (3,3’-dihexyloxacarbocyanine iodide; Invitrogen) was used to detect viable cells, and 7-AAD (7-amino-actinomycin D; eBioscience) was used to stain DNA in non-viable cells. The staining solution was freshly prepared before each measurement according to the manufacturers’ instructions. Cells were incubated for 15 minutes at 37 °C in the dark. Samples were analyzed on a BriCyte E6 flow cytometer (Mindray), and data were processed using FlowJo v10 software (FlowJo).

#### Cell sorting

Sorting of $CXCR4^{bright}CD5^{dim}$ and $CXCR4^{dim}CD5^{bright}$ subpopulations was performed as previously described.[5] Briefly, freshly purified CLL cells (purity >99% CD5+CD19+ cells) were labeled with antibodies against cell-surface CXCR4 (PE) and CD5 (FITC) and immediately sorted on the basis of CXCR4 and CD5 intensity using FACSAria III. Cell pellets were prepared for RNA/DNA extraction from each sorted subpopulation (purity >98% of $CXCR4^{dim}CD5^{bright}$ or $CXCR4^{bright}CD5^{dim}$ cells).

#### Detection of surface markers

To assess surface marker expression, fresh primary CLL cells were cultured at a concentration of $10 \times 10^6$ cells in 0.5 ml of RPMI-1640 medium (Biosera) supplemented with 20% FBS, 100 U/ml penicillin, 100 µg/ml streptomycin (Sigma-Aldrich), 2 mM L-glutamine (Biosera), and 70 nM 2-mercaptoethanol (Sigma-Aldrich) for 48 hrs under the following conditions: unstimulated control, IFNγ (10 ng/ml), IFNγ (100 ng/ml), and 25% activated T-cell conditioned medium (A-TCM). After 48 hrs, cells were washed once with PBS containing 5% FBS and incubated in 100 µl of 5% FBS/PBS containing the appropriate antibodies (listed in **Table 2**) for 20 minutes at 4 °C in the dark. Following incubation, cells were washed twice with 5% FBS/PBS and resuspended in 200 µl of FACS buffer (2% FBS/PBS with 10 mM EDTA). Samples were analyzed on a BriCyte E6 flow cytometer (Mindray), and data were processed using FlowJo v10 software.

**Table 2:** List of antibodies for detection of surface markers.

| Marker | Fluorochrome | Manufacturer | Cat. num. | Dilution |
| --- | --- | --- | --- | --- |
| PD-L1 | allophycocyanin (APC) | Sony Biotechnology | 2568050 | 3:100 |
| IgM | fluorescein isothiocyanate (FITC) | Sony Biotechnology | 2172530 | 3:100 |
| CD40 | phycoerythrin-cyanine7 (PE-Cy7) | Sony Biotechnology | 2165060 | 3:100 |
| MHC II | FITC | Sony Biotechnology | 2408530 | 1:100 |
| MHC I | APC | Sony Biotechnology | 2157050 | 3:100 |
| CD19 | PE-Cy7 | Sony Biotechnology | 2111080 | 3:100 |
| CD20 | APC | Sony Biotechnology | 2111590 | 3:100 |
| CD38 | APC-Cy7 | Sony Biotechnology | 2117670 | 3:100 |
| CXCR4 | PE | Sony Biotechnology | 2132530 | 3:100 |
| CD5 | FITC | Sony Biotechnology | 2103030 | 3:100 |

#### Intracellular flow cytometry

Cells were stained with Fixable Aqua viability dye (Thermo Fisher Scientific) for 30 minutes at room temperature, followed by surface staining with anti-CD19–RB780 (BD Biosciences) for 30 minutes at 2–8 °C in PBS containing 5% FBS. After washing, cells were fixed and permeabilized using the Transcription Factor Buffer Set (BD Biosciences; cat. no. 562574) for 40–50 minutes at 2–8 °C, washed with 1× Perm/Wash Buffer, and stored overnight in Perm/Wash Buffer at 4 °C. The following day, cells were stained with anti-total STAT1 (N-terminus)–Alexa Fluor 647 and anti-Ki67–BV421 (both BD Biosciences) in 100 µl of 1× Perm/Wash Buffer for 40–50 minutes at 2–8 °C, protected from light. Cells were washed twice and resuspended in PBS containing 5% FBS. Single-stained controls were used for fluorescence compensation, and mouse IgG1, κ isotype controls conjugated to RB780, Alexa Fluor 647, or BV421 (all BD Biosciences) were included to assess nonspecific staining. Samples were acquired on a CytoFLEX flow cytometer (Beckman Coulter), and analysis was performed on viable CD19-positive singlets.

#### Immunoblotting

Cells were lysed in a buffer containing 1% SDS, 50 mM Tris-HCl (pH 6.8), and 10% glycerol, supplemented with phosphatase and protease inhibitors. Protein concentrations were determined using the DC Protein Assay (Bio-Rad), with absorbance measured on an Infinite M200 PRO Plex spectrophotometer (Tecan). A loading buffer containing 1% (v/v) β-mercaptoethanol and 0.02% (v/v) bromphenol blue was added to lysates at a 1:20 ratio. Samples were denatured at 95 °C for 5 minutes and stored at –70 °C until further analysis. Proteins were separated by SDS-PAGE and transferred to PVDF membranes (0.45 μm pore size; Merck) as previously described.[6] Membranes were incubated with primary antibodies overnight (**Table 3**), followed by incubation with an HRP-conjugated anti-rabbit or anti-mouse secondary antibody (1:2000; Cell Signaling). Signal detection was performed using Clarity Western ECL Substrate (Bio-Rad) and the Alliance Q9 Advanced chemiluminescence system (UVITEC), according to the manufacturers’ instructions. Densitometric analysis was carried out using ImageJ software (NIH, USA). When required, membranes were stripped using restripping buffer (Thermo Fisher) in accordance with the manufacturer’s protocol.

**Table 3**: List of used antibodies for western blot analysis.

| Protein | MW [kDa] | Manufacturer | Cat. number | Origin | Dilution |
| --- | --- | --- | --- | --- | --- |
| S727 STAT1 | 91 | Cell Signaling | 8826 | rabbit | 1:1000 |
| Y701 STAT1 | 84, 91 | Cell Signaling | 9167 | rabbit | 1:1000 |
| STAT1 | 84, 91 | Cell Signaling | 14994 | rabbit | 1:2000 |
| Y690 STAT2 | 97, 113 | Cell Signaling | 88410 | rabbit | 1:1000 |
| STAT2 | 97, 113 | Cell Signaling | 72604 | rabbit | 1:1000 |
| S727 STAT3 | 86 | Cell Signaling | 9134 | rabbit | 1:1000 |
| Y705 STAT3 | 79, 86 | Cell Signaling | 9138 | mouse | 1:1000 |
| STAT3 | 79, 86 | Cell Signaling | 4904 | rabbit | 1:1000 |
| Y694 STAT5 | 90 | Cell Signaling | 4322 | rabbit | 1:1000 |
| STAT5 | 90 | Cell Signaling | 94205 | rabbit | 1:1000 |
| Y641 STAT6 | 110 | Cell Signaling | 9361 | rabbit | 1:1000 |
| STAT6 | 110 | Cell Signaling | 5397 | rabbit | 1:1000 |
| IRF1 | 45-48 | Cell Signaling | 8478 | rabbit | 1:1000 |
| JAK1 | 130 | Cell Signaling | 3344 | rabbit | 1:1000 |
| Y1034/1035 JAK1 | 130 | Cell Signaling | 74129 | rabbit | 1:500 |
| JAK2 | 125 | Cell Signaling | 3230 | rabbit | 1:1000 |
| Y1008 JAK2 | 125 | Cell Signaling | 8082 | rabbit | 1:500 |
| JAK3 | 115 | Cell Signaling | 8827 | rabbit | 1:1000 |
| Y980/981 JAK3 | 115 | Cell Signaling | 5031 | rabbit | 1:500 |
| TYK2 | 134 | Cell Signaling | 14193 | rabbit | 1:1000 |
| Y1054/1055 TYK2 | 134 | Cell Signaling | 68790 | rabbit | 1:500 |
| BCL2 | 26 | Cell Signaling | 4223 | rabbit | 1:1000 |
| BCL-xL | 30 | Cell Signaling | 2764 | rabbit | 1:1000 |
| MCL1 | 40 | Cell Signaling | 4572 | rabbit | 1:1000 |
| BAX | 20 | Cell Signaling | 5023 | rabbit | 1:1000 |
| BIM | 12, 15, 23 | Cell Signaling | 2933 | rabbit | 1:1000 |
| FOXO1 | 78-82 | Cell Signaling | 2880 | rabbit | 1:1000 |
| Cyclin D2 | 31 | Cell Signaling | 3741 | rabbit | 1:1000 |
| MYC | 57-65 | Cell Signaling | 5605 | rabbit | 1:1000 |
| GAPDH | 37 | Cell Signaling | 2118 | rabbit | 1:2000 |
| β-actin | 45 | Cell Signaling | 4970 | rabbit | 1:2000 |
| 2* Ab anti-rabbit | - | Cell Signaling | 7074 | goat | 1:2000 |
| 2* Ab anti-mouse | - | Cell Signaling | 7076 | horse | 1:2000 |

#### RNA isolation and gene expression analyses

Cells were cultured and stimulated under the conditions specified for each experiment and total RNA was extracted using TRIzol reagent (Molecular Research Center) according to the manufacturer’s instructions.[7] *miR-150* expression was quantified using TaqMan MicroRNA Assays (Thermo Fisher Scientific). For mRNA expression analysis, cDNA was synthesized using SuperScript II reverse transcriptase (Thermo Fisher), and gene expression was measured using TaqMan Gene Expression Assays (Thermo Fisher Scientific). Detection of *MKI67* and *BIRC5* was used as marker of proliferation.[8,9] Data were normalized to endogenous controls: *RNU38B*, *RNU48*, or *RNU6B* for miRNA expression, and *GAPDH* and *HPRT1* for mRNA expression. The TaqMan probes used in this study are listed in **Table 4**.

**Table 4:** List of TaqMan probes.

| TaqMan probe | Manufacturer | Assay ID | Cat. num. |
| --- | --- | --- | --- |
| *STAT1* | Thermo Fisher | Hs01013996_m1 | 4331182 |
| *MKI67* | Thermo Fisher | Hs01032443_m1 | 4331182 |
| *BIRC5* | Thermo Fisher | Hs04194392_s1 | 4331182 |
| *IFNG* | Thermo Fisher | Hs00989291_m1 | 4331182 |
| *GAPDH* | Thermo Fisher | - | 4332649 |
| *HPRT1* | Thermo Fisher | - | 4332567 |
| *miR-150* | Thermo Fisher | 000473 | 4427975 |
| *RNU38B* | Thermo Fisher | 001004 | 4427975 |
| *RNU48* | Thermo Fisher | 001006 | 4427975 |
| *RNU6B* | Thermo Fisher | 001093 | 4427975 |

#### mRNA and miRNA expression of CXCR4/CD5 subpopulations

For RNAseq and miRNAseq analysis, freshly isolated CLL cells were sorted based on CXCR4/CD5 expression (purity 99.9%) as previously described.[5,10] Total RNA was extracted using TRI Reagent (Molecular Research Center) according to the manufacturer’s protocol.[7] RNA libraries for mRNA analysis were prepared using the TruSeq Stranded mRNA LT Sample Prep Kit (Illumina) and sequenced with the NextSeq 500/550 High Output v2.5 Kit (Illumina) as previously described.[10] For miRNA analysis, the NEB Next Small RNA Library Prep kit for miRNA profiling (NextSeq, Illumina) was used as previously described.[2] Only miRNAs with a mean base count >200 reads per million were included in the final analysis. Mature and hairpin miRNA mappings were processed separately, with only mature miRNA results considered for downstream analysis. Conserved miRNAs (according to TargetScan database) differentially expressed between subpopulations with Padj < 0.05 and fold change >1.5 were selected for further analysis. Differential mRNA/miRNA expression was analyzed using DESeq2.

#### mRNA profiling of *miR-150*-overexpressing HG-3 cells and IFNγ-stimulated primary CLL cells

Total RNA was extracted using TRIzol reagent (Molecular Research Center) according to the manufacturer’s instructions. Total RNA (300 ng) was used as an input for library preparation using QuantSeq 3′mRNA-Seq FWD with UDI 12 nt Kit (v.2) (Lexogen) in combination with UMI Second Strand Synthesis Module for QuantSeq FWD. Quality control for library quantity and size distribution was done using QuantiFluor dsDNA System (Promega) and High Sensitivity NGS Fragment Analysis Kit (Agilent Technologies). Final library pool was sequenced on NextSeq 500 (Illumina) using High Output Kit v2.5, 75 cycles in single-end mode (average of 17 million reads per sample). Differential mRNA expression was analyzed using edgeR.

#### Cell transfection

Primary CLL cells, HG-3, OSU-CLL, and MEC-1 cell lines were electroporated using the Neon Transfection System (Thermo Fisher Scientific). Cells were transfected with *miR-150* mimic (MISSION miRNA Mimic, 500 or 1000 nM; Sigma-Aldrich) or control mimic RNA (MISSION miRNA Mimic Negative Control, 500 or 1000 nM; Sigma-Aldrich), and with siRNA targeting STAT1 (Silencer Select Pre-Designed siRNA, 500 nM; Thermo Fisher Scientific) or control siRNA (Silencer Select Negative Control No.1, 500 nM; Thermo Fisher Scientific). Electroporation was performed in HG-3, OSU-CLL, and MEC-1 cells using 2 pulses at 1200 V for 20 ms in R buffer. For primary CLL cells, electroporation was carried out using a single pulse at 1800 V for 30 ms in T buffer. In primary CLL cells, siRNA targeting STAT1 was used as a control for transfection efficiency, and only samples achieving at least a 20% reduction in STAT1 protein levels were included in further analyses.

#### CRISPR-Cas9 in MEC1 cells

Cas9 ribonucleoprotein complexes were prepared using Cas9 nuclease and sgRNAs targeting STAT1 (gSTAT1 A or C) or CCND2 (gCCND2), or a non-targeting control sgRNA (CTRL gRNA; all IDT). Cas9 and sgRNA were incubated for 20 minutes at room temperature to allow RNP assembly. Cells were washed with PBS containing 2% FBS and resuspended in a mixture of 10.5 µl of R buffer (Thermo Fisher Scientific), 1.17 µl of RNP complex, and 2.33 µl of electroporation enhancer working solution (10.8 µM; IDT). Two Neon reactions, each containing $0.5×10^6$ cells, were performed per sgRNA condition. Electroporation was performed using the Neon Transfection System and 10 µl kit (Thermo Fisher Scientific) with two pulses at 1200 V for 30 ms. Cells were immediately transferred to prewarmed IMDM and seeded at $2.5×10^5$ cells per well in 1 ml of medium in 24-well plates. Cells receiving CTRL gRNA served as controls. Protein levels were assessed by immunoblotting and proliferation by CFSE dilution. Guide RNAs (gRNAs) targeting STAT1 (Hs.Cas9.STAT1.1.AA, Hs.Cas9.STAT1.1.AC), and CCND2 (Hs.Cas9.CCND2.1.AO), along with a control gRNA (sequence: AAAATAGCAGTAAACTCAAC), were obtained from Integrated DNA Technologies (IDT).

#### CRISPR-Cas9 in primary CLL cells with initial pre-stimulation

Gene editing in primary CLL cells was performed using a protocol adapted from Mateos-Jaimez et al.[11] CLL cells were co-cultured with irradiated $HS5^{CD40L-IL4-IL21}$ for 3 days prior to electroporation. For each reaction, crRNA and tracrRNA (both from IDT) were mixed in a 1:1 molar ratio (0.11 µL of each at 200 µM) and diluted with IDTE buffer pH 7.5 (0.28 µL) to a total volume of 0.5 µL. The mixture was incubated at 95 °C for 5 minutes and cooled to room temperature to anneal. Cas9 nuclease (0.3 µL; 62 µM) was combined with R buffer (0.2 µL) and incubated briefly. The RNP complex was formed by mixing 0.5 µL of the annealed gRNA with 0.5 µL of diluted Cas9 and incubating at room temperature for 20 minutes. The electroporation enhancer (IDT) was prepared at a working concentration of 10.8 µM by diluting 0.22 µL of 100 µM stock with 1.78 µL of R buffer. CLL cells were washed in PBS containing 2% FBS and resuspended in the final electroporation mixture, which consisted of 10.5 µL R buffer, 1.17 µL of the RNP complex, and 2.33 µL of diluted enhancer per reaction. Electroporation was performed using the Neon Electroporation System (Thermo Fisher) using 10 µL kit under the following conditions: 1600 V, 10 ms, 3 pulses. A total of 0.5 million cells were used per reaction. The effect on proliferation was measured 8 days post-electroporation. Samples showing at least a 20% reduction in target protein expression were included in further analysis. Guide RNAs (gRNAs) targeting STAT1 (Hs.Cas9.STAT1.1.AA, Hs.Cas9.STAT1.1.AB, and Hs.Cas9.STAT1.1.AC), CCND2 (Hs.Cas9.CCND2.1.AO), and MYC (Hs.Cas9.MYC.1.AP), along with a control gRNA (sequence: AAAATAGCAGTAAACTCAAC), were obtained from IDT.

#### CRISPR-Cas9 in primary CLL cells without initial pre-stimulation

Primary CLL cells were labeled with CFSE as described above and electroporated without prior stimulation. Cas9 ribonucleoprotein complexes were assembled by incubating 75 pmol of Cas9 nuclease and 150 pmol of gRNA (both IDT) with 150 µg of poly-L-glutamic acid sodium salt (Merck) for 20 minutes. Guide RNAs targeted STAT1 (gSTAT1 A or C) or CCND2 (gCCND2), with a non-targeting gRNA serving as control. Cells were washed with PBS, and $12×10^6$ cells per reaction were resuspended in the transfection mixture in Opti-MEM (Gibco, Thermo Fisher Scientific) to a final volume of 100 µl. Electroporation was performed in 2-mm cuvettes using the NEPA21 electroporator (Nepa Gene), with four poring pulses (300 V, 1 ms duration, 50 ms intervals, 10% decay rate, positive polarity), followed by five transfer pulses (20 V, 50 ms duration, 50 ms intervals, 40% decay rate, ± polarity). Cells were immediately transferred to prewarmed enriched RPMI medium. Two days post-electroporation, cells were seeded at $3 × 10^6$ cells per well in 0.5 ml of medium and stimulated for 7 days with IFNγ (10 ng/ml), IL21 (25 ng/ml), CD40L (1 µg/ml), IL4 (10 ng/ml), soluble anti-IgM (10 µg/ml), and CpG (1 µg/ml). Protein levels were assessed by immunoblotting and proliferation by CFSE dilution 9 days post-electroporation. Guide RNAs (gRNAs) targeting STAT1 (Hs.Cas9.STAT1.1.AA, Hs.Cas9.STAT1.1.AC), and CCND2 (Hs.Cas9.CCND2.1.AO), along with a control gRNA (sequence: AAAATAGCAGTAAACTCAAC), were obtained from IDT.

#### Cell cycle analysis

For cell cycle analysis, cells were fixed in ice-cold 70% ethanol, washed twice with PBS, and stained with Vindelov’s reagent (10 mM Tris, pH 8.0; 10 mM NaCl; 50 ng/ml propidium iodide; 40 ng/ml RNase A) for 30 minutes at 37 °C. Data were analyzed in FlowJo v10.

#### Preparation of *miR-150*-overexpressing cell lines through viral transduction

The pLKO.1-puro plasmid (Addgene #8453) was used as the backbone for constructing the *miR-150* overexpression vector and the STAT1 shRNA vector. Oligonucleotides containing the sequences for *pre-miR-150* or STAT1 shRNA, along with EcoRI and AgeI restriction sites (NEB), were synthesized by Sigma-Aldrich.

for *pre-miR-150*:

```
5´ CCGGTCTCCCAACCCTTGTACCAGTGCTGGGCTCAGACCCTGGTACAGGCCTGGGGGACAGTTTTTG     3´
3´     AGAGGGTTGGGAACATGGTCACGACCCGAGTCTGGGACCATGTCCGGACCCCCTGTCAAAAACTTAA 5´
```

*STAT1* shRNA:

```
5´ CCGGCCCAAAGTATCAGGACGAGAACTCGAGTTCTCGTCCTGATACTTTGGGTTTTTG 3´
3´     GGGTTTCATAGTCCTGCTCTTGAGCTCAAGAGCAGGACTATGAAACCCAAAAACTTAA 5´
```

Lentiviral particles were produced in HEK-293FT cells (ATCC) by transfection with plasmids using PEI (Polysciences), and viral supernatants were subsequently added to the target cell lines. Cells transduced were selected with puromycin (10 µg/ml; Sigma-Aldrich) for 10 days.

#### Enzyme-Linked Immunosorbent Assay (ELISA)

The concentrations of IFNγ and IL-21 cytokines were measured using the ELISA MAX™ Deluxe Set (BioLegend), following the manufacturer’s instructions.

#### Phospho-kinase assay

The Proteome Profiler Human Phospho-Kinase Array Kit (R&D Systems) was used to simultaneously assess the relative phosphorylation levels of selected proteins, according to the manufacturer's instructions. Primary CLL cells were cultured in RPMI-1640 medium (Biosera) supplemented with 20% FBS, 100 U/ml penicillin, 100 µg/ml streptomycin (Sigma-Aldrich), 2 mM L-glutamine (Biosera), and 70 nM 2-mercaptoethanol (Sigma-Aldrich) at a density of $15 \times 10^6$ cells/ml under three conditions: untreated control, IFNγ (10 ng/ml), IL21 (10 ng/ml), and 25% activated T-cell conditioned medium (A-TCM), each for 4 hours.

#### Immunohistochemistry of FFPE samples

Formalin-fixed, paraffin-embedded (FFPE) tissue sections (1 µm) were processed and stained using the VENTANA BenchMark Ultra system. Immunostaining was performed with the Universal DAB Detection Kit (Ventana) in combination with the UltraView Amplification Kit (Ventana). Counterstaining was carried out using Hematoxylin II followed by Bluing Reagent (both Ventana). The following primary antibodies were used: anti-IFNγ (15365-1-AP, 1:200; Proteintech), anti-S727-STAT1 (D3B7 clone, 1:300; Cell Signaling), anti-Y701-STAT1 (58D6 clone, 1:200; Cell Signaling), anti-CD4 (SP35 clone, 1:200; Roche), anti-CD8 (C8/144B clone, 1:100; Dako), anti-CD19 (LE-CD19, RTU, Dako), and anti-CD56 (123C3.D5, 1:100, BioSB). Images were taken using a ZEISS Axio Imager.Z2 microscope with a 20× objective. Brain sections were included as negative tissue controls for IFNγ and pSTAT1 staining.

#### Chromatin immunoprecipitation sequencing (ChIP-seq)

STAT1 ChIP-seq was performed on primary CLL cells (sample CLL 65) stimulated with 10 ng/ml IFNγ for 1 hour. $100 \times 10^6$ cells per condition were crosslinked in ice-cold PBS containing 1% formaldehyde (Pierce) for 10 min at room temperature with rotation. Crosslinking was quenched with glycine (0.1 M final) for 5 min at room temperature, after which cells were washed twice in ice-cold PBS, snap-frozen in liquid nitrogen, and stored at –80 °C. Thawed pellets were lysed in Breaking Buffer supplemented with fresh protease and phosphatase inhibitors (300 µl per $50 \times 10^6$ cells) and diluted 1:1 with Triton dilution buffer to lower the SDS concentration prior to sonication. Chromatin was sheared on ice using a UP100H sonicator (Hielscher) fitted with an MS1 sonotrode (20 cycles of 10 s pulses at 80% amplitude), and debris was pelleted by centrifugation (13,000 g, 20 min, 4 °C). Lysates were pre-cleared with ChIP-grade Protein A/G magnetic beads (Pierce) for 1 h at 4 °C, adjusted to 2 ml with Triton buffer, and split into parallel immunoprecipitation reactions; 10% of each lysate was retained as input. Reactions were incubated overnight at 4 °C with 3 µg of anti-STAT1 antibody (STAT1 D1K9Y Rabbit Monoclonal Antibody 14994, Cell Signaling) or a matched isotype IgG control (Millipore 12-370). Immune complexes were captured with equilibrated Protein A/G magnetic beads (50 µl per sample) for 1 h at 4 °C and washed sequentially with low-salt, high-salt, and LiCl wash buffers, followed by two washes in TE buffer (50 mM Tris-HCl, pH 8.0; 1 mM EDTA). Bound chromatin was eluted in Elution Buffer for 30 min at 65 °C with shaking (400 rpm). Eluates, together with input and flow-through fractions, were treated with RNase A (37 °C) and Proteinase K, and crosslinks were reversed overnight at 65 °C. DNA was purified using the Zymo ChIP DNA Clean & Concentrator Kit and eluted in 30 µl of elution buffer.

Libraries were prepared using the xGen EZ DNA Library Prep Kit (Integrated DNA technologies) according to the manufacturer's instructions. Input samples were diluted to 10 ng/µL; IP sample concentrations ranged from 0.5 to 1.6 ng/µL, and 20 µL of each sample was used as starting material. Dup-seq oligos carrying molecular barcodes were ligated during library construction. Libraries were indexed using xGen Unique Dual Index (UDI) primers and amplified with 14 cycles of PCR. Sequencing was performed on an Element Biosciences AVITI instrument in paired-end mode (2 × 150 bp), with a target of 30 million reads per sample.

Quality check of raw paired-end fastq reads was carried out by FastQC v0.11.9[12] and their origin was categorized using BioBloomTools v2.3.5.[13] The Illumina adapters removing and quality trimming of raw fastq reads were performed using Cutadapt v4.3[14] with settings: --quality-base=33 -q 0,20 -m 25 -M 250; and adapters: AGATCGGAAGAG, TAGATCGGAAGA. Trimmed reads were mapped to the Ensembl's Homo sapiens genome (GRCh38) using bowtie2 v2.5.2[15] with parameters: --no-mixed --no-discordant --phred33 -I 10 -X 1000 --local --sensitive --dovetail. Quality control after alignment concerning the number and percentage of uniquely- and multi-mapped reads, mapped regions, read coverage distribution, strand specificity, and PCR duplication was performed using several tools, namely RSeQC v4.0.0,[16] Picard toolkit v2.27.1,[17] Qualimap v2.2.2d.[18] PCR duplicates and in-general unfit reads were filtered in two steps using samtools v1.19.2.[19] The first step used parameters: -q 20 -F 1796, and the second removed reads mapped to the well-known regions with low mappability or high signal.[20] Coverage tracks, fingerprint plots, and correlation heatmaps were generated with the help of the Deeptools package v3.5.5.[21] Phantompeakqualtools v1.2.2[22] was used to check strand cross-correlation before the peak calling. Peak calling was performed by [MACS2 v2.2.7.1[23] with parameters: -f BAMPE --keep-dup all -g hs --fix-bimodal -q 0.1 | SEACR v1.3[24] in two runs with parameters: norm relaxed; and norm stringent] for later manual subsetting followed by annotation using HOMER's annotatePeaks.pl v5.1[25] with the same genome and Ensembl annotation (release 111) and parameter: -size "given". Quality control after peak calling was carried out mainly using Bioconductor's ChIPQC package v1.30.0[26] and includes FRiP, average peak profile, distribution of reads in peaks, PCA, etc. All compatible results and statistics were processed by MultiQC v1.23.[27]

#### STAT1 motif analysis

STAT1 ChIP-seq peaks (STAT1 vs. IgG; primary CLL cells stimulated with IFNγ for 1 hour) were filtered to high-confidence peaks (score >13, n=1742), and a 200-bp window centered on each peak summit (±100 bp) was extracted with BEDTools.[28] Enrichment of the STAT1 γ-activated sequence (GAS) motif (JASPAR2024[29] matrix MA0137.3) was assessed with FIMO (MEME Suite v5.5.5),[30] scanning both strands at a match threshold of $P<10^{-4}$ using a zero-order background estimated from the scanned sequences. A set of GC content–matched control regions of identical size (n=1655) was generated with BEDTools[28] and scanned with FIMO under the same settings (background estimated from the control sequences); the proportion of regions containing ≥1 GAS motif was compared between peaks and controls by a Fisher exact test. De novo motif discovery was performed with STREME[31] (MEME Suite v5.5.5) using the GC-matched regions as the negative set, and discovered motifs were annotated against the JASPAR2024[29] and HOCOMOCO v12[32] databases with TOMTOM.[33] The same GAS-enrichment and de novo motif pipeline was applied to IFNγ-matched IgG-versus-input control peaks as an antibody-specificity control.

#### ChIP-seq data analysis

ENCODE SCREEN cCREs (encodeCcreCombined) and GeneHancer double-elite elements/interactions were retrieved from UCSC (hg38, REST API) and intersected with peaks. Summit sequences were scored with JASPAR MA0137.3, expressed as percentiles against 1894 STAT1 peak summits (peaks called at $q<0.1$).

#### Computational analyses

Downstream analysis of our CXCR4/CD5 subpopulation data, Pozzo et al. CXCR4/CD5 subpopulation data (dataset GSE249956),[34] lymph node versus peripheral blood samples (dataset GSE161711 from Sun et al.[35]), T-cell co-culture datasets (dataset GSE50572 from Pascutti et al.[36] and dataset GSE48268 from Os et al.[37]), and venetoclax treatment datasets (dataset GSE192685 from Ghia et al.[38] and dataset EGAS00001006596 from Al-Sawaf et al.[39]) was performed using Ingenuity Pathway Analysis (IPA)[40], decoupleR[41], Gene Set Enrichment Analysis (GSEA)[42], or NicheNet tool.[43]

#### NicheNet analysis

Package nichenetr (v1.1.1) was used for analysis of cell interaction in scRNAseq data from Sun et al.,2023[35] using tool NicheNet[43] according to user guide kindly provided by authors. The whole Seurat object was used as input for NicheNet analysis including gene expression and cell type annotation. B-cells were used as receiver cells and CD4+ T-cells, CD8+ T-cells, monocytes, and NK cells were used as sender cells. Ligands are ranked based on the area under the precision-recall curve (AUPR) between a ligand’s target predictions and the observed transcriptional response. The stronger the blue color, the stronger the effect of ligand on gene expression differences between LN and PB cells. We used package Seurat (v4.3.0)[44] that allowed us to process and visualize scRNAseq data from Sun et al., 2023.

#### decoupleR analysis

Raw counts were pre-filtered to remove immunoglobulin, mitochondrial, and ribosomal-protein gene families (transcripts reflecting library quality rather than biology). Lowly expressed genes were then removed with edgeR::filterByExpr,[45] using each dataset's design grouping to set the minimum count threshold. For the Sun cohort, already supplied as log2-CPM, the same gene-family mask was applied and genes were required to exceed log2-CPM > 0 in at least 16 samples instead of a count-based filter. Differential expression was computed with DESeq2 (version 1.52.0)[46] using paired designs (~ pair + group) for CLL14 (venetoclax-obinutuzumab arm, progression vs. baseline), CXCR4/CD5 subpopulations (proliferative vs. resting fraction), Ghia (progression vs. baseline), and Pozzo (proliferative vs. resting fraction). For Sun, already log2-normalised, limma-trend (version 3.68.5)[47] on log2-CPM values with patient blocking was used (lymph node vs peripheral blood). Significance required adjusted $p < 0.05$ and |log2 fold change| > log2(1.5) in every dataset. For functional inference, the DE statistic (DESeq2 Wald statistic, or limma moderated t for Sun) was used as the per-contrast input vector. Transcription factor/regulon activity was inferred with decoupleR (version 2.17.0)[41] as the consensus of univariate linear model (ULM) and msVIPER scores[48] - msVIPER run with shadow correction disabled (pleiotropy = FALSE) - against both CollecTRI and BcellViper regulon networks. Pathway activity was inferred with decoupleR using a multivariate linear model (MLM) and the PROGENy network (top 500 responsive genes per pathway).[49]

#### Gene Set Enrichment Analysis (GSEA)

GSEA was performed using GSEA software (version 4.4.0) with the Hallmark (H), Legacy transcription factor targets (TFT:TFT_LEGACY) or Legacy microRNA targets (MIR:MIR_LEGACY) gene sets. Only genes with a baseMean > 10 were included in the analysis.

GSEA of the Hallmark INTERFERON GAMMA RESPONSE set from the Molecular Signatures Database (MSigDb)[50] was performed with fast GSEA (fgsea, version 1.38.0).[51] Each dataset's full DE-statistic vector was pre-ranked and treated as the background, i.e. all genes present in the corresponding DE table without an a-priori significance filter. Reproducibility was ensured with 10,000 permutations and a fixed random seed.

#### Statistical analysis

Differences for paired samples were compared using a paired t-test or Wilcoxon matched-pairs test, and differences between non-matched groups were compared using an unpaired t-test or Mann-Whitney U test. For multiple comparisons, differences among groups were assessed using analysis of variance (ANOVA) followed by Scheffé’s post hoc test. Changes in the cell cycle distribution were assessed by chi-squared test. Survival curves were estimated using the Kaplan-Meier method, and differences in survival were compared using the log-rank test. Statistical analyses for survival were performed using GraphPad Prism 8 (GraphPad Software).

### 2) Supplemental Tables

**Supplemental Table 1. Characteristics of CLL samples utilized in the study.** M, male; F, female; pos, positive; neg, negative; M, mutated; U, unmutated; wt, wild type; ND, non-determined.

| ID | Figures | gender | IGHV status | IGHV homology (%) | TP53 mutation (%) | del(17) (p13) (%) | del(11) (q23) (%) | trisomy 12 (%) | del(13) (q14) (%) |
|---|---|---|---|---|---|---|---|---|---|
| CLL 1 | 1E, S1E | M | M | 94.44 | wt | neg | neg | neg | 95 |
| CLL 2 | 1E, S1E | M | U | 100.00 | wt | neg | 93 | neg | neg |
| CLL 3 | 1E, S1E | M | U | 100.00 | 1.27 | neg | neg | neg | 8 |
| CLL 4 | 1E, S1E | F | M | 95.83 | wt | neg | neg | neg | 95 |
| CLL 5 | 1E, S1E | F | M | 97.89 | ND | neg | 95 | neg | 95 |
| CLL 6 | 1E, S1E | M | U | 99.65 | ND | neg | 74 | neg | neg |
| CLL 7 | S1F | M | U | 100.00 | wt | neg | neg | neg | neg |
| CLL 8 | S1F | F | M | 91.67 | wt | neg | neg | neg | 95 |
| CLL 9 | S1F | M | M | 96.42 | wt | neg | neg | neg | neg |
| CLL 10 | S1F | F | M | 95.14 | wt | neg | neg | neg | 99 |
| CLL 11 | S1F | M | M | 97.19 | wt | neg | 17 | neg | 85 |
| CLL 12 | S1F | M | M | 93.40 | wt | neg | neg | neg | 8 |
| CLL 13 | S1F | M | M+M | 92.01 / 94.1 | wt | neg | neg | neg | 52 |
| CLL 14 | 2D, 2E, S2, S3, S18A | M | M | 93.33 | wt | neg | neg | neg | 51 |
| CLL 15 | 2D, 2E, S2, S3 | M | U | 100.00 | 36.52 | neg | neg | neg | 55 |
| CLL 16 | 2D, 2E, S2, S3, S18A | M | U | 100.00 | 0.78 | neg | neg | neg | neg |
| CLL 17 | 2D, 2E, 5E, 5F, S2, S3, S4C, S10F | M | M | 97.57 | wt | neg | neg | neg | 18 |
| CLL 18 | 2D, 2E, S2, S3 | M | U | 100.00 | wt | neg | neg | 87 | neg |
| CLL 19 | 2D, 2E, 4H, 5E, 5F, 7C, S2-3, S4C, S5H, S10F, S12C, S19C | F | M | 94.79 | wt | neg | neg | neg | 99 |
| CLL 20 | 2D, 2E, S2, S3 | F | U | 100.00 | wt | neg | 87 | neg | 17 |
| CLL 21 | 2D, 2E, S2, S3 | F | U | 98.96 | wt | neg | 5 | neg | 94 |
| CLL 22 | 3B, 3D, 5D, 6E, S4A, S4B, S4C, S17B | F | U+U | 100 / 100 | 0.29 | neg | neg | 77 | neg |
| CLL 23 | 3B, 3D, 5D, S4A, S4B, S4C | F | M | 97.89 | wt | neg | neg | neg | 99 |
| CLL 24 | 3B, 3D, 5D, 5E, 5F, S4A, S4B, S10F | F | U | 98.61 | wt | neg | 97 | neg | neg |
| CLL 25 | 3B, 3D, 5D, S4A, S4B | M | M | 96.53 | wt | neg | neg | neg | 79 |
| CLL 26 | 3C, S11D-E | M | U | 98.61 | wt | neg | 93 | neg | 95 |
| CLL 27 | S4C | F | M | 97.92 | wt | neg | neg | neg | 69 |
| CLL 28 | S4C | F | U | 100.00 | 0.3 | neg | neg | neg | neg |
| CLL 29 | S4C | F | M | 97.22 | mut | neg | neg | neg | 99 |
| CLL 30 | S4C | M | M | 97.22 | wt | neg | neg | neg | 82 |
| CLL 31 | S4C | M | U+M | 100 / 95.62 | 6.2 | neg | neg | 3 | 66 |
| CLL 32 | S4C | M | U | 100.00 | wt | neg | 64 | neg | neg |
| CLL 33 | S4C | M | M | 94.39 | wt | neg | neg | neg | neg |
| CLL 34 | S4C | F | M | 94.04 | ND | neg | neg | neg | 49 |
| CLL 35 | S4C | M | U | 100.00 | wt | neg | neg | neg | neg |
| CLL 36 | S4C | F | M | 94.10 | ND | neg | neg | neg | neg |
| CLL 38 | 4H, S5H | F | M+M | 96.88 / 89.93 | wt | neg | neg | neg | neg |
| CLL 39 | 4H, S5H | F | M | 93.75 | wt | neg | 65 | neg | 63 |
| CLL 40 | 4H, 6E, S5H, S17B | M | U | 100.00 | wt | neg | neg | neg | 10 |
| CLL 41 | 5C | M | M | 94.39 | wt | neg | neg | neg | 8 |
| CLL 42 | S10D, S11A | M | U | 100.00 | 8.8 | neg | neg | neg | neg |
| CLL 43 | 5E, 5F, 6E, 6F, S10F, S17B | M | M | 90.14 | mut | neg | neg | neg | 91 |
| CLL 44 | 5E, 5F, S10F, S12C | F | M | 96.18 | wt | neg | neg | neg | 96 |
| CLL 45 | 5E, 5F, 6A, 6E, S10F, S11B, S17A, S17B | M | M | 89.58 | wt | neg | neg | 9 | 21 |
| CLL 46 | 5E, 5F, 6E, 6F, S10F, S12C, S17A-B, S19G | F | M | 96.14 | wt | neg | neg | 73 | neg |
| CLL 47 | 5E, 5F, S10F | F | M | 94.74 | wt | neg | neg | neg | 93 |
| CLL 48 | 5E, 5F, 7F, S10F | F | M | 89.58 | ND | ND | ND | ND | ND |
| CLL 49 | 5E, 5F, 6E, S10F, S17A, S17B | M | U | 100.00 | mut | neg | 96 | neg | 54 |
| CLL 50 | 5H, S10G-H | M | M+M | 97.92 / 93.47 | wt | neg | neg | neg | 28 |

| ID | Figures | gender | IGHV status | IGHV homology (%) | TP53 mutation (%) | del(17) (p13) (%) | del(11) (q23) (%) | trisomy 12 (%) | del(13) (q14) (%) |
|---|---|---|---|---|---|---|---|---|---|
| CLL 51 | 5H, 6C, S10G-H, S11C | F | U | 100.00 | wt | neg | neg | neg | 41 |
| CLL 52 | 5H, S10G-H | F | M | 95.49 | 0.2 | neg | neg | neg | 97 |
| CLL 53 | 5H, 6E, S10G-H, S17B | M | U | 99.30 | wt | neg | neg | neg | neg |
| CLL 54 | 5H, S10G-H | M | M | 96.13 | wt | neg | neg | neg | 84 |
| CLL 55 | S10A, S10B | F | U | 100 | wt | ND | ND | ND | ND |
| CLL 56 | S10A, S10B | F | M | 93.33 | wt | neg | neg | 70 | 5 |
| CLL 57 | 6A, 6C, S11B, S11C | F | M | 92.36 | wt | neg | neg | neg | 42 |
| CLL 58 | 6A, S11B | F | M | 94.44 | ND | neg | neg | 10 | 23 |
| CLL 59 | 6A, S11B | M | U | 100.00 | wt | neg | 79 | neg | 72 |
| CLL 60 | 6C, 7F, S11C | F | U | 100.00 | wt | neg | 27 | neg | 74 |
| CLL 61 | 6C, S11C | F | M | 93.06 | wt | neg | neg | 75 | neg |
| CLL 62 | 6C, S11C | M | U | 100.00 | wt | neg | neg | 65 | neg |
| CLL 63 | 6C, S11C | F | M | 94.79 | wt | neg | neg | neg | 87 |
| CLL 64 | 6C, S11C | M | M | 94.10 | 22.33 | 55 | 8 | neg | 64 |
| CLL 65 | 6D, 7D, 7E, 7G, S12, S13, S14, S15, S16, S19H | M | U+U+M | 94.9 / 100 / 100 | 2.1 | neg | neg | 66 | 19 |
| CLL 66 | 6E, S17B | F | M | 95.83 | wt | neg | neg | neg | neg |
| CLL 67 | 6E, S17B | F | U | 100.00 | wt | neg | neg | neg | neg |
| CLL 68 | 6E, S17A, S17B | M | U | 100.00 | wt | neg | 89 | neg | 70 |
| CLL 69 | 6E, S17B | M | U | 100.00 | wt | neg | 9 | 69 | neg |
| CLL 70 | 6E, S17B | F | M | 95.49 | wt | neg | neg | neg | 72 |
| CLL 71 | 7E, 7G, S17A, S19H | M | U | 100.00 | wt | neg | 67 | neg | neg |
| CLL 72 | S17A | M | M | 91.67 | wt | neg | neg | neg | neg |
| CLL 73 | S17A | M | U | 100.00 | mut | neg | neg | neg | 10 |
| CLL 74 | 6F | M | U | 100.00 | ND | neg | 74 | neg | neg |
| CLL 75 | 6F | M | M | 88.89 | mut | neg | neg | neg | 98 |
| CLL 76 | 6G, S19F | F | U+M | 100 / 96.88 | wt | neg | neg | neg | 50 |
| CLL 77 | 7F, S18B | M | M | 94.74 | wt | neg | neg | neg | 99 |
| CLL 78 | 7C, S19C | F | M | 87.50 | 2.85 | neg | neg | neg | 96 |
| CLL 79 | 7C, S19C | F | U | 100.00 | wt | neg | 15 | neg | 98 |
| CLL 80 | 7F | M | U | 100.00 | mut | 98 | neg | neg | neg |
| CLL 81 | 7E, 7G, S19H | M | M | 94.79 | ND | neg | neg | neg | neg |
| CLL 82 | 7E, 7G, S19H | M | M | 96.14 | wt | neg | neg | neg | 97 |
| CLL 83 | 7E, 7G, S19H | M | U+U | 100 / 100 | ND | neg | 52 | 80 | neg |
| CLL 84 | S19G | M | U | 100.00 | wt | neg | neg | neg | neg |
| CLL 85 | S19G | M | U | 100.00 | mut | neg | neg | neg | 99 |
| CLL 86 | 6H | M | U | 100.00 | wt | neg | 92 | neg | 96 |
| CLL 87 | 6H | F | M | 89.47 | mut | pos | neg | neg | pos |
| CLL 88 | 6H | F | U | 100.00 | wt | neg | neg | 85 | neg |
| CLL 89 | 6H | F | U | 99.66 | wt | neg | 18 | neg | neg |
| CLL 90 | 6H | M | U | 100.00 | mut | 18 | neg | neg | neg |
| CLL 91 | 6H | F | U | 98.24 | mut | neg | neg | neg | neg |
| CLL 92 | 6H | F | M | 95.14 | mut | 100 | neg | neg | 100 |
| CLL 93 | 6H | F | U | 100.00 | wt | neg | neg | neg | 93 |
| CLL 94 | 6H | M | U | 100.00 | wt | neg | neg | neg | neg |
| CLL 95 | 6H | M | U | 100.00 | wt | neg | 95 | neg | neg |
| CLL 96 | 6H | M | U | 100.00 | mut | 85 | 15 | neg | neg |
| CLL 97 | 6H | M | U | 100.00 | mut | neg | neg | neg | 88 |
| CLL 98 | 6H | M | U | 100.00 | mut | 62 | neg | neg | 64 |
| CLL 99 | 6H | M | U | 100.00 | mut | neg | 74 | neg | 15 |
| CLL 100 | 6H | M | U | 100.00 | wt | neg | neg | neg | 85 |
| CLL 101 | 6H | M | U | 100.00 | wt | neg | 86 | neg | 11 |
| CLL 102 | 6H | M | U | 98.60 | wt | neg | neg | neg | 88 |
| CLL 103 | 6H | M | U | 100.00 | mut | 12 | 85 | neg | 15 |
| CLL 104 | 6H | F | U | ND | wt | neg | neg | neg | neg |
| CLL 105 | 6H | F | M | 91.60 | wt | neg | neg | neg | 8 |
| CLL 106 | 6H | M | U | 100.00 | mut | 85 | 95 | neg | 14 |
| CLL LN 1 | 5B, S7, S8, S9 | M | ND | ND | ND | ND | ND | ND | ND |
| CLL LN 2 | 5B, S7, S8, S9 | M | U | 100.00 | ND | neg | neg | neg | neg |
| CLL LN 3 | 5B, S7, S8, S9 | F | M | 93.81 | ND | ND | ND | ND | ND |
| CLL LN 4 | 5B, S7, S8, S9 | F | U | 100.00 | ND | neg | neg | neg | neg |
| CLL LN 5 | 5B, S7, S8, S9 | M | ND | ND | ND | ND | ND | ND | ND |
| CLL LN 6 | 5B, S7, S8, S9 | M | M | 97.57 | 0.19 | neg | neg | neg | 89 |
| CLL LN 7 | 5B, S7, S8, S9 | M | ND | ND | ND | ND | ND | ND | ND |
| CLL LN 8 | 5B, S7, S8, S9 | F | ND | ND | ND | ND | ND | ND | ND |
| CLL LN 9 | 5B, S7, S8, S9 | M | U | 98.26 | 0.14 | neg | 95 | neg | 7 |

### 3) Supplemental Figures

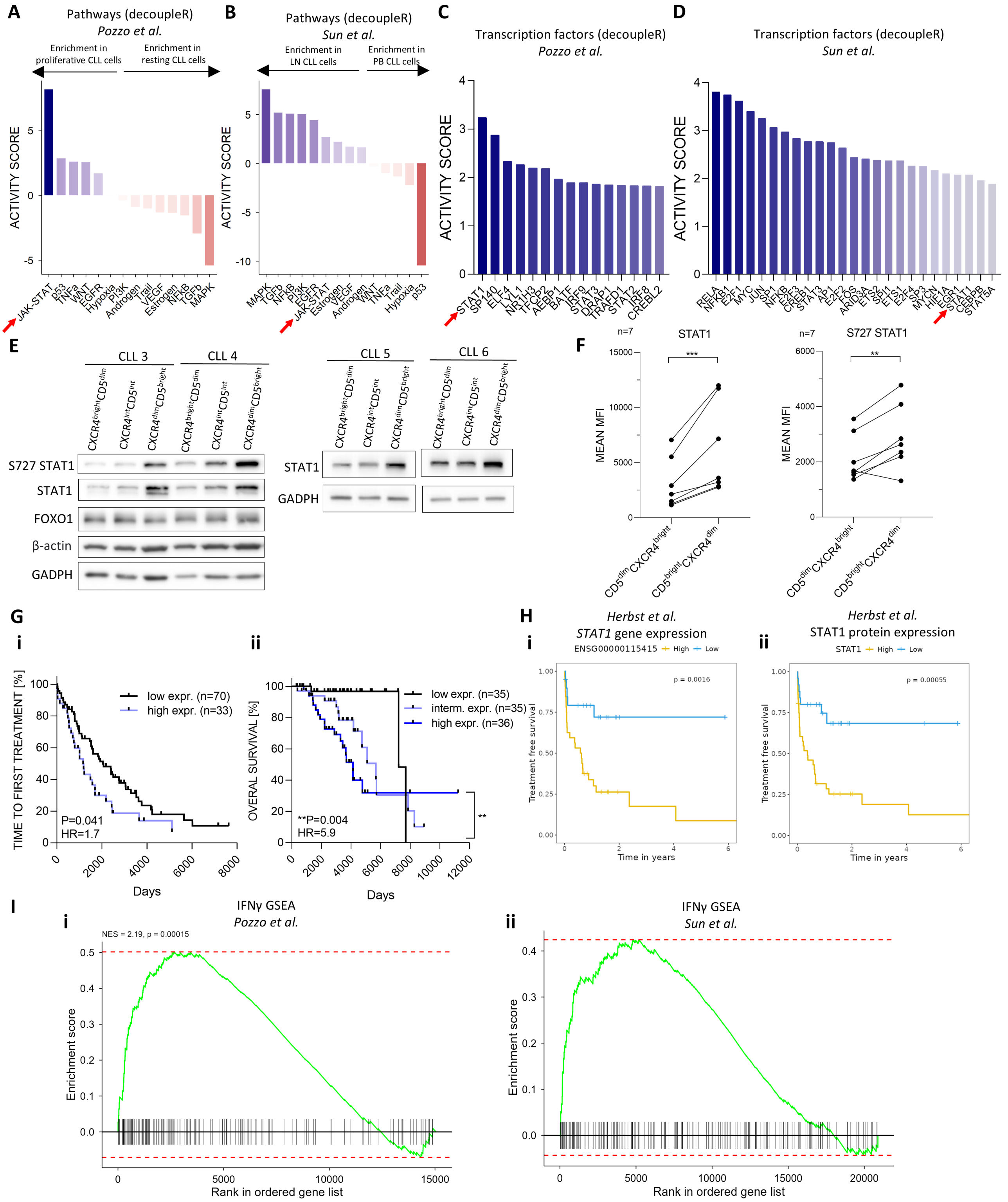


**Supplemental Figure 1. Analysis of differentially expressed genes between proliferative and resting CLL cells.**

**(A-B)** The pathway activity (decoupleR) in the Pozzo et al. (8 pairs, GSE249956)[34] [A] and Sun et al. (29 pairs, GSE161711)[35] [B] datasets comparing CXCR4/CD5 intraclonal subpopulations and peripheral blood vs. lymph node CLL cells, respectively. decoupleR infers pathway activity from gene expression changes using prior knowledge of pathway-responsive target genes. **(C-D)** The transcription factor activity (decoupleR) in CXCR4/CD5 intraclonal subpopulations (8 pairs) in the Pozzo et al. dataset (GSE249956)[34] [C] and in the Sun et al. dataset (GSE161711)[35] comparing peripheral blood and lymph node CLL cells (n=29 pairs) [D]. **(E)** The expression of phosphorylated and total STAT1 in sorted CXCR4/CD5 CLL subpopulations (immunoblot, n=4). **(F)** The expression of phosphorylated and total STAT1 in sorted CXCR4/CD5 CLL subpopulations (intracellular flow cytometry, n=7). **(G)** The correlation of STAT1 expression with time-to-first treatment (**i**, n=103; patients stratified using the Cutoff Finder tool) and overall survival (**ii**, n=106) in our CLL patient cohort (patients stratified according to terciles). **(H)** The correlation between STAT1 expression and treatment-free survival at both mRNA (n=59) and protein levels (n=61) in the CLL patient cohort from Herbst et al.[52]. **(I)** GSEA analysis of IFNγ signaling in the Pozzo et al. (GSE249956)[34] (**i**) and Sun et al. (GSE161711)[35] (**ii**) datasets comparing CXCR4/CD5 intraclonal subpopulations and peripheral blood vs. lymph node CLL cells, respectively. *$p<0.05$, **$p<0.01$, ***$p<0.001$. Characteristics of the primary CLL samples are provided in **supplemental Table 1**.

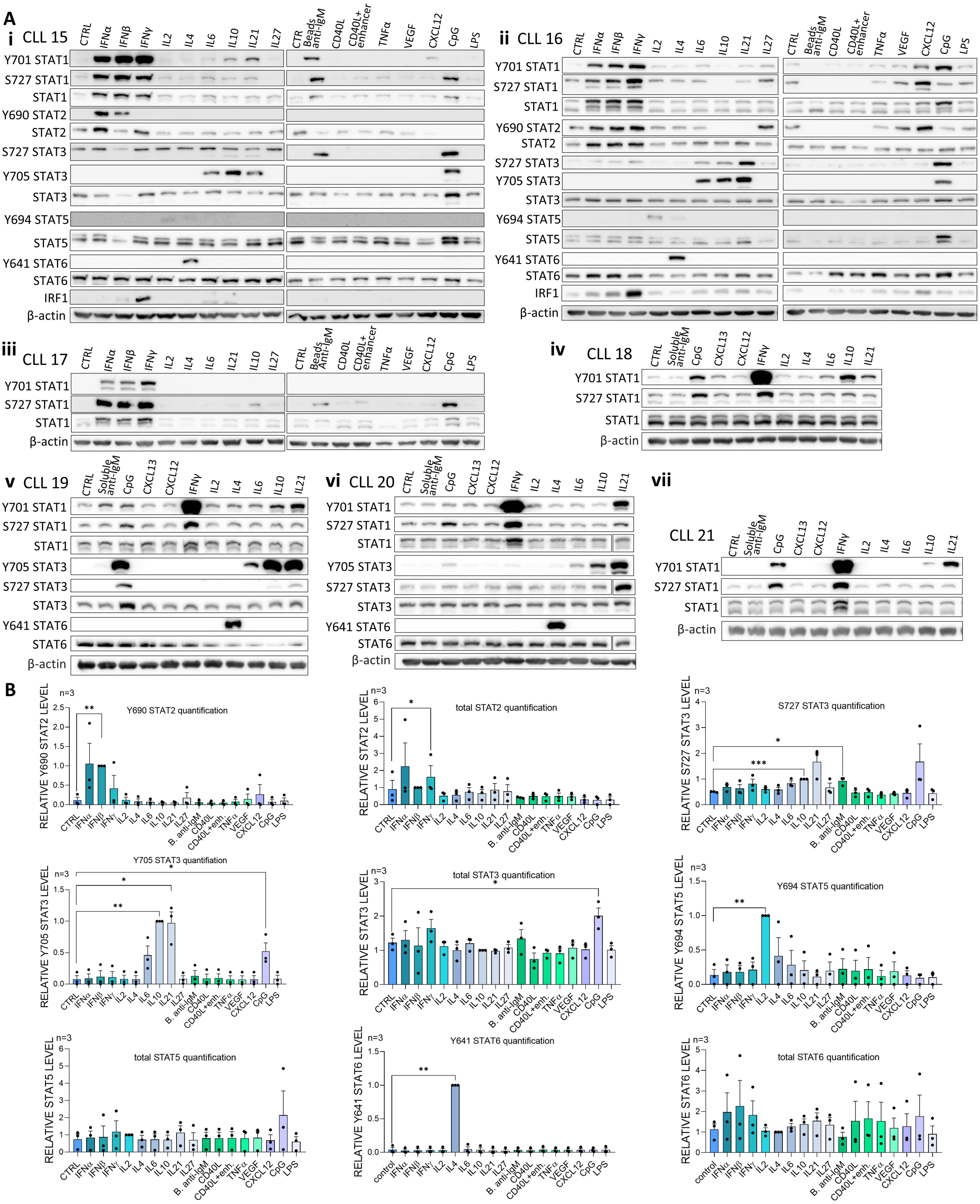



**Supplemental Figure 2. Activation of STAT family members following a stimulation with microenvironmental factors.**

**(A)** The activity (phosphorylation) of STAT family members in primary CLL cells (n=7) following treatment (24 hrs) with a panel of stimuli. IFNα, IFNβ, IFNγ, IL2, IL4, IL6, IL10, IL21, IL27, TNFα, and VEGF were used at 10 ng/ml; CD40L, enhancer, CpG, and LPS at 1 µg/ml; CXCL12 at 250 ng/ml; CXCL13 at 500 ng/ml; and bead-bound anti-IgM (Beads anti-IgM) at a 2:1 bead-to-cell ratio. **(B)** The quantification of immunoblots for each STAT protein and its phosphorylated forms from [A]. $*p<0.05$, $**p<0.01$, $***p<0.001$. Error bars represent standard error of the mean in all relevant panel figures. Characteristics of the primary CLL samples are provided in **supplemental Table 1**.

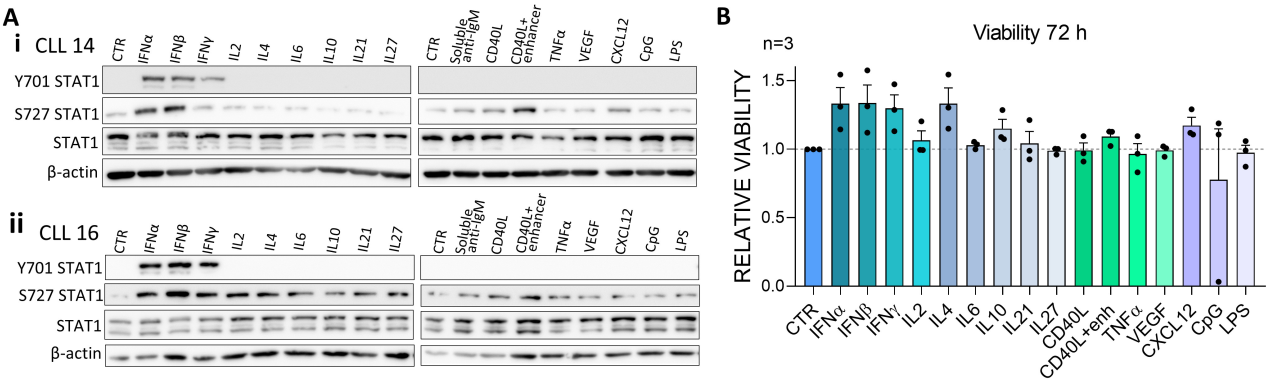


**Supplemental Figure 3. Activation of STAT family members following a stimulation with microenvironmental factors.**

**(A)** The levels of STAT1 and its phosphorylated forms in primary CLL cells from two CLL samples following treatment (10 min) with a panel of stimuli. IFNα, IFNβ, IFNγ, IL2, IL4, IL6, IL10, IL21, IL27, TNFα, and VEGF were used at 10 ng/ml; CD40L, enhancer, CpG, and LPS at 1 µg/ml; CXCL12 at 250 ng/ml; CXCL13 at 500 ng/ml. **(B)** Relative viability of primary CLL cells following treatment (72 hrs) with a panel of stimuli (n=3). IFNα, IFNβ, IFNγ, IL2, IL4, IL6, IL10, IL21, IL27, TNFα, and VEGF were used at 10 ng/ml; CD40L, enhancer, CpG, and LPS at 1 µg/ml; CXCL12 at 250 ng/ml; CXCL13 at 500 ng/ml; and bead-bound anti-IgM at a 2:1 bead-to-cell ratio. Cell viability (7AAD/DiOC6 staining) is shown relative to the control (CTRL) condition. $*p<0.05$, $**p<0.01$, $***p<0.001$. Error bars represent standard error of the mean in all relevant panel figures. Characteristics of the primary CLL samples are provided in **supplemental Table 1**.

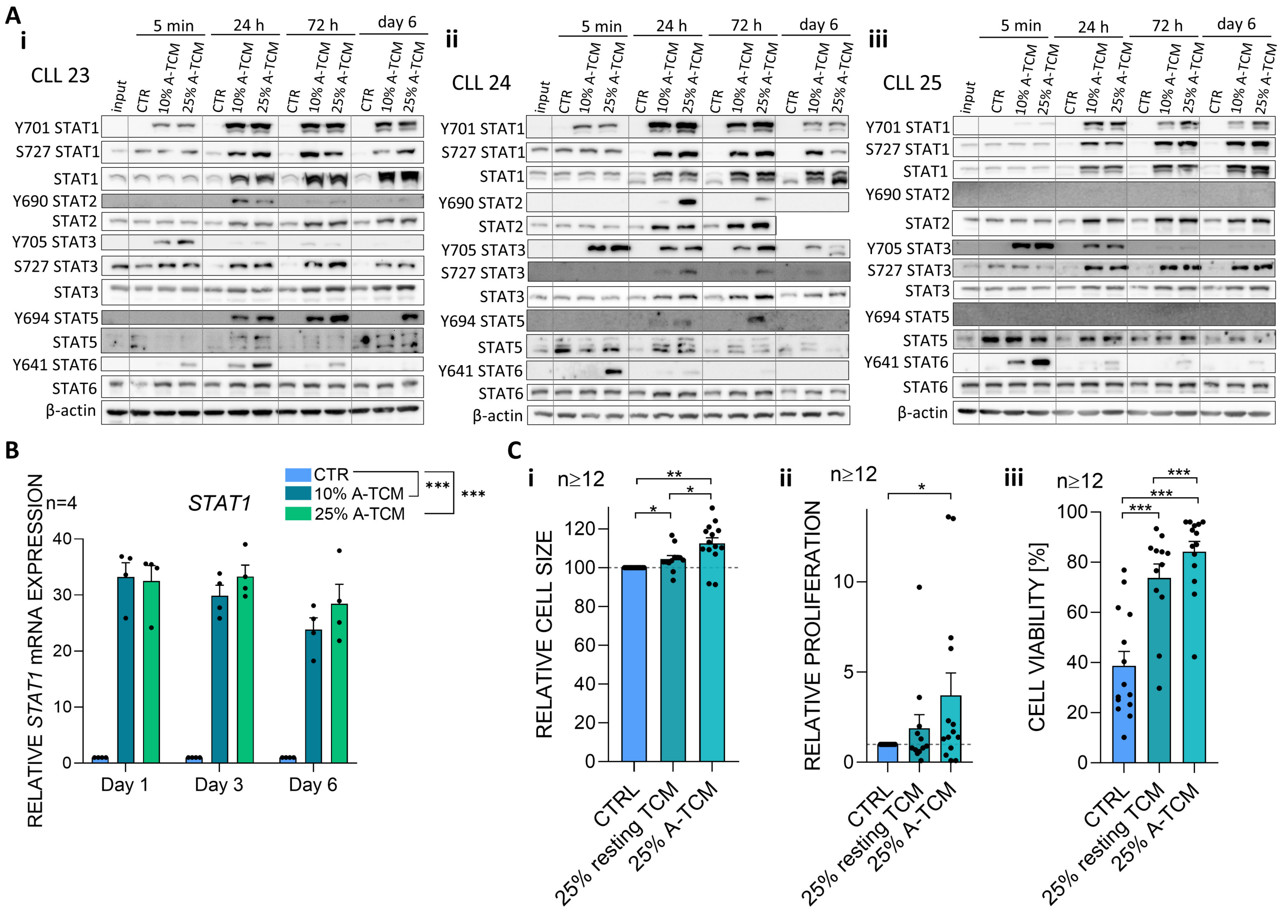


**Supplemental Figure 4. STAT1 is activated by T-cells in CLL.**

**(A)** Immunoblots of STAT family members after stimulation of primary CLL cells from three additional CLL patients with 10% or 25% conditioned medium from activated T-cells (A-TCM). **(B)** Relative *STAT1* mRNA expression (qRT-PCR) in primary CLL cells after stimulation with 10% or 25% conditioned medium from activated T-cells (A-TCM) (n=4). **(C)** The cell size, proliferation, and viability (7AAD staining) of primary CLL cells following 7-day treatment with 25% conditioned medium from non-activated T-cells (resting TCM) or 25% conditioned medium from activated T-cells (A-TCM) (n=12). Cells cultured on plastic were used as control (CTRL). *$p<0.05$, **$p<0.01$, ***$p<0.001$. Error bars represent standard error of the mean in all relevant panel figures. Characteristics of the primary CLL samples are provided in **supplemental Table 1**.

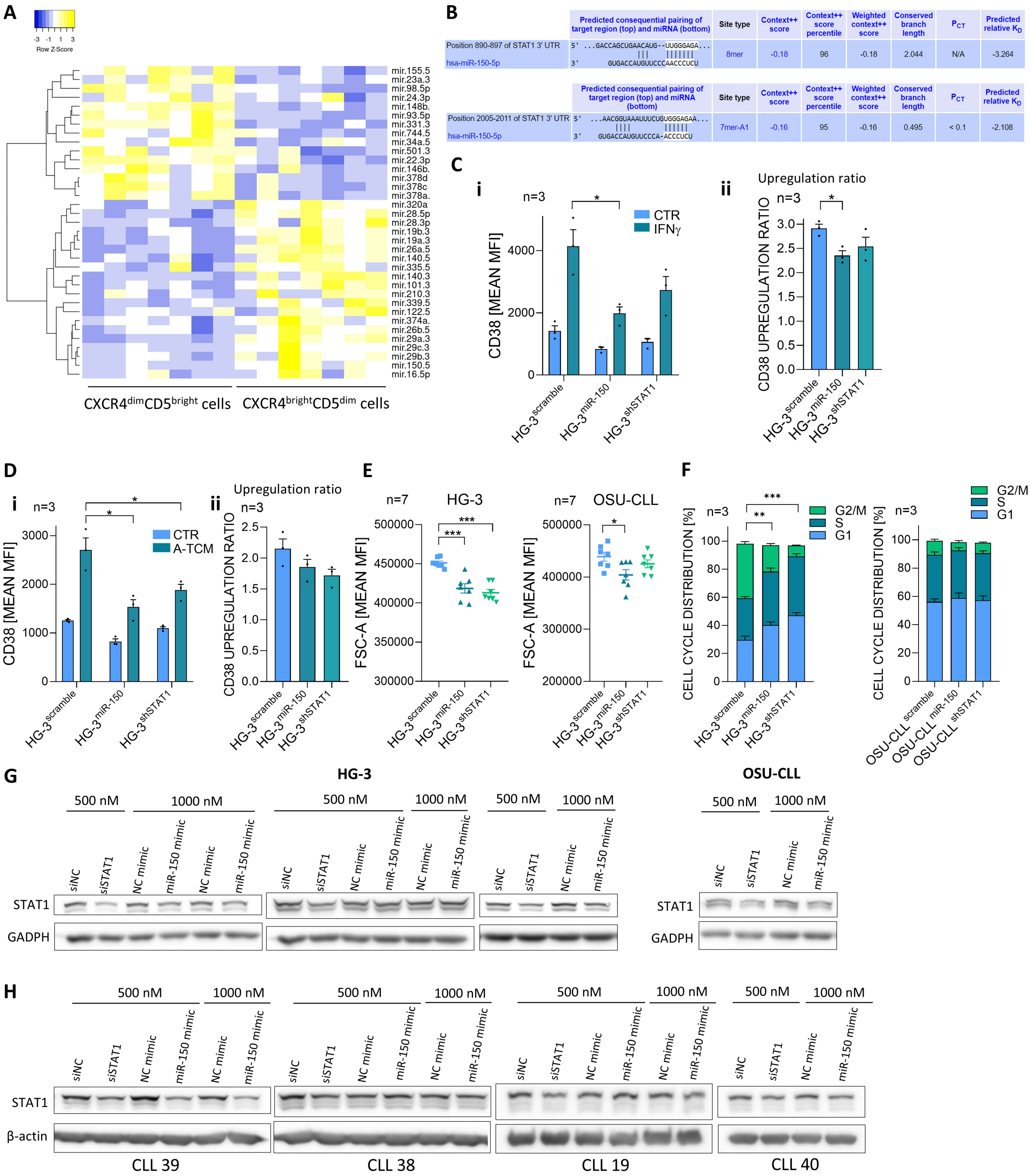


**B**

| | Predicted consequential pairing of target region (top) and miRNA (bottom) | Site type | Context++ score | Context++ score percentile | Weighted context++ score | Conserved branch length | $P_{CT}$ | Predicted relative $K_D$ |
|---|---|---|---|---|---|---|---|---|
| Position 890-897 of STAT1 3' UTR<br>hsa-miR-150-5p | 5' ...GACCAGCUGAACAUG--UUGGGAGA...<br>\|\|\| \|\|\|\|\|\|\|<br>3' GUGACCAUGUUCCCAACCCUCU | 8mer | -0.18 | 96 | -0.18 | 2.044 | N/A | -3.264 |

| | Predicted consequential pairing of target region (top) and miRNA (bottom) | Site type | Context++ score | Context++ score percentile | Weighted context++ score | Conserved branch length | $P_{CT}$ | Predicted relative $K_D$ |
|---|---|---|---|---|---|---|---|---|
| Position 2005-2011 of STAT1 3' UTR<br>hsa-miR-150-5p | 5' ...AACGGUAAAUUUCUGUGGGAGAA...<br>\|\|\|\| \|\|\|\|\|\|<br>3' GUGACCAUGUUCCCA-ACCCUCU | 7mer-A1 | -0.16 | 95 | -0.16 | 0.495 | < 0.1 | -2.108 |

**Supplemental Figure 5. *miR-150* targets STAT1 mRNA in CLL cells.**

**(A)** Differentially expressed miRNAs (n=35) between resting ($CXCR4^{bright}CD5^{dim}$) and proliferative ($CXCR4^{dim}CD5^{bright}$) intraclonal CLL subpopulations ($P_{adj}<0.05$, fold-change>1.5; base mean>200). **(B)** The *miR-150* binding sites in the STAT1 gene predicted by the TargetScan database. **(C)** The CD38 receptor levels[53] after treatment with 50 ng/ml IFNγ (n=3, 24 hrs) in HG-3 cells overexpressing *miR-150* ($HG\text{-}3^{miR\text{-}150}$), shRNA against STAT1 ($HG\text{-}3^{shSTAT1}$), and control construct ($HG\text{-}3^{scramble}$) (**i**), and the upregulation ratio of CD38 expression after IFNγ treatment (n=3) (**ii**). **(D)** The CD38 receptor levels after treatment with 25% conditioned medium from activated T-cells (A-TCM) (n=3, 24 hrs) in HG-3 cells overexpressing *miR-150* ($HG\text{-}3^{miR\text{-}150}$), shRNA against STAT1 ($HG\text{-}3^{shSTAT1}$), and control construct ($HG\text{-}3^{scramble}$) (**i**), and the upregulation ratio of CD38 expression after 25% conditioned medium from activated T-cells (A-TCM) treatment (n=3) (**ii**). **(E)** The cell size of HG-3 cells overexpressing *miR-150* ($HG\text{-}3^{miR\text{-}150}$), shRNA against STAT1 ($HG\text{-}3^{shSTAT1}$), and control construct ($HG\text{-}3^{scramble}$), and of OSU-CLL cells overexpressing *miR-150*

(OSU-CLL$^{\text{miR-150}}$), shRNA against STAT1 (OSU-CLL$^{\text{shSTAT1}}$), and control construct (OSU-CLL$^{\text{scramble}}$) (n=7). **(F)** The cell cycle analysis of HG-3 cells overexpressing *miR-150* (HG-3$^{\text{miR-150}}$), shRNA against STAT1 (HG-3$^{\text{shSTAT1}}$), and control construct (HG-3$^{\text{scramble}}$), and of OSU-CLL cells overexpressing *miR-150* (OSU-CLL$^{\text{miR-150}}$), shRNA against STAT1 (OSU-CLL$^{\text{shSTAT1}}$), and control construct (OSU-CLL$^{\text{scramble}}$) (n=3). **(G)** Immunoblots of STAT1 protein levels in CLL cell lines (HG-3 and OSU-CLL) 48 hrs after electroporation with siRNA against STAT1 (siSTAT1), non-targeting siRNA (siNC), *miR-150* mimic, or non-targeting mimic (NC mimic). **(H)** An immunoblot of STAT1 protein levels in primary CLL cells (n=4) 72 hrs after electroporation with siRNA against STAT1 (siSTAT1), non-targeting siRNA (siNC), *miR-150* mimic, or non-targeting mimic (NC mimic). *$p<0.05$, **$p<0.01$, ***$p<0.001$. Error bars represent standard error of the mean in all relevant panel figures. Characteristics of the primary CLL samples are provided in **supplemental Table 1**.

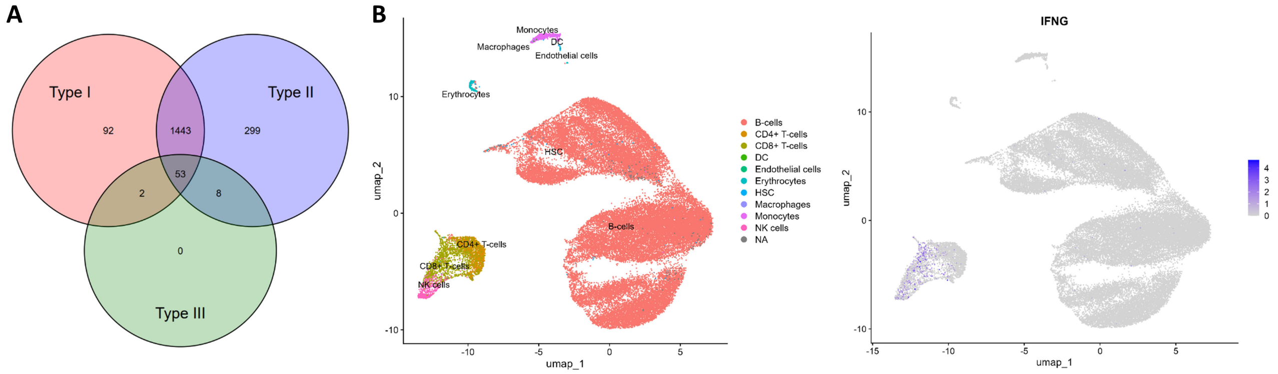


**Supplemental Figure 6. IFN signaling in proliferative CLL cells and its expression in CLL lymph nodes.** **(A)** The analysis of differentially expressed genes ($P_{adj}<0.05$, fold-change>1.5, baseMean>10) between CXCR4/CD5 CLL subpopulations using the Interferome database (Interferome v2.0 (http://interferome.its.monash.edu.au/interferome/).[54] The Venn diagram shows the number of genes regulated by type I, II and/or III IFN. Type II and III IFN-regulated genes may be under-represented, as the database contains far fewer type II and III than type I datasets. In our analysis, type II–specific genes outnumbered type I–specific genes (299 vs. 92), suggesting predominant type II IFN (IFNγ) signaling. **(B)** *IFNG* mRNA expression in various cell types in the CLL lymph nodes (scRNA-seq, GSE161610).[35]

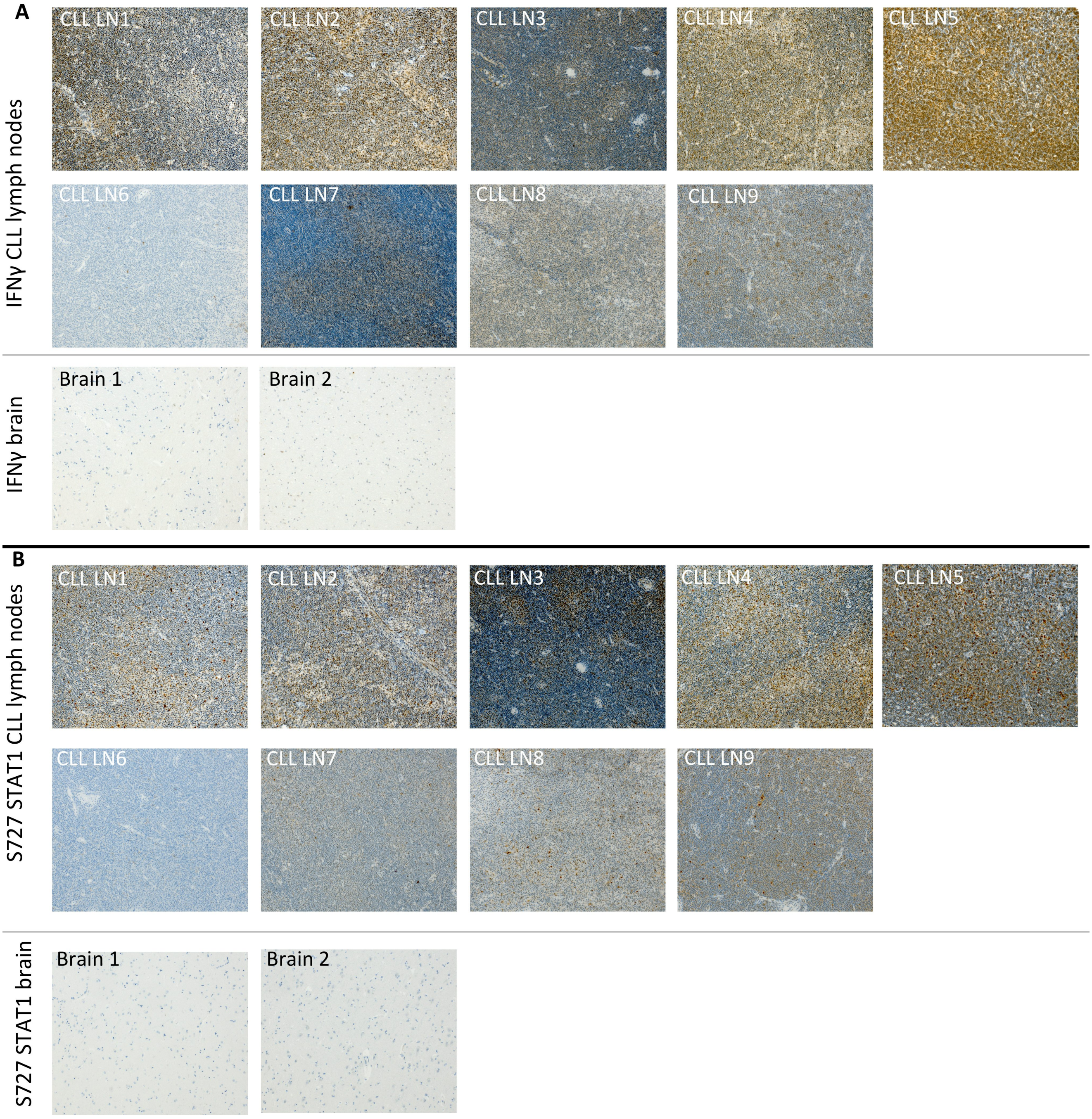


**Supplemental Figure 7. Immunohistochemical analysis of IFNγ and pSTAT1 [S727] in CLL lymph nodes.**

**(A)** The immunohistochemistry analysis of IFNγ protein expression in CLL lymph node samples (n=9). A representative image is shown for each patient sample, and representative images of two negative controls (brain tissue) are included. **(B)** The immunohistochemistry analysis of pSTAT1 [S727] expression in CLL lymph node samples (n=9). A representative image is shown for each patient sample, and representative images of two negative-control brain tissues are included. Images were acquired using a 20× objective. Characteristics of the primary CLL samples are provided in **supplemental Table 1**.

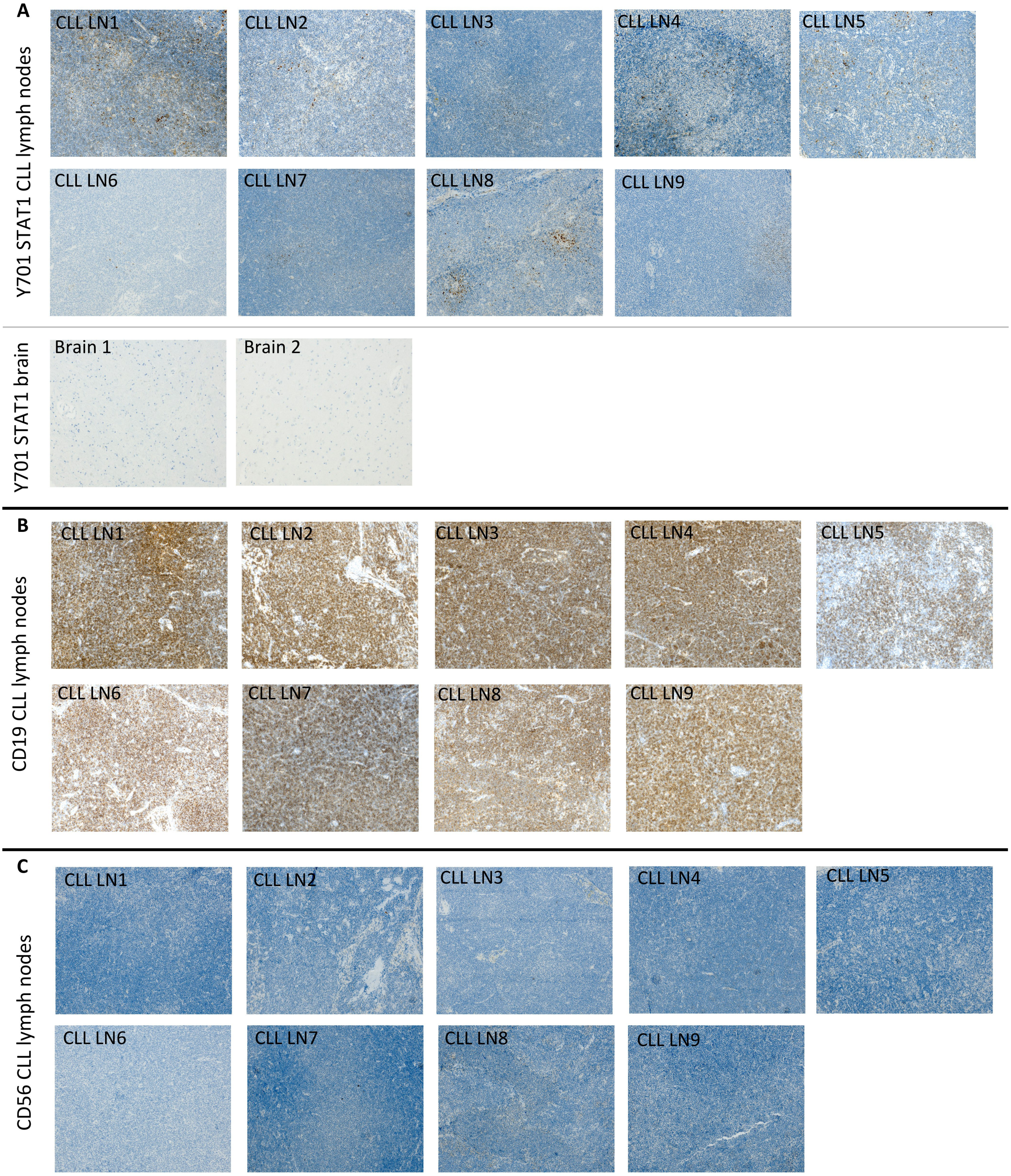


**Supplemental Figure 8. Immunohistochemical analysis of pSTAT1 [Y701], CD19, and CD56 in CLL lymph node samples.**

**(A)** The immunohistochemistry analysis of pSTAT1 [Y701] expression in CLL lymph node samples (n=9). A representative image is shown for each patient sample, and representative images of two negative controls (brain tissue) are included. **(B)** The immunohistochemistry analysis of CD19 expression in CLL lymph node samples (n=9). **(C)** The immunohistochemistry analysis of CD56 expression in CLL lymph node samples (n=9). Images were acquired using a 20× objective. Characteristics of the primary CLL samples are provided in **supplemental Table 1**.

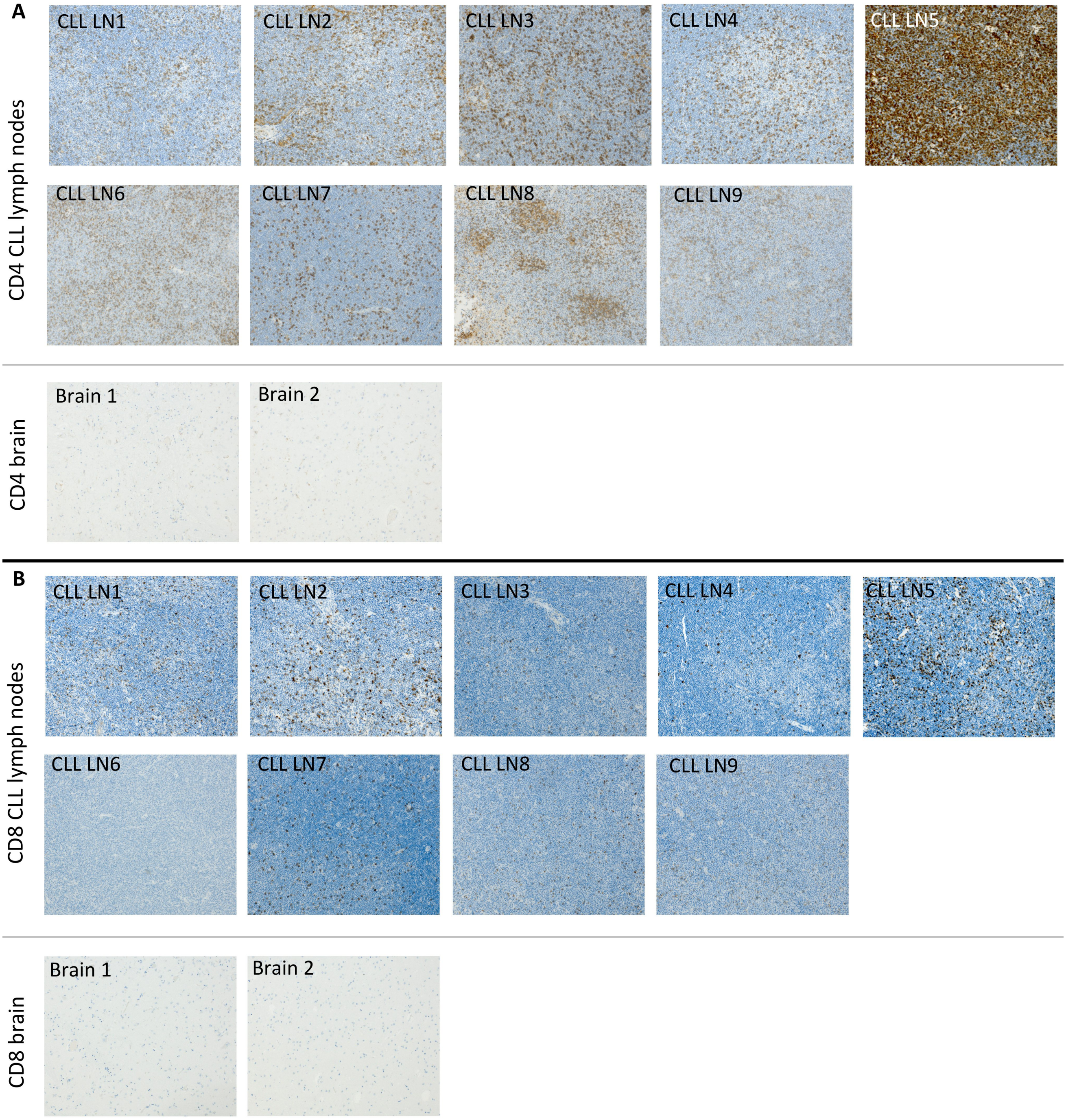


**Supplemental Figure 9. Immunohistochemical analysis of CD4 and CD8 in CLL lymph node samples.** **(A)** The immunohistochemistry analysis of CD4 expression in CLL lymph node samples (n=9). A representative image is shown for each patient sample, and representative images of two negative controls (brain tissue) are included. **(B)** The immunohistochemistry analysis of CD8 expression in CLL lymph node samples (n=9). A representative image is shown for each patient sample, and representative images of two negative-control brain tissues are included. Images were acquired using a 20× objective. Characteristics of the primary CLL samples are provided in **supplemental Table 1**.

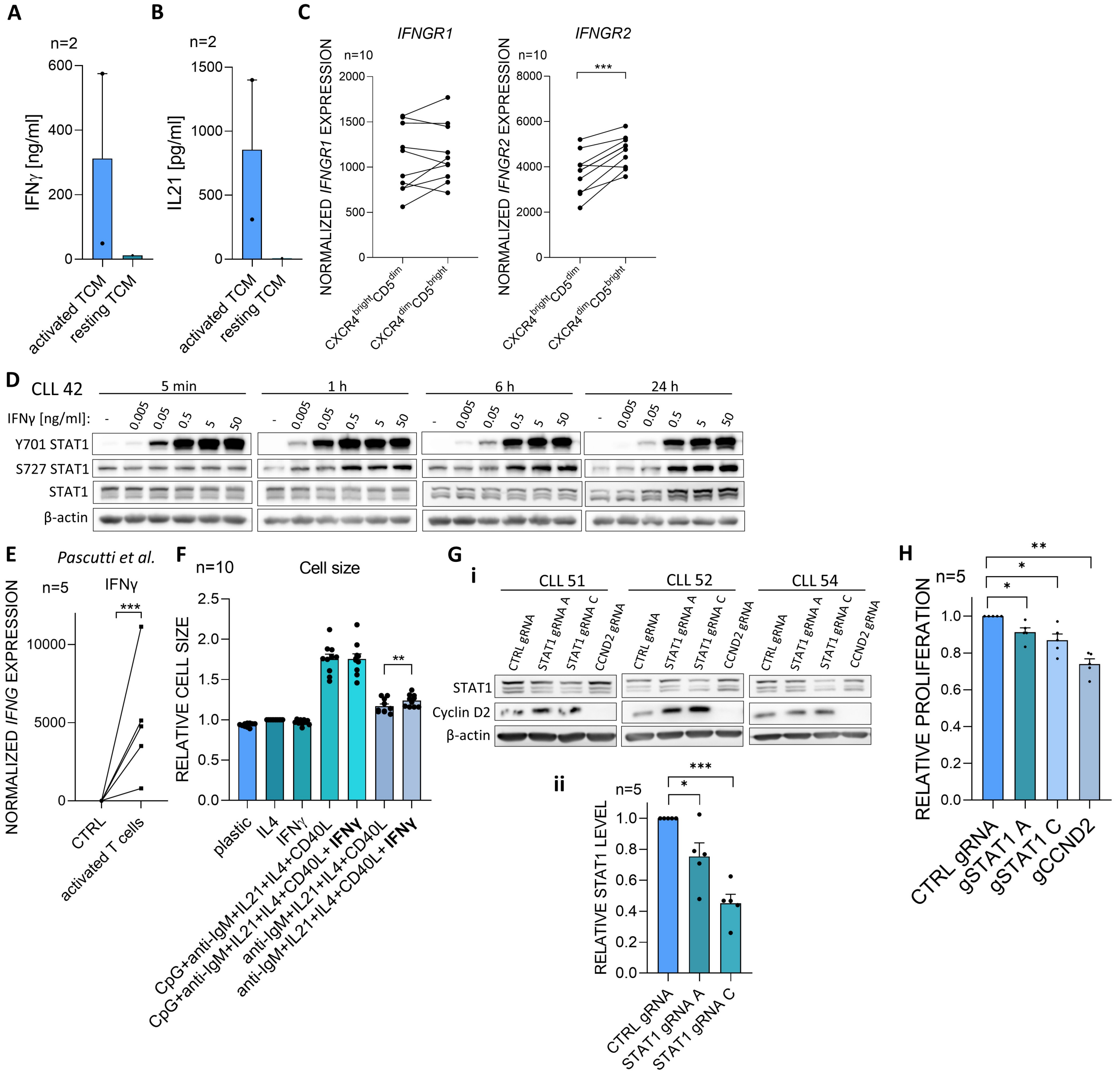



**Supplemental Figure 10. IFNγ and IL21 production by T-cells and IFNγ signaling in primary CLL cells.** **(A)** The concentration of IFNγ in conditioned medium from activated T-cells (A-TCM) or from resting T-cells (resting TCM) (ELISA) (n=2). **(B)** The concentration of IL21 in conditioned medium from activated T-cells (A-TCM) or resting T-cells (resting TCM) (ELISA) (n=2). **(C)** *IFNGR1* and *IFNGR2* mRNA expression in CXCR4/CD5 CLL subpopulations (RNA-seq, 10 pairs). **(D)** An immunoblot of STAT1 levels and its phosphorylation [Y701, S727] after primary CLL cell stimulation with the indicated IFNγ concentrations (0.005-50 ng/ml) or vehicle for various time points (5 min – 24 hrs) in a second CLL patient. **(E)** *IFNG* mRNA expression in CLL cells co-cultured with activated T-cells (n=5) (dataset ref. Pascutti et al.[36]). **(F)** The cell size of primary CLL cells (n=10) cultured on plastic and treated for 7-days with IL4, IFNγ, CpG + anti-IgM + IL21 + IL4 + CD40L ± IFNγ, anti-IgM + IL21 + IL4 + CD40L ± IFNγ, or vehicle (plastic). The following concentrations were used: 10 ng/ml IL4, 10 ng/ml IFNγ, 25 ng/ml IL21, 10 μg/ml soluble anti-IgM, 1 μg/ml CD40L, 1 μg/ml CpG. **(G)** An immunoblot of STAT1 and CCND2 levels in other primary CLL samples electroporated with Cas9-RNP complex with two different gRNAs against STAT1 (gSTAT1 A,C), or CCND2 (gCCND2), or control gRNA (CTRL gRNA) (9 days post-transfection) **(i)**. STAT1 levels measured by intracellular flow cytometry **(ii)**. 48 hrs post-transfection, primary CLL cells were stimulated (7 days) by the proliferative mix of IFNγ, IL21, CD40L, IL4, anti-IgM, CpG (see supplemental Methods). (**H**) The relative proliferation (CFSE dilution visualized as 1/CFSE MFI) in primary CLL cells with STAT1 or CCND2 knockdown (as described in [G]). *$p<0.05$, **$p<0.01$, ***$p<0.001$. Error bars represent standard error of the mean in all relevant panel figures. Characteristics of the primary CLL samples are provided in **supplemental Table 1**.

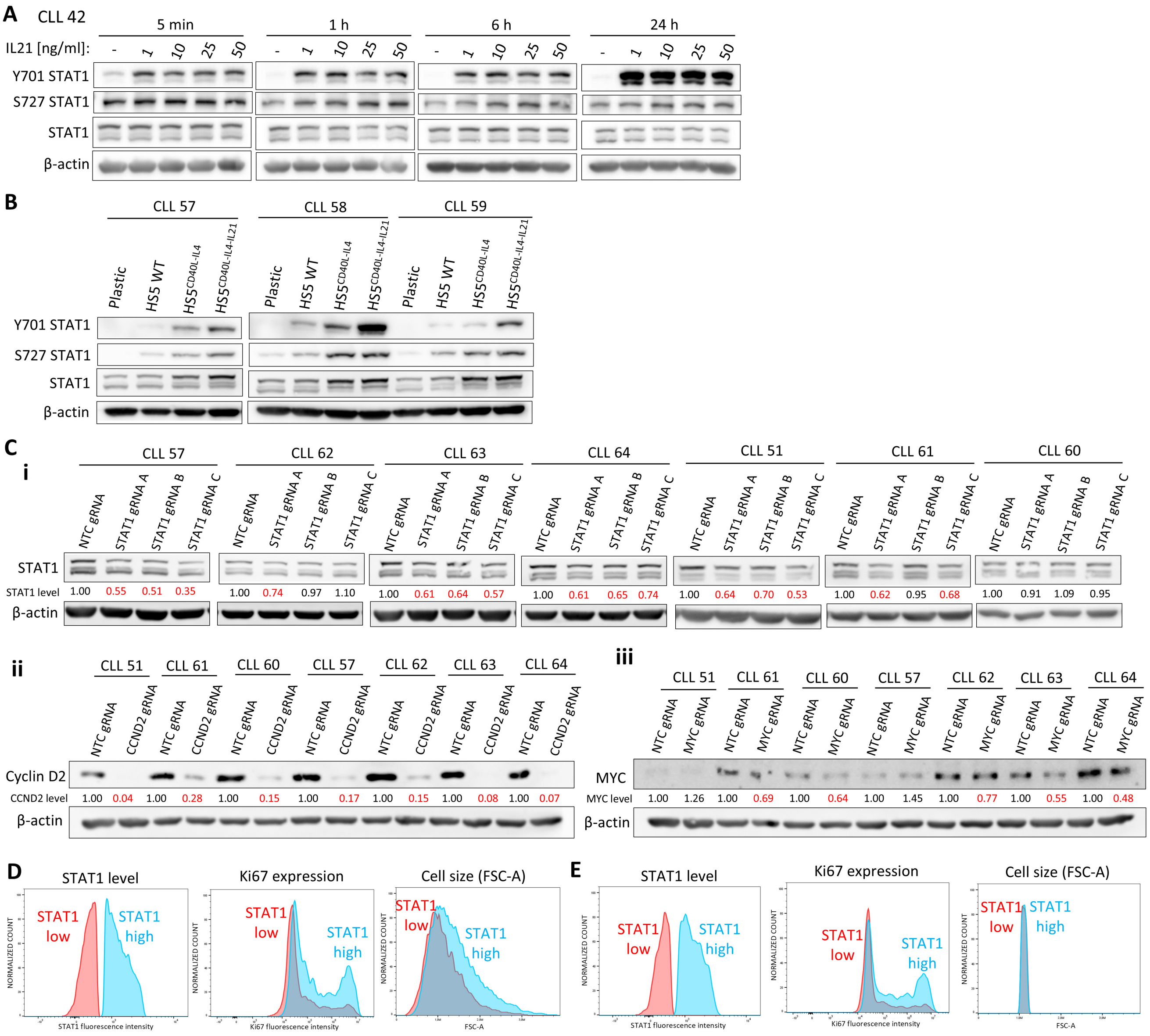


**Supplemental Figure 11. IL21 increases proliferation of primary CLL cells.**
**(A)** A representative immunoblot of STAT1 levels and its phosphorylation [Y701, S727] after primary CLL cell stimulation with the indicated IL21 concentrations (1-50 ng/ml) or vehicle for various time points (5 min – 24 hrs). **(B)** An immunoblot for expression and phosphorylation of STAT1 after primary CLL cell culture (n=4, 24 hrs) with HS5 wild-type cells ($HS5^{WT}$), or HS5 cells engineered for expression of CD40L and IL4 ($HS5^{CD40L-IL4}$) or CD40L and IL4 and IL21 ($HS5^{CD40L-IL4-IL21}$). **(C)** Primary CLL cells were pre-stimulated on irradiated $HS5^{CD40L-IL4-IL21}$ cells for 3 days, electroporated with Cas9–RNP complexes containing the indicated gRNAs, and subsequently cultured on $HS5^{CD40L-IL4-IL21}$ cells for an additional 8 days (see supplemental Methods). Immunoblots of all samples (4 days post-electroporation) showing STAT1 protein levels in cells electroporated with three different gRNAs targeting *STAT1* (STAT1 gRNA A,B,C; **i**), a gRNA targeting *CCND2* (CCND2 gRNA; **ii**), a gRNA targeting *MYC* (MYC gRNA; **iii**), or a non-targeting control gRNA (CTRL gRNA) (n=7). Only samples with at least 20% downregulation were considered for further analysis. **(D)** Intracellular staining of STAT1 and Ki67 in a primary CLL sample (CLL 26) following STAT1 CRISPR-mediated depletion. STAT1 and Ki67 expression and cell size (FSC) were compared between STAT1-deficient (STAT1-low) and STAT1-high cells. **(E)** Intracellular staining of STAT1 and Ki67 in a primary CLL sample (CLL 26) following STAT1 CRISPR-mediated depletion. STAT1 and Ki67 expression and cell size (FSC) were compared between STAT1-deficient (STAT1-low) and STAT1-high cells. The analysis was performed using gating based on equal cell size (FSC). Characteristics of the primary CLL samples are provided in **supplemental Table 1**.

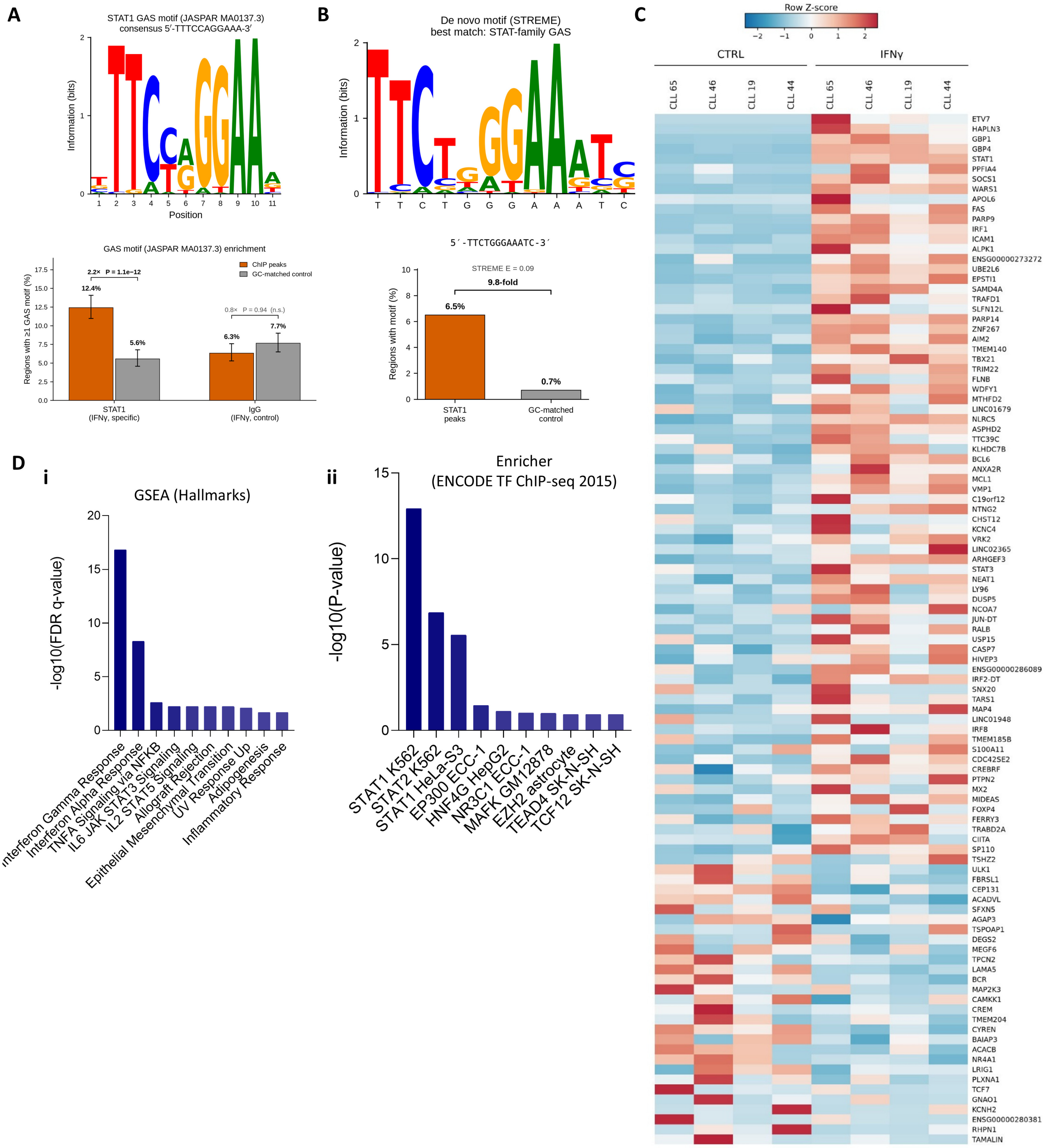


**Supplemental Figure 12. Genome-wide identification of STAT1 target genes in IFNγ-stimulated primary CLL cells using ChIP-seq.**

**(A)** The enrichment of the STAT1 GAS motif (JASPAR MA0137.3) in STAT1 ChIP-seq peaks versus GC content–matched control regions (FIMO, motif $P<10^{-4}$; Fisher exact test), with no enrichment in IFNγ-matched IgG control peaks (0.8-fold; $P=0.94$, n.s.). **(B)** De novo motif discovery (STREME) independently recovered the GAS element (consensus 5′-TTCTGGGAAATC-3′; logo, left) as the top sequence-specific motif, enriched in STAT1 peaks versus GC-matched control regions (right; 6.5% vs. 0.7%; 9.8-fold). The motif matched STAT-family GAS profiles by TOMTOM. **(C)** Heatmap showing RNA-seq expression of the 103 STAT1-bound genes differentially expressed following IFNγ treatment (ChIP-seq $q<0.05$; RNA-seq $Padj<0.05$, fold-change>1.5, baseMean>10). Rows represent genes, and columns represent four CLL samples under control (CTRL) and IFNγ-treated conditions. Expression values are displayed as row Z-scores, with red and blue indicating higher and lower relative expression, respectively. **(D)** The pathway (GSEA) and transcription factor (Enrichr) enrichment analysis of STAT1-regulated genes identified by ChIP-seq in IFNγ-stimulated primary CLL cells.

### STAT1

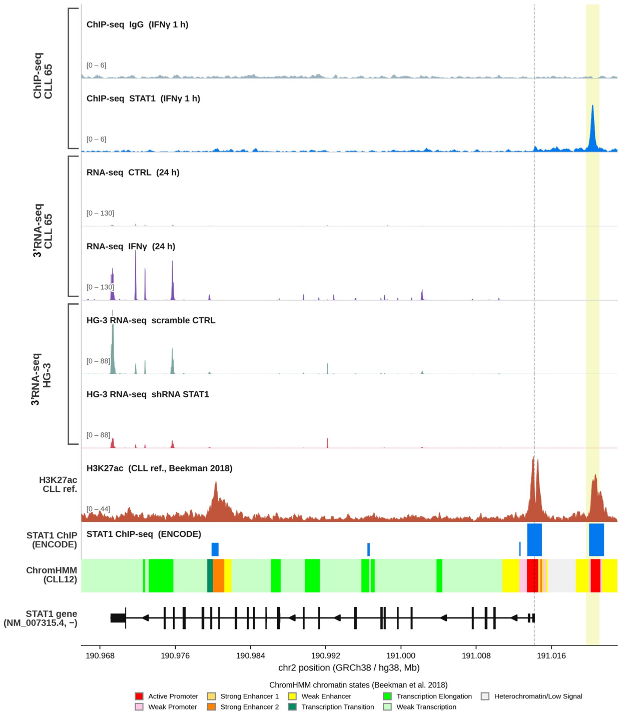


### STAT3

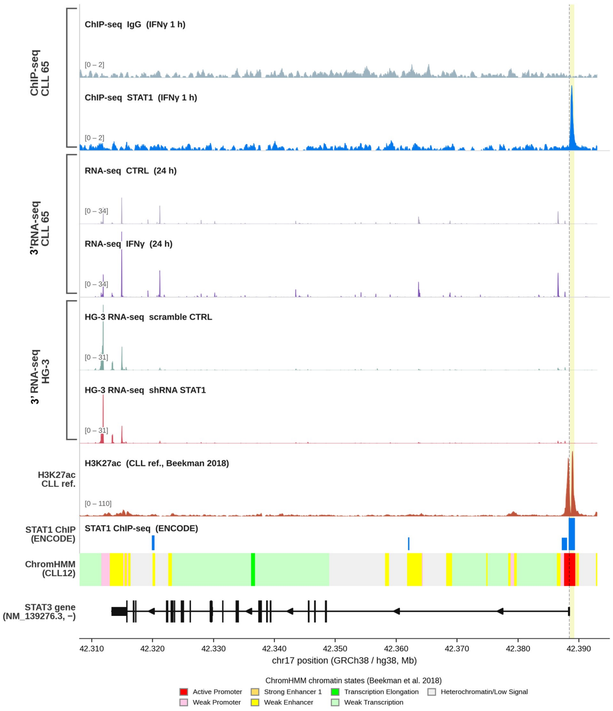


### IRF1

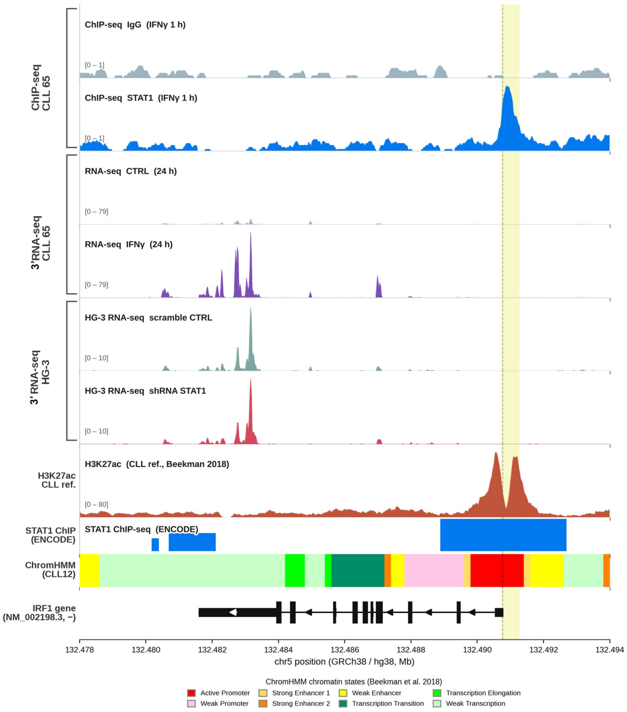


### GBP1

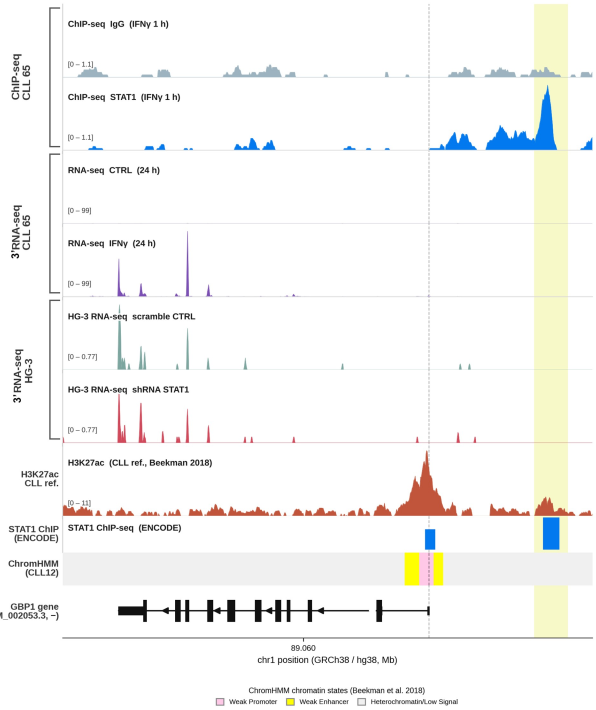

IRF8

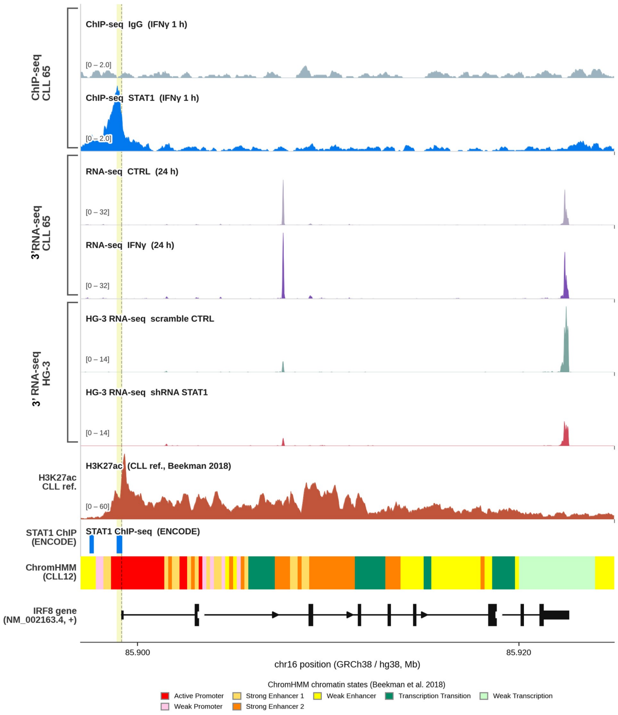



**Supplemental Figure 13. Interferon signaling–related genes regulated by STAT1.**
Multi-track view of the STAT1, STAT3, IRF1, GBP1 and IRF8 loci. Tracks: STAT1 and IgG ChIP-seq in primary CLL cells (IFNγ, 1 hr); RNA-seq in primary CLL cells (CTRL and IFNγ, 24 hrs); RNA-seq in HG-3 cells (scramble CTRL and shRNA STAT1); H3K27ac and chromatin accessibility states (ChromHMM) were obtained from CLL epigenome study,[55] and regulatory elements (ENCODE cCREs, GeneHancer elements) were extracted from databases. STAT1 binding peaks are shown in yellow.

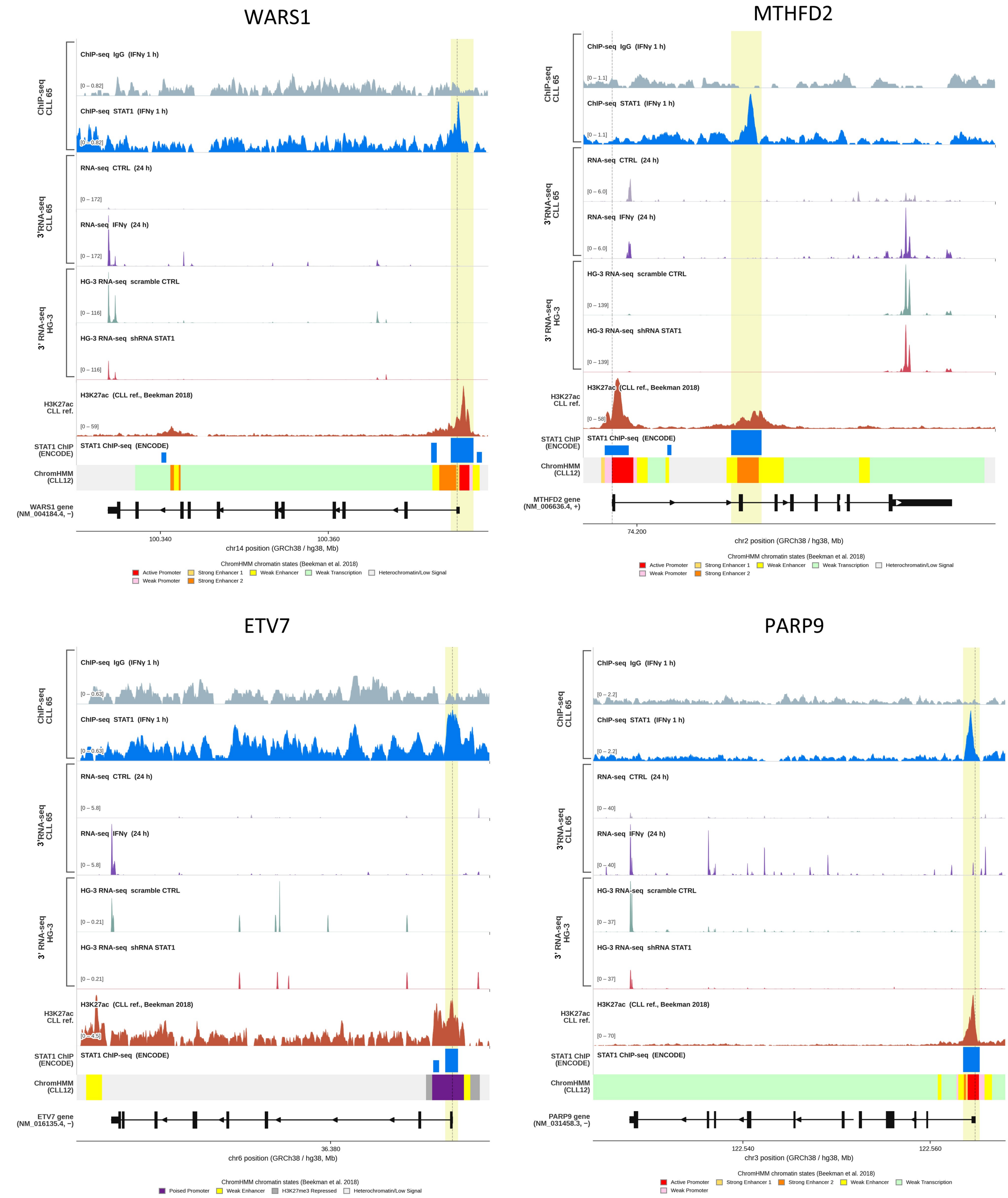


**Supplemental Figure 14. Metabolism and stress response–related genes regulated by STAT1.**
Multi-track view of the WARS1, MTHFD2, ETV7, and PARP9 loci. Tracks: STAT1 and IgG ChIP-seq in primary CLL cells (IFNγ, 1 hr); RNA-seq in primary CLL cells (CTRL and IFNγ, 24 hrs); RNA-seq in HG-3 cells (scramble CTRL and shRNA STAT1); H3K27ac and chromatin accessibility states (ChromHMM) were obtained from CLL epigenome study,[55] and regulatory elements (ENCODE cCREs, GeneHancer elements) were extracted from databases. STAT1 binding peaks are shown in yellow.

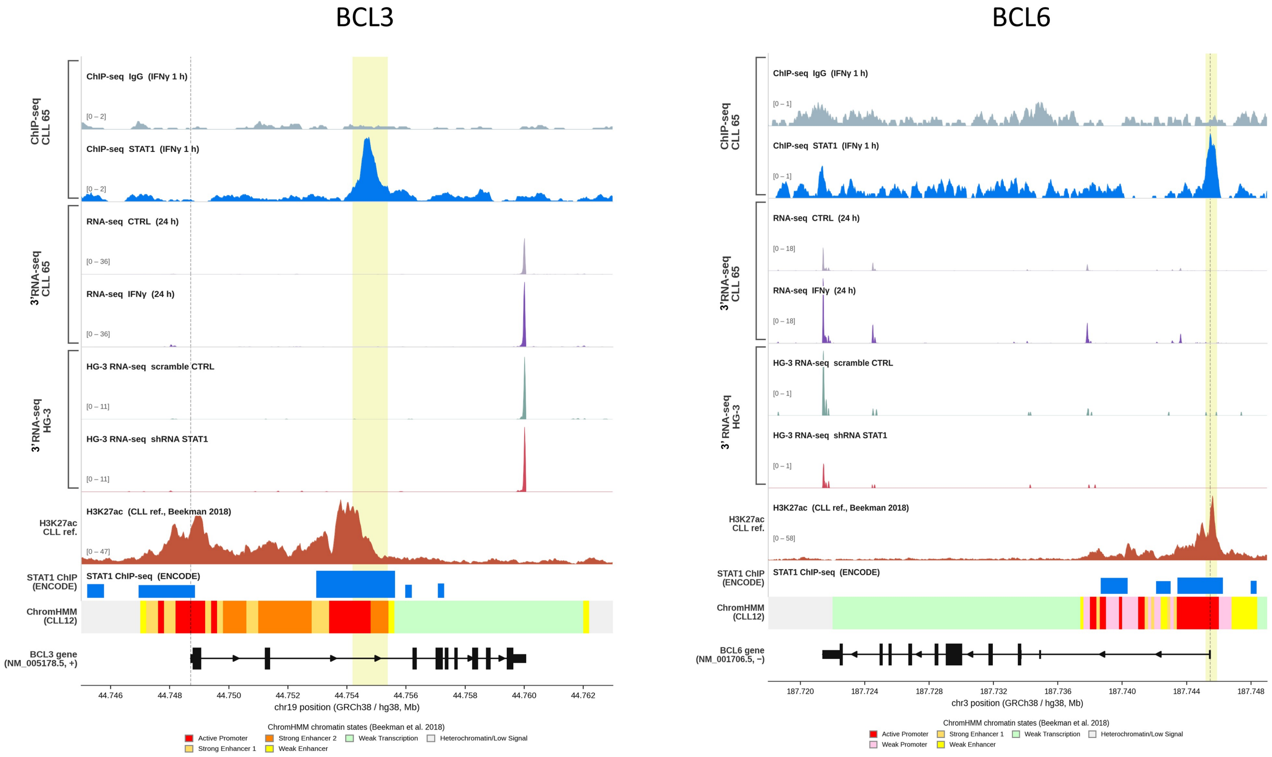


**Supplemental Figure 15. Anti-apoptotic genes regulated by STAT1.**
Multi-track view of the BCL3 and BCL6 loci. Tracks: STAT1 and IgG ChIP-seq in primary CLL cells (IFNγ, 1 hr); RNA-seq in primary CLL cells (CTRL and IFNγ, 24 hrs); RNA-seq in HG-3 cells (scramble CTRL and shRNA STAT1); H3K27ac and chromatin accessibility states (ChromHMM) were obtained from CLL epigenome study,[55] and regulatory elements (ENCODE cCREs, GeneHancer elements) were extracted from databases. STAT1 binding peaks are shown in yellow.

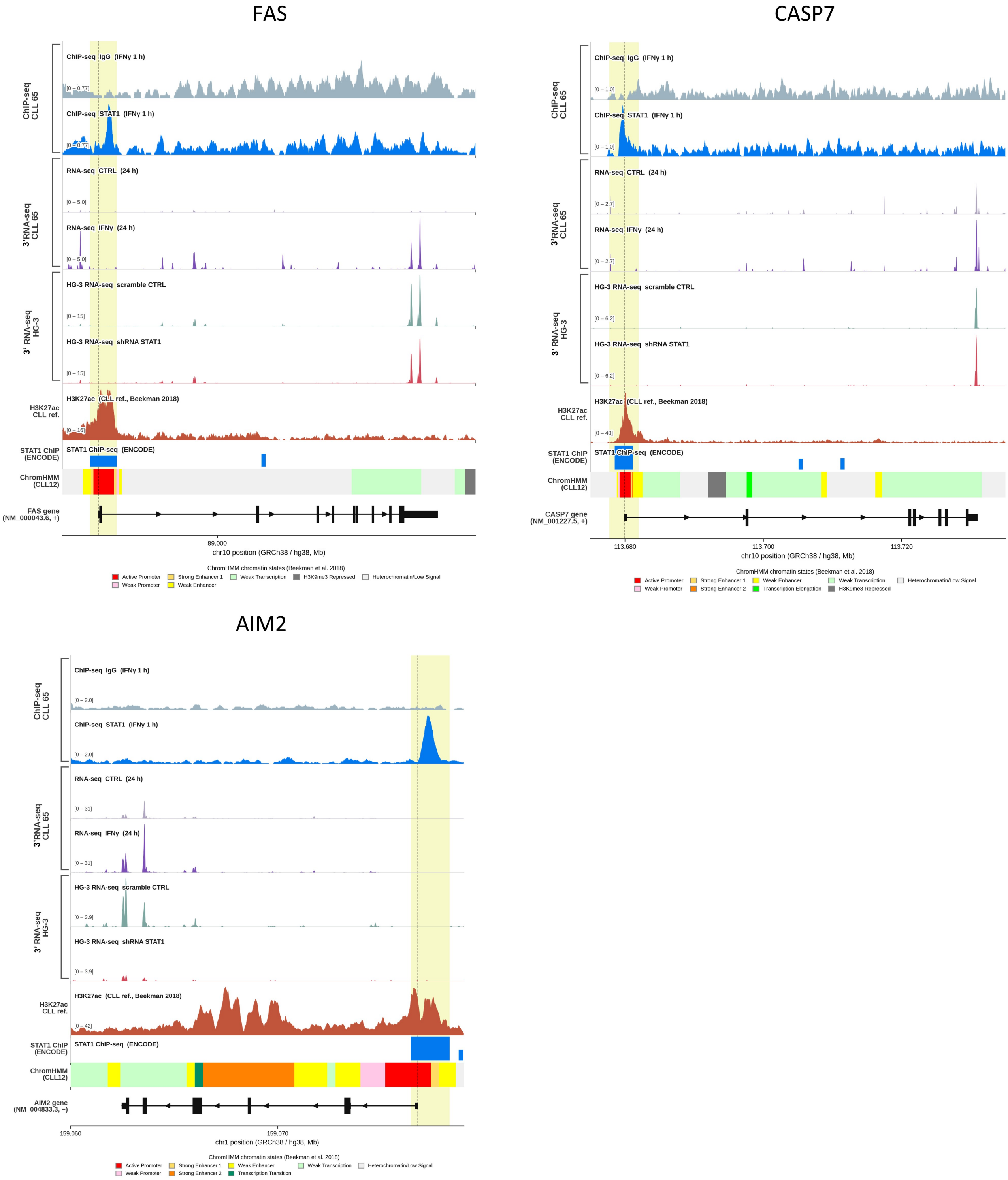


**Supplemental Figure 16. Pro-apoptotic genes regulated by STAT1.**
Multi-track view of the FAS, CASP7, and AIM2 loci. Tracks: STAT1 and IgG ChIP-seq in primary CLL cells (IFNγ, 1 hr); RNA-seq in primary CLL cells (CTRL and IFNγ, 24 hrs); RNA-seq in HG-3 cells (scramble CTRL and shRNA STAT1); H3K27ac and chromatin accessibility states (ChromHMM) were obtained from CLL epigenome study,[55] and regulatory elements (ENCODE cCREs, GeneHancer elements) were extracted from databases. STAT1 binding peaks are shown in yellow.

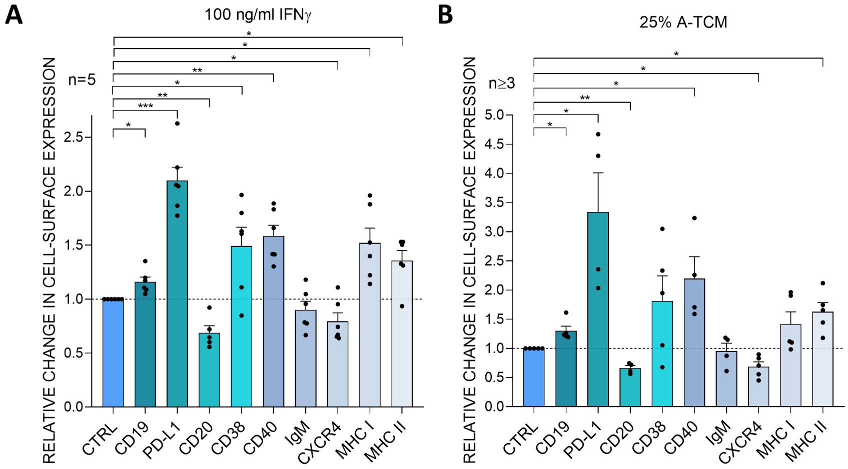


**Supplemental Figure 17. Effect of IFNγ and conditioned medium from activated T-cells on primary CLL cells.**

**(A)** The expression of cell-surface molecules (CD19, PD-L1, CD20, CD38, CD40, IgM, CXCR4, MHC I, and MHC II) on primary CLL cells following 48 hrs treatment with IFNγ (100 ng/ml) or vehicle control (CTRL) (n=5). CD19 showed only minor changes, which may reflect changes in cell size. **(B)** The expression of cell-surface molecules (CD19, PD-L1, CD20, CD38, CD40, IgM, CXCR4, MHC I, and MHC II) on primary CLL cells following 48 hrs treatment with 25% conditioned medium from activated T-cells (A-TCM) (n=3). *$p<0.05$, **$p<0.01$, ***$p<0.001$. Error bars represent standard error of the mean in all relevant panel figures. Characteristics of the primary CLL samples are provided in **supplemental Table 1**.

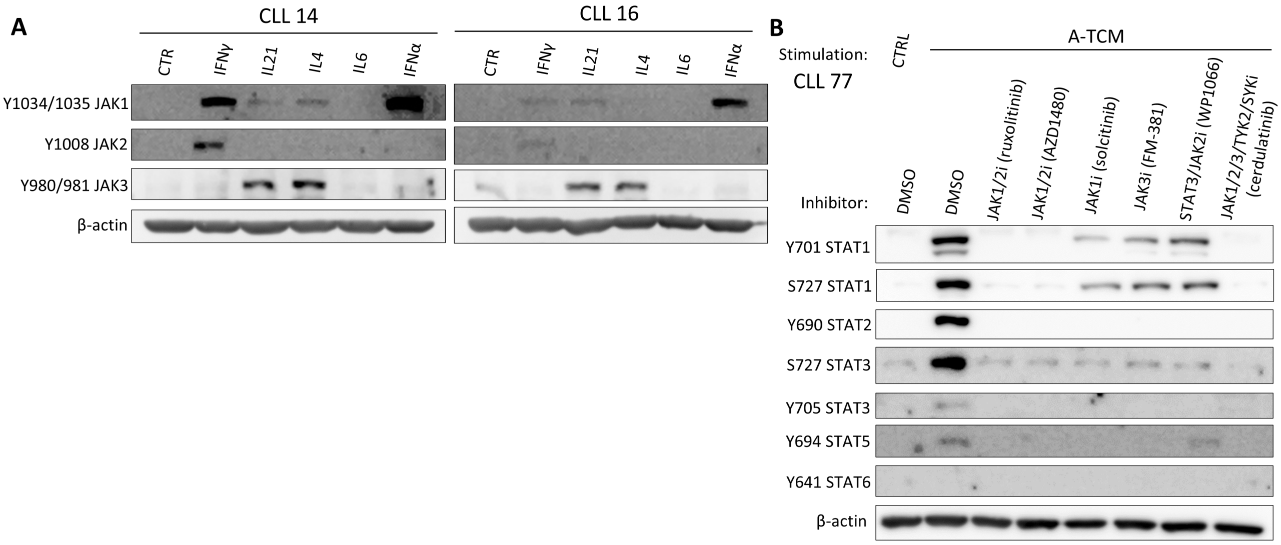


**Supplemental Figure 18. JAK kinases and JAK inhibitors.**
**(A)** An immunoblot showing the phosphorylation of JAK kinases following 10 min IFNγ and IL21 stimulation, with IL4, IL6, and IFNα included as positive controls. All cytokines were used at 10 ng/ml. **(B)** The levels of phosphorylated STAT proteins in a primary CLL sample following treatment (24 hrs) with 10% conditioned medium from activated T-cells (A-TCM) and a panel of JAK inhibitors (1 µM). Characteristics of the primary CLL samples are provided in **supplemental Table 1**.

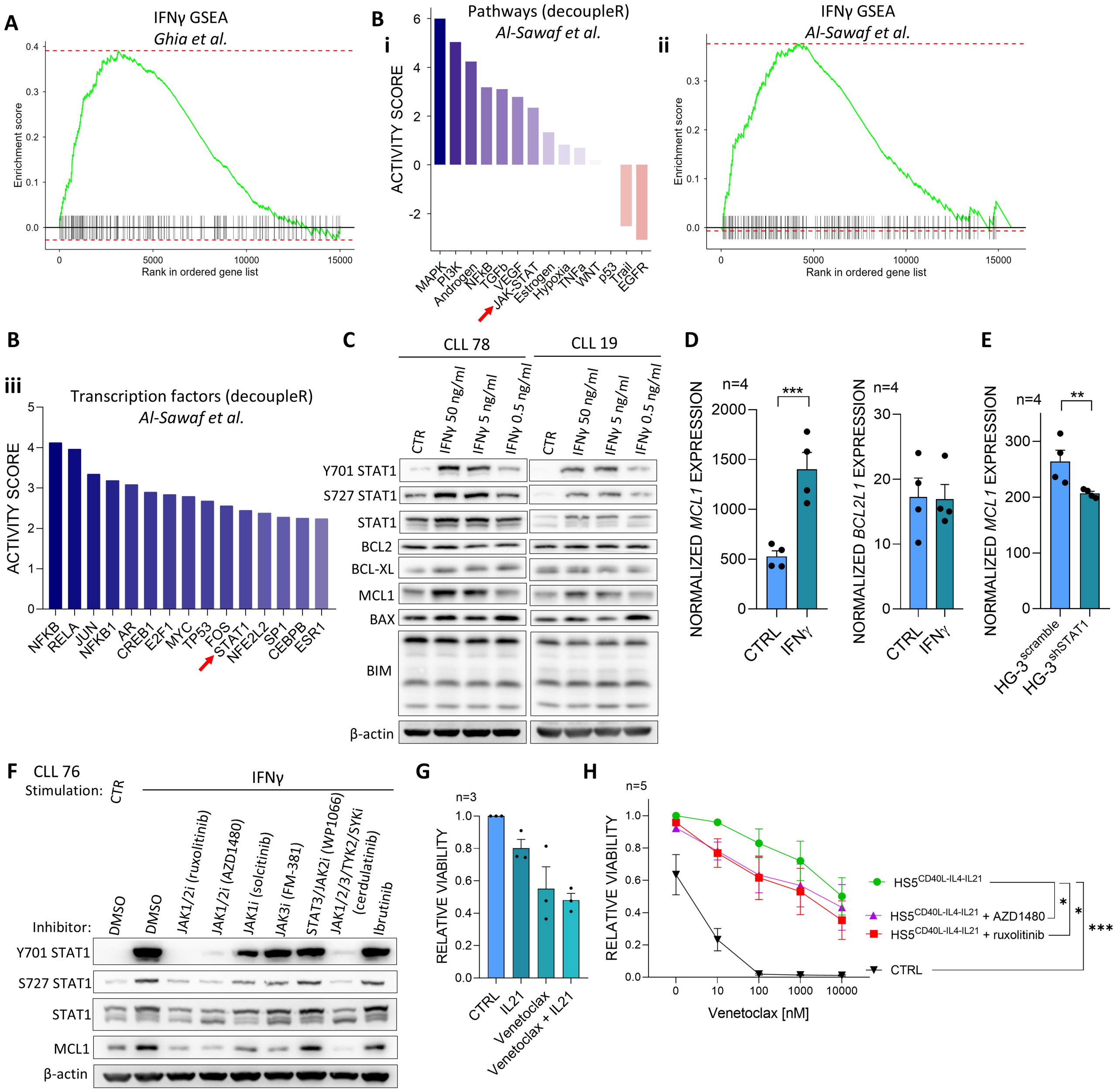


**Supplemental Figure 19. IFNγ-induced venetoclax resistance is reversed by JAK1/2-STAT1 inhibition.** **(A)** Enrichment of IFNγ signaling in post-venetoclax CLL samples (dataset GSE192685 ref. Ghia et al.[38]; n=7 pairs) according to GSEA. **(B)** The analysis of CLL samples before treatment initiation and at disease progression after fixed-duration venetoclax–obinutuzumab therapy in the CLL14 trial (29 pairs, dataset ref. Al-Sawaf et al.,[39] EGAS00001006596). The pathway activity (decoupleR) (**i**); the enrichment of the IFNγ-response signature (GSEA) (**ii**); and the transcription factor activity (decoupleR) (**iii**). **(C)** Immunoblots from two additional CLL patients showing the levels of pro-/anti-apoptotic proteins following treatment with three IFNγ concentrations (0.5 – 50 ng/ml; 24 hrs). **(D)** Normalized mRNA expression of *MCL1* (left) and *BCL2L1* (encoding BCL-xL, right) in primary CLL cells (n=4) following treatment with IFNγ or vehicle (CTRL) for 24 hrs, as determined by RNA-seq. **(E)** *MCL1* mRNA expression (n=4) in HG-3 engineered for expression of shRNA against STAT1 (shSTAT1) or control construct (scramble). **(F)** The levels of phosphorylated and total STAT1, and MCL1 proteins in a primary CLL sample following treatment (24 hrs) with IFNγ (10 ng/ml) and a panel of JAK inhibitors (1 µM). **(G)** Resistance to venetoclax following stimulation with IL21 (n=3, 10 ng/ml). Viability of primary CLL cells treated for 24 hrs with IL21 or vehicle control (CTRL), followed by treatment with venetoclax (10 nM) or vehicle control for an additional 24 hrs. Cell viability (7AAD staining) is shown relative to the control condition. **(H)** Viability of primary CLL cells (n=5) treated with JAK inhibitor and venetoclax combination in primary CLL cells co-cultured with $HS5^{CD40L-IL4-IL21}$ cells, or cultured on plastic (CTRL). Cells were first co-cultured with $HS5^{CD40L-IL4-IL21}$ (24 hrs), and treated simultaneously with JAK inhibitors AZD1480 or ruxolitinib (1 µM), followed by treatment with various indicated venetoclax doses (10 nM-10 μM) for an additional 24 hrs. Cell viability (7AAD staining) is shown relative to $HS5^{CD40L-IL4-IL21}$ condition. *$p<0.05$, **$p<0.01$, ***$p<0.001$. Error bars represent standard error of the mean in all relevant panel figures. Characteristics of the primary CLL samples are provided in **supplemental Table 1**.

### 4) Legends for separate supplemental Tables

**Supplemental Table 2. IPA upstream regulator analysis of CXCR4/CD5 CLL subpopulations.**
Ingenuity Pathway Analysis (IPA) of differentially expressed genes between proliferative $CXCR4^{dim}CD5^{bright}$ and resting $CXCR4^{bright}CD5^{dim}$ CLL cells. Predicted upstream regulators, activation z-scores, statistical significance, and corresponding target genes are shown. “Activated” indicates predicted activation in proliferative $CXCR4^{dim}CD5^{bright}$ subpopulation. IFNγ, STAT1, and IRF1 are highlighted in bold.

**Supplemental Table 3. IPA upstream regulator analysis of lymph node-resident CLL cells.**
Ingenuity Pathway Analysis (IPA) of differentially expressed genes between lymph node (LN) and peripheral blood (PB) CLL cells from the Sun et al. dataset[35] (n=29 pairs, GSE161711). Predicted upstream regulators, activation z-scores, statistical significance, and corresponding target genes are shown. “Activated” indicates predicted activation in lymph node-resident CLL cells. IFNγ, STAT1, and IRF1 are highlighted in bold.

**Supplemental Table 4. IPA upstream regulator analysis of HG-3 cells overexpressing *miR-150*.**
Ingenuity Pathway Analysis (IPA) of RNA-seq data comparing HG-3 cells expressing a scramble control ($HG\text{-}3^{scramble}$) with HG-3 cells overexpressing *miR-150* ($HG\text{-}3^{miR\text{-}150}$). Predicted upstream regulators, activation z-scores, statistical significance, and corresponding target genes are shown. “Activated” indicates predicted activation in $HG\text{-}3^{miR\text{-}150}$ cells, whereas “Inhibited” indicates predicted activation in $HG\text{-}3^{scramble}$ cells. IFNγ, STAT1, and IRF1 are highlighted in bold.

**Supplemental Table 5. STAT1 ChIP-seq peaks following IFNγ stimulation.**
List of 1894 STAT1 ChIP-seq peaks (peaks called at $q<0.1$) identified following 1 h of IFNγ stimulation using an IgG control. Genomic coordinates, peak identifiers, peak-calling metrics and summit positions are provided together with associated Ensembl gene IDs, gene names and gene biotypes.

**Supplemental Table 6. Differential gene expression analysis of IFNγ-stimulated primary CLL cells.**
Complete RNA-seq results (edgeR analysis) following 24 hrs stimulation with IFNγ (10 ng/ml; n=4). Comparisons include IFNγ versus control. Gene annotations, log2 fold changes, P values, and adjusted P values are provided.

**Supplemental Table 7. STAT1-bound and differentially expressed genes in IFNγ-stimulated primary CLL cells.** STAT1 ChIP-seq following 1 hr IFNγ stimulation was integrated with RNA-seq of primary CLL cells treated with IFNγ for 24 hrs (n=4). The table includes genes significantly induced or repressed by IFNγ (adjusted $P<0.05$; fold-change>1.5; baseMean>10) and/or associated with significant STAT1 ChIP-seq peaks ($q<0.05$) relative to IgG control. Genes are classified as “bound + induced,” “bound + repressed,” “bound only,” or “not bound, changed.” Gene symbols, Ensembl identifiers, RNA-seq expression changes, STAT1 peak signal and score, peak identifiers, genomic coordinates, and annotation are shown.
